# PhyloAI: Feature Space Complexity Reduction for Amino Acid Quartet Tree Reconstruction and Scalable Phylogenetic Tree Inference

**DOI:** 10.64898/2026.12.20.775597

**Authors:** Nikita Kulikov, Iker Irisarri, Christoph Mayer

## Abstract

Phylogenetic inference is a central task in evolutionary biology. We previously showed that neural networks trained on site-pattern frequency distributions (PhyloAI, formerly DeepNNPhylogeny) can predict quartet tree topologies with high accuracy at low computational costs. For amino acids, however, neural networks showed a slightly lower accuracy compared to maximum likelihood. One explanation might be the high complexity of the feature space, which comprises 160,000 site-patterns for four-sequence amino acid alignments. Furthermore, neural network models for these data require substantial disk storage, limiting their practical usability. Here, we show that feature selection methods such as the Fisher score can retain comparable accuracy by using only the 10,000 most relevant site patterns (6.25% of the original feature space), while substantially reducing network size, memory requirements, computational costs and disk space footprint. This approach accelerates both the training of our neural networks and the speed of their predictions. The new feature space reduction technique is benchmarked against alternative complexity reduction approaches such as principal component analysis and random projections, and six-state amino acid recoding schemes. We integrate the new feature-space reduction approach into a machine learning phylogenetic workflow consisting of model selection (ModelDetector), quartet tree prediction using model-specific PhyloAI neural networks, and quartet amalgamation into larger N-taxon trees. For the reconstruction of N-taxon trees, we compare quartet amalgamation using ASTRAL, QFM-FI, and a new fast custom method, ASTRAQ (Accurate Species Tree Reconstruction by Amalgamating Quartets), implemented in C++. Across three empirical datasets, PhyloAI reconstructed trees that were most congruent to reference trees while having shorter runtimes than all other benchmarked machine learning methods.

## Introduction

Phylogenetic inference, the reconstruction of evolutionary relationships among species or genes, is fundamental to evolutionary biology. These relationships are most often represented as phylogenetic trees and inform fields such as biodiversity conservation (Gumbs et al., 2024), infectious-disease dynamics (Turakhia et al., 2022), gene function prediction (Thomas et al., 2022), and understanding cancer evolution (Turajlic et al., 2018), among many others. Molecular phylogenies are typically inferred from either nucleotide or amino-acid sequences. First proposed for phylogenetic inference by Crick (1958), protein sequences offer several advantages over nucleotide sequences, e.g. for resolving deep phylogenetic relationships. Amino-acid sequences are evolutionarily more conserved than their underlying nucleotide sequences, which facilitates the alignment of distantly related homologues (Bininda-Emonds, 2005). Their slower evolutionary rate and larger character-state space retain more phylogenetic signal compared to nucleotide sequences at deeper evolutionary times, reducing susceptibility to substitutional saturation. Conversely, on short timescales they might be too conserved for phylogenetic inferences (Kosiol et al., 2007). The established use of protein sequences and the potential benefit for resolving deeper evolutionary relationships underscore the need for accurate and computationally efficient methods for protein phylogenetic inference.

Many efforts have been made to develop accurate and efficient algorithms for phylogenetic tree reconstruction. Maximum likelihood (Felsenstein, 1981) tree reconstruction is still regarded as the gold standard, since it is statistically consistent, converging on the true tree as sequence length increases, provided that the evolutionary model is correctly specified (Yang & Rannala, 2012; Truszkowski & Goldman, 2016). It is also statistically efficient, typically needing less data than distance-based methods to reach the same accuracy (Yang, 1994). However, finding the maximum likelihood tree is NP-hard and in practice computationally demanding, which has motivated the development of machine-learning alternatives. In a previous study (Kulikov et al., 2024), we showed that NNs can accurately predict quartet topologies from alignment site-pattern frequencies, reducing computational demands by up to five orders of magnitude compared to maximum likelihood. This finding showcases the potential of NN-based methods as a foundation for computationally more efficient phylogenetic tree reconstruction algorithms.

Extending NN-based quartet prediction to larger phylogenies requires quartet amalgamation methods. An early and influential quartet-based approach is quartet puzzling (Strimmer & Von Haeseler 1996), which greedily combines quartet trees inferred by maximum likelihood into a tree on the full taxon set. Since an incorrect quartet tree included early in this process can lead to errors that cannot be corrected later, these puzzling steps are repeated many times with different random input orders of the taxa, and the final tree is obtained as the majority-rule consensus of the resulting trees. However, quartet puzzling and related quartet methods were shown to be less accurate than neighbor joining (Saitou & Nei, 1987) or maximum likelihood in simulations, which has been attributed in part to errors in the inferred quartet trees, for example due to long-branch attraction (Ranwez & Gascuel 2001; St. John et al. 2003). Motivated by the poor performance of early quartet methods compared to neighbor joining (St. John et al. 2003), more accurate quartet amalgamation methods have been developed, including QMC, which recursively bipartitions the taxa via a maximum cut in a quartet graph (Snir & Rao 2008, 2012; weighted: Avni et al. 2015), and QFM, which uses a Fiduccia–Mattheyses-inspired bipartition heuristic (Reaz et al. 2014; Mim et al. 2023). SVDquartets (Chifman & Kubatko 2014) infers quartet trees from site pattern frequencies under the multispecies coalescent, without estimating gene trees; a species tree is then determined that agrees with as many of these quartet trees as possible (Vachaspati & Warnow, 2018). Efficient amalgamation makes quartet inference attractive for machine learning: a model only needs to solve a three-class classification problem, and its predictions can be combined into an N-taxon tree.

To date, several machine learning methods have been introduced for phylogenetic tree reconstruction (reviewed in Buch & Gambhava, 2025). However, only some of them can handle protein sequences (Zou et al., 2020; Tang et al., 2024; Kulikov et al., 2024; Ly-Trong et al., 2024; Nesterenko et al., 2025; Dotan et al., 2026). The first machine learning method capable of working with amino acid sequences was proposed by Zou et al. (2020). In their approach, deep residual neural networks (NNs) were trained on simulated data to predict quartet tree topologies from one-hot encoded alignments. Tang et al. (2024) introduced a symmetry-preserving residual+LSTM NN explicitly incorporating tree isomorphisms through permutation-invariant representations enabling topology classification of four- and five-taxon trees from amino acid alignments. The accuracy of five-taxon trees was lower than that of maximum likelihood or neighbor joining, and no strategy for scaling to larger trees was proposed. Nesterenko et al. (2025) introduced Phyloformer, a Transformer-based deep NN that predicts pairwise evolutionary distances from amino acid alignments, from which trees are reconstructed using the minimum evolution optimality criterion (FastME; Lefort et al., 2015). Phyloformer is substantially faster than maximum likelihood and was reported to reach similar accuracy under standard protein models, but its reliance on pairwise distances limits topological accuracy (Blassel et al. 2025). BetaInfer utilizes a hybrid state-space model (SSM)-transformer architecture trained on simulated data (Dotan et al., 2026). It treats tree inference as a sequence-to-sequence prediction task, learning to translate evolutionary signals in unaligned sequences into a Newick representation. Although it has been shown to achieve accuracies comparable to maximum likelihood on both simulated and empirical datasets with 10-15 sequences, its scalability to larger datasets is limited by the high memory demands of the transformer architecture. Moreover, the authors caution that a high accuracy is only achieved on datasets resembling those used for training.

In DeepNNPhylogeny (Kulikov et al., 2024), NNs trained on amino acid site pattern frequencies faced two main limitations. First, the site pattern frequency vector of four sequences contains 20⁴=160,000 features, which results in large input layers, high computational cost for training and inference as well as large models (approximately 1GB each) that are expensive for storage. Second, their topological accuracy was lower than that of maximum likelihood methods. We hypothesized that both limitations are related to the high dimensionality and sparsity of the input, since most of the 160,000 pattern frequencies are estimated from few or no sites. To address these issues, here we apply dimensionality reduction to the amino acid site pattern frequencies prior to NN prediction. We assess three feature extraction methods, Principal Component Analysis (PCA), Gaussian Random Projection (GRP), Sparse Random Projection (SRP) as well as one feature selection method, the Fisher score (Fisher, 1936). As another alternative, we reduce the feature space using six-state amino acid recoding schemes that group the original 20 standard amino acids into six categories based on their biochemical properties or substitution patterns, reducing the number of features to 6⁴ = 1,296. Such recoding schemes were originally developed to mitigate compositional heterogeneity and substitutional saturation in phylogenetic analysis (Embley et al., 2003; Kosiol et al., 2004; Susko & Roger, 2007). Here we use them as a biologically informed linear projection of the site pattern frequency vector, in contrast to the data-driven (PCA, Fisher score) and random (GRP, SRP) projections.

Applying feature selection to amino-acid site pattern frequencies substantially reduces the computational cost of quartet inference. Building on this, we introduce a pipeline for inferring trees with many taxa. The pipeline begins with model selection using the machine learning tool ModelDetector (Tinh & Vinh, 2025), followed by quartet inference with improved NNs (PhyloAI-Fisher) and quartet amalgamation using either ASTRAL (Mirarab et al., 2014), QFM-FI (Mim et al., 2023), or ASTRAQ, a new custom quartet amalgamation program. Finally, we benchmark the PhyloAI pipeline against conventional maximum likelihood inference using both simulated and empirical data. We also use empirical protein datasets to compare the performance of PhyloAI with coalescent methods and recently proposed machine learning approaches, including Phyloformer and BetaInfer.

## Material and methods

### Training data simulation

The fixed-length training dataset was created following Kulikov et al. (2024), except that the number of amino acid training alignments was increased fivefold to 300,000 alignments per substitution model. All simulation parameters are listed in the supplement (Data Simulation section, Table S1). Alignments were simulated with the software PolyMoSim v. 1.1.8 (https://github.com/cmayer/PolyMoSim/tree/main) under 15 substitution models: Dayhoff+I+Γ (Dayhoff et al., 1978), Blosum62+I+Γ (Henikoff & Henikoff, 1992), VT+I+Γ (Müller & Vingron, 2000), PMB+I+Γ (Veerassamy et al., 2003), JTT+I+Γ (Jones et al., 1992), WAG+I+Γ (Whelan & Goldman, 2001), LG+I+Γ (Le & Gascuel, 2008), JTTDCMut+I+Γ and DCMut+I+Γ (Kosiol & Goldman, 2005), as well as the more recently developed Q-matrices (Minh et al., 2021): Q.plant+I+Γ, Q.bird+I+Γ, Q.yeast+I+Γ, Q.mammal+I+Γ, Q.insect+I+Γ, and Q.pfam+I+Γ. According to the EvoNAPS database (https://github.com/Cibiv/EvoNAPS), these 15 models account for 90% of the best-fitting models in empirical studies.

A variable-length dataset was generated under the same substitution models. Considering all three topologies and two branch-length modes, this dataset comprised 284,784 alignments in total with alignment lengths ranging from 50 to 1,000,000 amino-acid sites and using a denser sampling of shorter alignments. The resulting training matrix for each substitution model therefore had dimensionality of (284,784; 160,000+1) where the one additional parameter stems from the alignment length.

#### Feature selection, dimensionality reduction and six-state recoding

In our initial tests we evaluated PCA, GRP, and SRP as dimensionality reduction strategies on the fixed-length dataset. For PCA, we reduced the 160,000 site pattern frequencies to eight input features (the first eight principal components), whereas GRP and SRP each retained 1,396 features. We also evaluated PCA on the variable-length dataset. As these approaches only showed modest prediction accuracy, we provide their description and results only in the supplementary section “Dimensionality Reduction with Principal Component Analysis and Random Projections” (Figs S1-S2 and Table S2-S3).

For the six-state recoding, we used three well-established schemes: (i) Dayhoff-6 (Embley et al., 2003) derived from the Dayhoff matrix, (ii) S&R-6 (Susko & Roger, 2007) derived from the JTT matrix, and (iii) KGB-6 (Kosiol et al., 2004) derived from the WAG matrix. The “*phyloai recode-6state*” command efficiently converts original site pattern frequency arrays to recoded arrays. Therefore the dimensionality of input data was effectively reduced from 160,000 to 1,296 by recoding the 20 amino acids into 6 groups. Six-state recoding was applied to both training datasets.

Fisher-score feature selection (Fisher, 1936) ranks amino-acid site patterns according to the ratio of between-class to within-class variation, using the three quartet topologies as classes. Features that exhibit large differences between classes while remaining consistent within each class are considered informative for classification. In preliminary tests, we evaluated subsets of 10,000, 20,000, and 40,000 site patterns using the B1 and B3 architectures described in Kulikov et al. (2024) for the WAG substitution model, on the fixed-length training dataset. We repeated these tests for the Q.plant model using the variable-length training dataset, with alignments ranging from 50 to 1,000,000 amino acids. Based on these results, we selected 10,000 features and the B1 architecture as the most efficient configuration for the remaining substitution models trained on variable-length datasets. The Fisher-score feature selection and six-state recoding were implemented using custom NumPy code.

### Training of PhyloAI

Models trained on variable-length dataset incorporate alignment length as an additional input feature, supplied through a separate input branch, which we call Length Aware (LA) Networks. The final models, hereafter called PhyloAI-Fisher, used the B1 architecture adapted from DeepNNPhylogeny (Kulikov et al. 2024), with 10,000 Fisher-selected site-pattern frequencies and log₁₀-transformed alignment length as input. For comparison, we also trained PhyloAI-PCA-LA and six state recoded (PhyloAI-6-state-LA) networks. All models were trained for a maximum of 500 epochs using early stopping based on validation loss (patience = 50 epochs, minimum improvement = 0.0001). The model weights with the highest validation accuracy were saved using model checkpointing. For the details on the PCA configurations and NNs’ training see Supplement sections “Training on fixed-length 1,000,000 amino acid alignments”, “Training on variable-length (50-1,000,000) amino acid alignments” and “Neural Network architectures”, Fig. S3.

### Model Selection

We used ModelDetector (Tinh & Vinh, 2025) for substitution model selection before predicting quartet topologies with PhyloAI. ModelDetector infers amino-acid substitution models by first extracting a 20 × 20 matrix of normalized pairwise amino acid substitution frequencies from each alignment, generated from 1,000 randomly sampled sequence pairs and summarized as 400 numerical features. These features are subsequently analyzed by a NN which assigns the alignment to the best-fit substitution model. ModelDetector includes 13 models: Q.plant, Q.bird, Q.yeast, Q.mammal, Q.insect, Q.pfam, LG, WAG, JTT, VT, PMB, Blosum62, and Dayhoff. Note that PhyloAI also includes the JTTDCMut and DCMut models which can be chosen with the *--substitution-model* command-line argument.

#### Quartet prediction comparison on simulated datasets

Tests were conducted for three internal branch length ranges (long, intermediate, and short; see Supplement section “Parameters of test simulations”, Table S4) as well as three alignment lengths (300, 1000, and 10,000 amino acids). We simulated 1000 alignments for each combination of topology, branch length set, and alignment length.

We compared PhyloAI-Fisher with the alternative feature-reduction NNs, the DeepNNPhylogeny models published in Kulikov et al. (2024) and IQ-TREE v.3.0.1 (Wong et al., 2026). Six-state recoding NNs were evaluated only under their respective source matrices: Dayhoff, JTT, and WAG. Comparisons with DeepNNPhylogeny were done for four available substitution models: JTTDCMut, DCMut (mistakenly named JTT and Dayhoff in Kulikov et al. 2024; see Kosiol & Goldman 2005), WAG, and LG.

#### Quartet predictions on three empirical datasets

We evaluated PhyloAI on three published protein datasets: (1) a frog dataset representing the major anuran lineages consisting of 5 genes, 20 taxa (4845 quartets) and 1,845 alignment positions (a reduced version from Irisarri et al., 2011), (2) a vertebrate-wide dataset consisting of 21 genes, 23 taxa (8855 quartets), and 9,587 alignment positions (a reduced version from Irisarri & Meyer, 2016), (3) an algae dataset with the main lineages of green algae and land plants, consisting of 107 genes, 21 taxa (5985 quartets), and 38,278 amino-acid sites (a reduced version from Irisarri et al. 2021).

The accuracy of PhyloAI was assessed using two complementary comparisons: (1) the agreement of inferred quartets with the reference topology reported by the original studies considered the “ground truth”; and (2) a direct comparison of the quartet topologies produced by PhyloAI and IQ-TREE, quantified as the proportion of matching quartets. Prior to quartet topology inference with IQ-TREE, the best-fitting substitution model was determined using Bayesian information Criterion (BIC) in ModelFinder (Kalyaanamoorthy et al., 2017). In the PhyloAI workflow, we first predicted the best-fitting substitution model with ModelDetector, and then selected the PhyloAI-Fisher model trained under that substitution model.

#### PhyloAI workflow: Reconstruction of N-taxon trees

PhyloAI takes a protein multiple sequence alignment as input and combines three steps in a single workflow (Fig. 1): substitution model selection with ModelDetector, quartet topology prediction with PhyloAI-Fisher, and quartet amalgamation into an N-taxon tree. Following model selection, site-pattern frequencies are calculated for every four-taxon combination, and a model-specific Fisher-score selector retains the 10,000 highest-scored site patterns. The frequencies of selected patterns and the log_10_-transformed alignment length are supplied to the substitution model specific PhyloAI-Fisher NNs, which predicts the topology of each quartet.

**Fig. 1.**
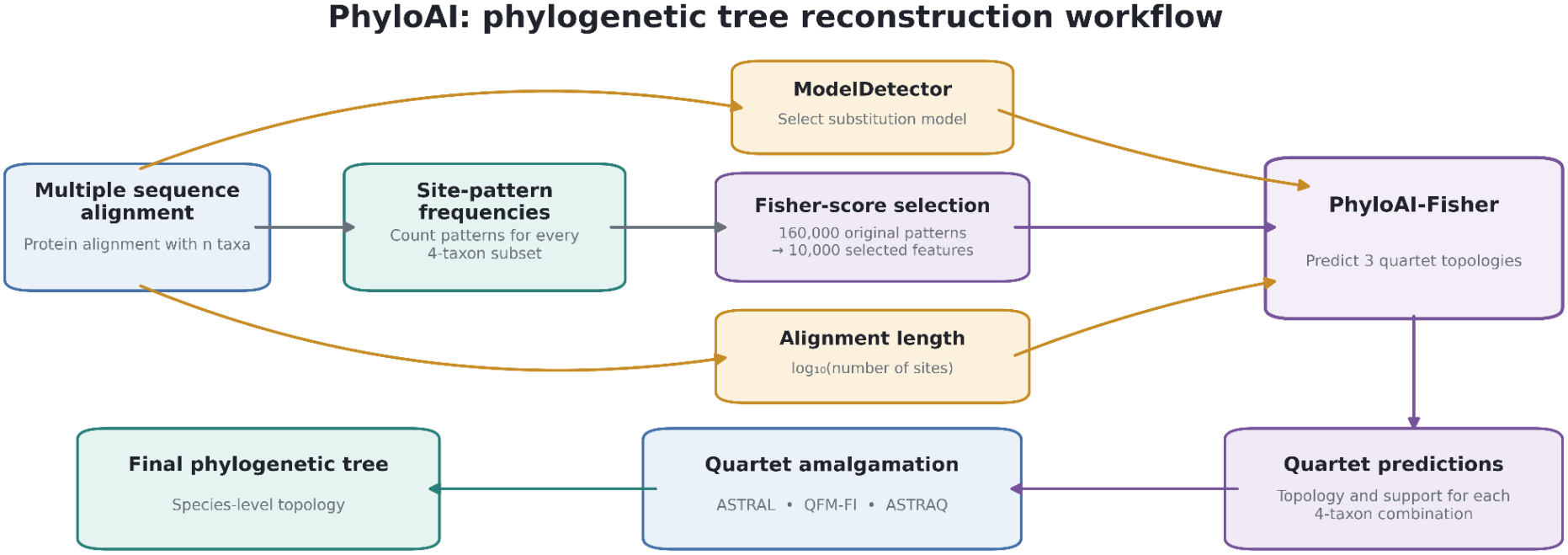
PhyloAI phylogenetic tree reconstruction workflow. ModelDetector selects the substitution model from the input multiple-sequence alignment. Quartet site-pattern frequencies are extracted and reduced from 160,000 to 10,000 topology-informative features using Fisher-score selection. The selected features, substitution model, and log-transformed alignment length are provided to PhyloAI-Fisher for quartet-topology prediction. The predicted quartets are amalgamated into a final phylogenetic tree using ASTRAL, QFM-FI, or ASTRAQ.

The predicted quartets are combined using either a new custom C++ software named ASTRAQ (default), ASTRAL, or QFM-FI (Fig.1). Briefly, ASTRAQ reconstructs a phylogeny from quartet tree topologies using constrained dynamic programming to maximize agreement with the input quartets, the algorithm first developed by Bryant & Steel (2001) but never implemented on the quartet input. It constructs candidate bipartitions directly from quartet-derived neighbor joining trees and randomized taxon subsets, without requiring complete gene trees. ASTRAQ was evaluated both using unweighted quartets as well as using PhyloAI-assigned softmax probabilities as weights designated (weighted ASTRAQ or ASTRAQw).

We applied this workflow to the three aforementioned empirical datasets using both concatenated and individual gene alignments. In per-gene analyses, model selection and quartet prediction were performed independently for each gene, after which the predicted quartets were pooled for species tree inference. We calculated normalized Robinson-Foulds (nRF) distances (Robinson & Foulds, 1981) between all inferred trees and “ground-truth” trees (Irisarri et al., 2011; Irisarri & Meyer, 2016; Irisarri et al., 2021). Tree rooting followed the original studies.

### Benchmarking PhyloAI against maximum likelihood and coalescent methods

For concatenated alignments we benchmarked PhyloAI against two maximum likelihood methods, FastTree2 v.2.1.11 (Price et al., 2010) and IQ-TREE v.3.1.3, in unpartitioned, single-core mode. FastTree used its default JTT+CAT model; IQ-TREE used the model suggested by ModelFinder under the BIC. For coalescent analyses, gene trees were inferred independently with IQ-TREE v. 3.1.3 and ModelFinder and subsequently combined using ASTRAL v. 5.7.8 (Zhang et al., 2018) with default settings.

#### Benchmarking PhyloAI against Phyloformer and BetaInfer

Phyloformer was run on the three empirical concatenated alignments with its recommended pre-trained PF checkpoint (‘models/pf.ckpt’) in PyTorch 2.0.1 on a single CPU core, without GPU acceleration. A phylogenetic tree was then estimated from a predicted distance matrix with the FastME 2.1.6.4 binary bundled with Phyloformer.

BetaInfer was applied independently to the per-gene protein datasets after removing alignment gaps from each sequence. To accommodate its 20-taxon limit and better approximate the 10 to 14-taxon datasets used during training, we conducted taxon-restricted analyses targeting 15 taxa (maximum number of taxa suggested for BetaInfer) and 20 taxa (input limit) for each dataset. Genes producing prompts of 2,048 tokens or longer were excluded, and generated trees were retained only when they represented valid Newick trees containing every expected taxon exactly once. The validated gene trees were combined as unrooted inputs to ASTRAL v.5.7.8 for summary coalescent estimation. For the 15-taxon analyses, this procedure retained 2 out of 3 eligible frog gene trees, 5 out of 10 eligible vertebrate gene trees, and 16 out of 58 eligible algae gene trees. Among the 20-taxon analyses, only the algae dataset yielded a species tree. The final BetaInfer-ASTRAL trees contained 11 frog taxa, 15 vertebrate taxa, and 15 and 10 algae taxa for analyses initially selecting 15 or 20 taxa, respectively. To ensure comparisons across identical taxon sets, trees inferred from the full datasets and the reference trees were pruned to the taxa present in each final BetaInfer-ASTRAL tree before calculating nRF distances. For the more detailed description see “Supplementary Materials and Methods BetaInfer; Table S5).

#### Computational efficiency

All model trainings were performed using 56 CPU threads per training run on the LIB HPC cluster without a GPU. A cluster’s compute node is equipped with two 28-core Intel Xeon Platinum 8280M processors operating at up to 4.0 GHz (56 physical cores and 112 threads in total) and 3TB of RAM. As early stopping was applied to all training runs (maximum 500 epochs), the final number of epochs varied between runs, and the training efficiency was calculated per epoch. On simulated data, runtime was evaluated using simulated 10-taxon protein alignments of 50-100,000 amino-acid sites generated under the LG+I+Γ model. All 210 possible quartets were predicted with IQ-TREE v.3.1.3 (LG+I+Γ), DeepNNPhylogeny, and PhyloAI-Fisher using one CPU core. Total workflow runtime was divided by 210 to obtain the runtime per quartet. We have also measured the time required for all tree reconstructions on real data described above. For PhyloAI-ASTRAQ we did three independent single core runs, recording elapsed time to quartet prediction and final tree output. PhyloAI-ASTRAQ runtimes are reported as mean ± standard deviation. Computational analyses were performed on a laptop equipped with a 16-core Intel Core Ultra 7 255H processor operating at up to 5.1 GHz and 32 GB of RAM. Runtime benchmarks were restricted to a single CPU core to ensure comparability among methods.

## Results

### Tests on simulated data under short, intermediate, and long internal branch conditions and different alignment lengths

PhyloAI-Fisher networks showed the best overall performance among the tested NNs. For details on the selection strategy, see the Supplementary section “Selection of the final architecture of PhyloAI-Fisher models”, (Figs. S4-S5, Table S6-S7).

Maximum likelihood achieved higher accuracies than PhyloAI-Fisher in 125 out of 135 comparisons (Figs. 2–4; Figs. S6-S11). PhyloAI-GRP and PhyloAI-SRP generally showed the lowest prediction accuracies compared to models that reduced complexity using PCA, the Fisher score, or amino acid recoding (Figs.2-4). We focus on comparing PhyloAI-Fisher, which showed overall highest accuracies among the NN models, with the best-performing NN alternative to PhyloAI-Fisher. Complete results are presented in Figs. 2–4 and Figs.S6-S11. In the main text, we focus on results for intermediate internal branches (0.020-0.100 substitutions per site); results for short and long internal branches can be found in the “Supplementary results on simulated data”, (Figs. S6-S11).

**Fig. 2.**
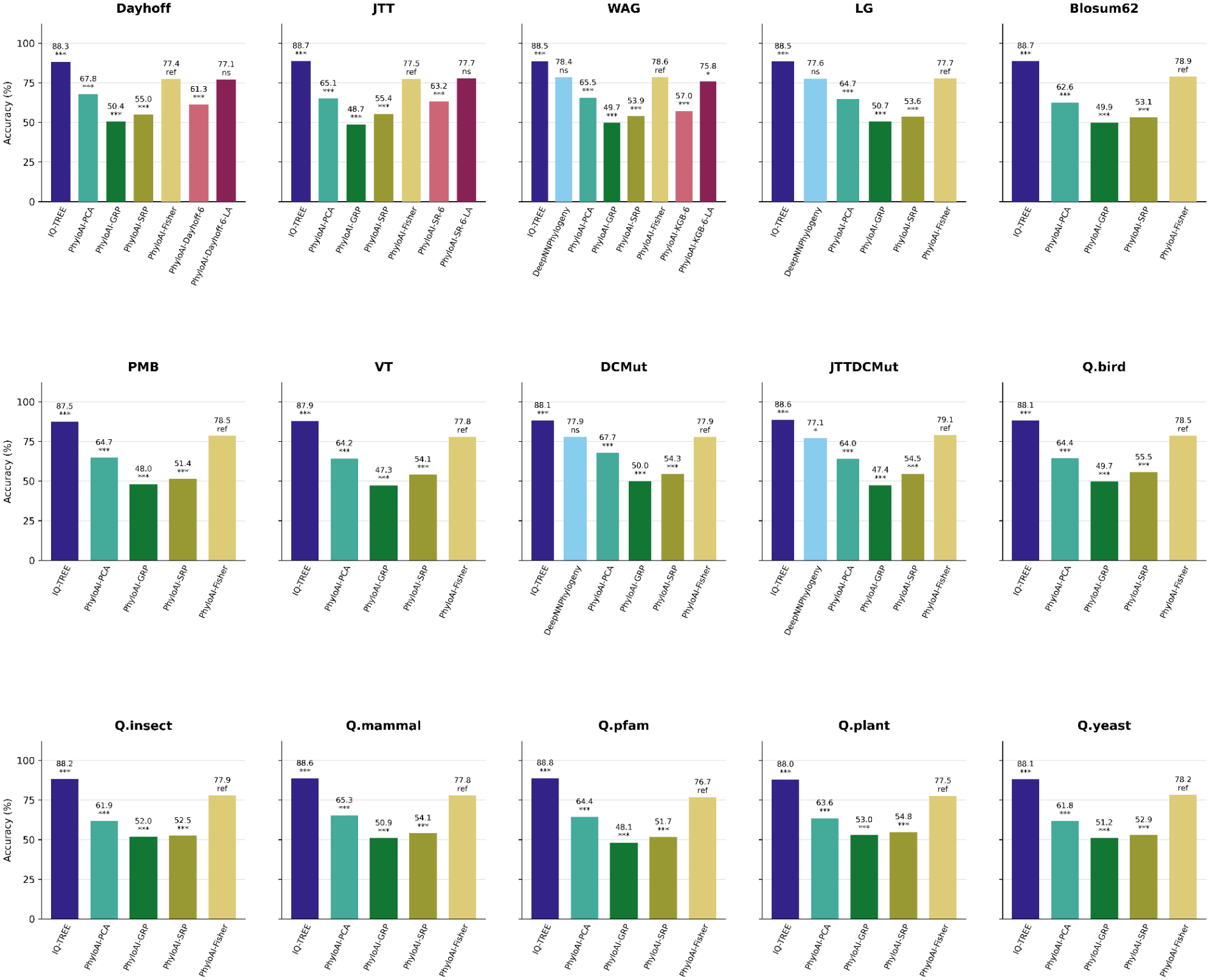
Accuracy of quartet topology prediction across 15 amino-acid substitution models for 300 amino acid-long simulated alignments with intermediate internal branch lengths (0.020-0.100 substitutions per site). Each method was evaluated on 3,000 quartets. The statistical differences of all methods are compared against PhyloAI-Fisher models using paired McNemar tests with Holm-Bonferroni corrections. p-values are indicated as ns (p ≥ 0.05), “*” (p < 0.05), “**” (p < 0.01), “***” (p < 0.001). Results for long and short internal branches are provided in the Supplementary materials (Fig. S6-S11).

**Fig. 3.**
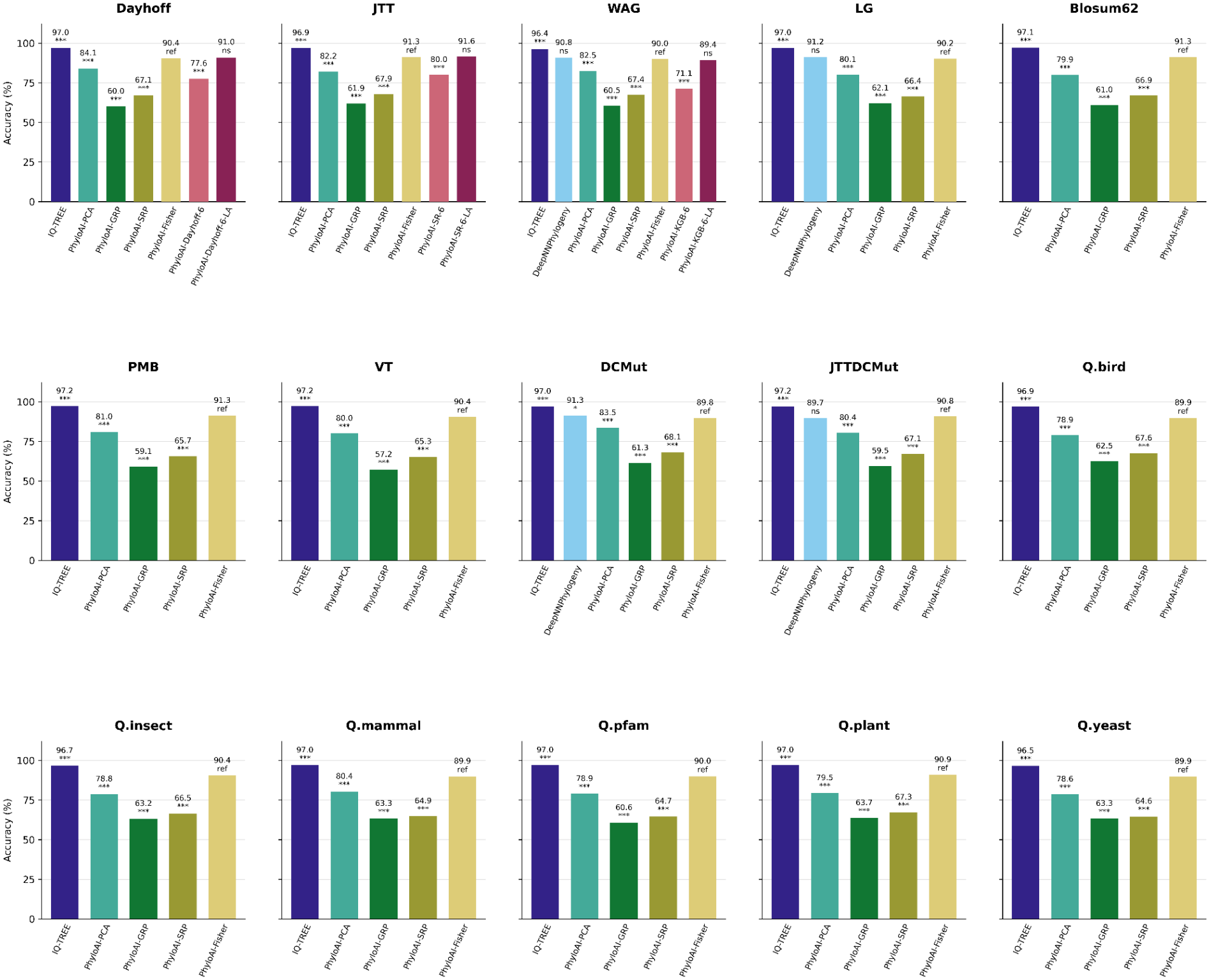
Quartet topology prediction accuracy across 15 amino-acid substitution models for 1,000 amino acid simulated alignments with intermediate internal branch lengths (0.020-0.100 substitutions per site). Each method was evaluated on 3,000 quartets. Statistical tests and significance codes are as in Fig. 2. Results for long and short internal branches are provided in the Supplementary materials (Figs. S6-S11).

**Fig. 4.**
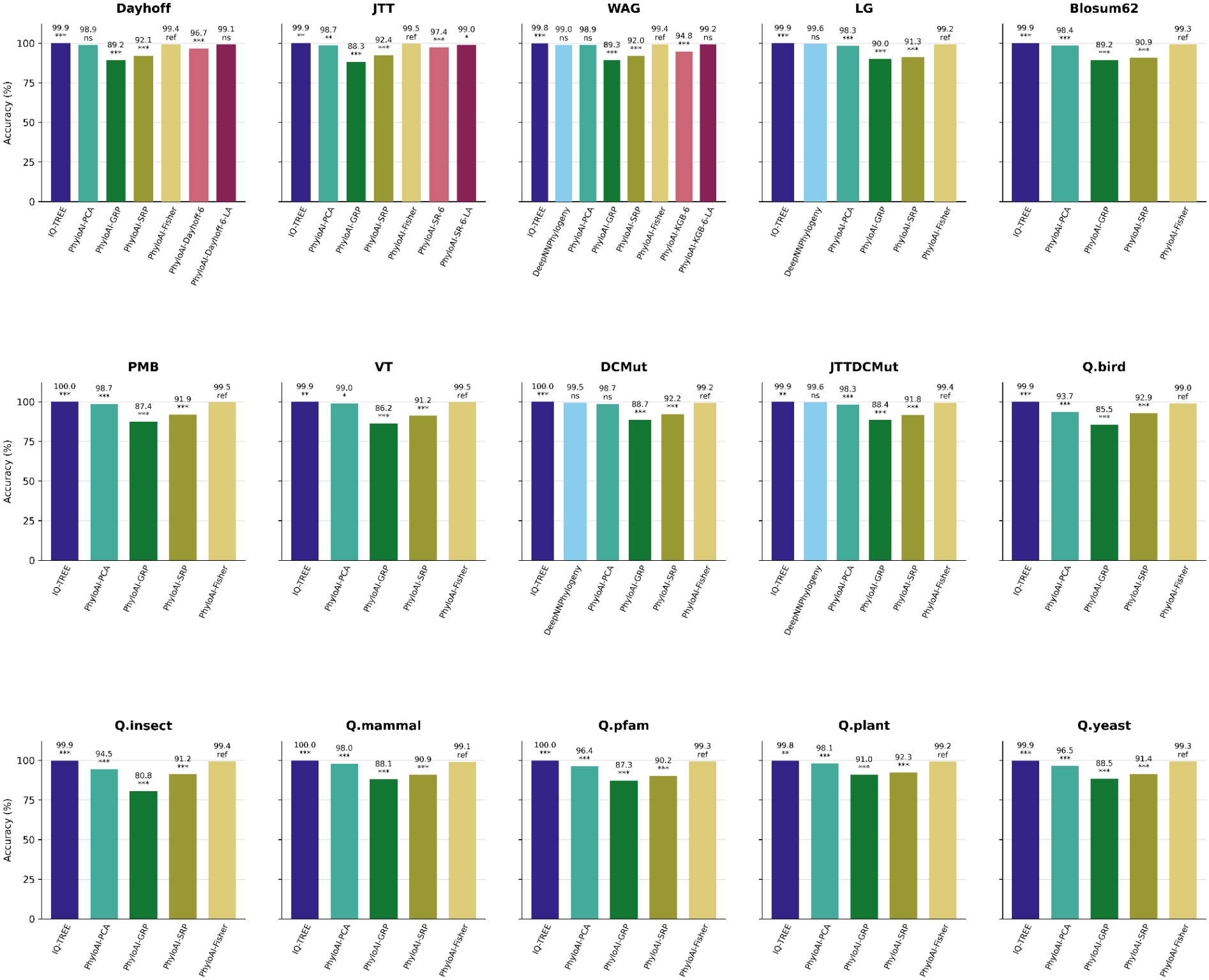
Quartet topology prediction accuracy across 15 amino-acid substitution models for 10,000 amino acid simulated alignments with intermediate internal branch lengths (0.020-0.100 substitutions per site). Each method was evaluated on 3,000 quartets. Statistical tests and significance codes are as in Fig. 2. Results for long and short internal branches are provided in the Supplementary materials (Figs. S6-S11).

PhyloAI-Fisher consistently outperformed PhyloAI-PCA. Across all substitution models, PhyloAI-Fisher achieved mean accuracies (± standard deviation) of 77.99 ± 0.63%, 90.44 ± 0.56%, and 99.32 ± 0.15% respectively for alignments of 300, 1000, 10000 amino acids. For the same alignments, PhyloAI-PCA achieved respectively 64.51 ± 1.73%, 80.58 ± 1.74% and 97.67 ± 1.65% accuracy. Differences were significant in 42 out of 45 tests (paired McNemar tests with Holm-Bonferroni (Holm, 1979) correction: adjusted p-value < 0.05).

Compared with PhyloAI-6-state-LA models, PhyloAI-Fisher models achieved similar overall accuracies. Mean accuracies for PhyloAI-Fisher and PhyloAI-6-state-LA models were 77.80 ± 0.67% versus 76.86 ± 0.93% at 300 amino acids (Fig. 2), 90.58 ± 0.65% versus 90.64 ± 1.15% at 1,000 amino acids (Fig. 3), and 99.41 ± 0.08% versus 99.09 ± 0.08% at 10,000 amino acids (Fig. 4). PhyloAI-Fisher showed higher accuracies than PhyloAI-KGB-6-LA at 300 amino acids (78.57% versus 75.83%, p = 0.0109 with Holm-Bonferroni correction) and PhyloAI-SR-6-LA at 10,000 amino acid (99.50% versus 99.00%; p-value = 0.0213 with Holm-Bonferroni correction), the remaining comparisons were not significantly different (Figs.2-4). PhyloAI-Fisher and DeepNNPhylogeny also showed similar accuracies. Mean PhyloAI-Fisher and DeepNNPhylogeny accuracies were 78.31 ± 0.62% versus 77.75 ± 0.53%, 90.22 ± 0.42% versus 90.76 ± 0.72%, and 99.32 ± 0.10% versus 99.41 ± 0.30% at 300, 1,000, 10,000 amino acids, respectively. PhyloAI-Fisher showed a significantly better accuracy for JTTDCMut at 300 amino acids (79.07% versus 77.13%; p-value = 0.0242 with Holm-Bonferroni correction). DeepNNPhylogeny showed a significantly higher accuracy for DCMut at 1,000 amino acids (91.33% versus 89.83%, p-value = 0.0119 with Holm-Bonferroni correction). Other differences were insignificant.

With quartet alignments simulated under long- and short internal branches, PhyloAI-Fisher also outperformed PhyloAI-GRP, PhyloAI-SRP, and PhyloAI-PCA. The advantage of PhyloAI-Fisher over PhyloAI-PCA depended on the internal branch length. Under long internal branch lengths, the accuracy difference almost disappeared with increasing alignment lengths, from 6.43% at 300 amino acid sites to 0.04% at 10,000 amino acid sites. For short internal branch lengths, it increased from 4.09% at 300 amino acid sites to 10.22% at 10,000 amino acid sites. The PhyloAI-Fisher advantage over DeepNNPhylogeny and PhyloAI-6-state-LA was less consistent. The detailed description of these results can be found in the Supplement (Results on simulated data; Figs.S6-S11).

### PhyloAI Quartet Congruence on Empirical Datasets

ModelFinder and ModelDetector identified different best-fit substitution models across the three tested empirical datasets. For the frog dataset, the best-fitting models were Q.plant+I+R3 (ModelFinder) or Blosum62 (ModelDetector, probability 0.369). For the vertebrate dataset, the best-fitting models were Q.plant+I+R3 (ModelFinder) and Q.insect (ModelDetector, probability 0.979). For the algae dataset the best-fitting models were LG+F+R5 (ModelFinder) and LG (ModelDetector, probability 0.994). ModelDetector was up to 9,000 times faster than ModelFinder, as it identified substitution models in 0.6, 0.2, 0.4 s for the frog, vertebrate, and algae datasets respectively whereas ModelFinder took 35 s, 141 s, 1h.

To evaluate the accuracy of PhyloAI on the empirical datasets, we estimated the congruence of quartets reconstructed by PhyloAI-Fisher models, IQ-TREE, and reference topologies (considered “ground truth”). For the frog dataset, the agreement of reconstructed quartets between PhyloAI and IQ-TREE was 89.9% for a total of 4,845 quartets. The agreement of PhyloAI with the quartets extracted from the reference tree topology was 84.3% (Fig. 5A). The best-fit PhyloAI model (PhyloAI-Fisher-Blosum62) showed a slightly higher agreement for AB|CD (85.6-91.8%) and AC|BD (86.3-89.1%) topologies than for AD|BC (80-88%) on this dataset (Fig. 5A). For the vertebrate dataset, quartet agreement was considerably higher than for the frog dataset: 95.9% with IQ-TREE and 95.5% with the reference tree across 8,855 quartets (Fig. 5B). All three topologies achieved similar levels of agreement 95-97%. For the algae dataset, quartet agreement of PhyloAI was 96.3% with IQ-TREE and 92.6% with the reference topology. PhyloAI-Fisher-LG showed a slightly higher agreement for AC|BD (94.7-97.5%) topology while topologies AB|CD and AD|BC showed agreement of 91.9-95.8% and 91.3-95.5%, respectively.

**Fig. 5.**
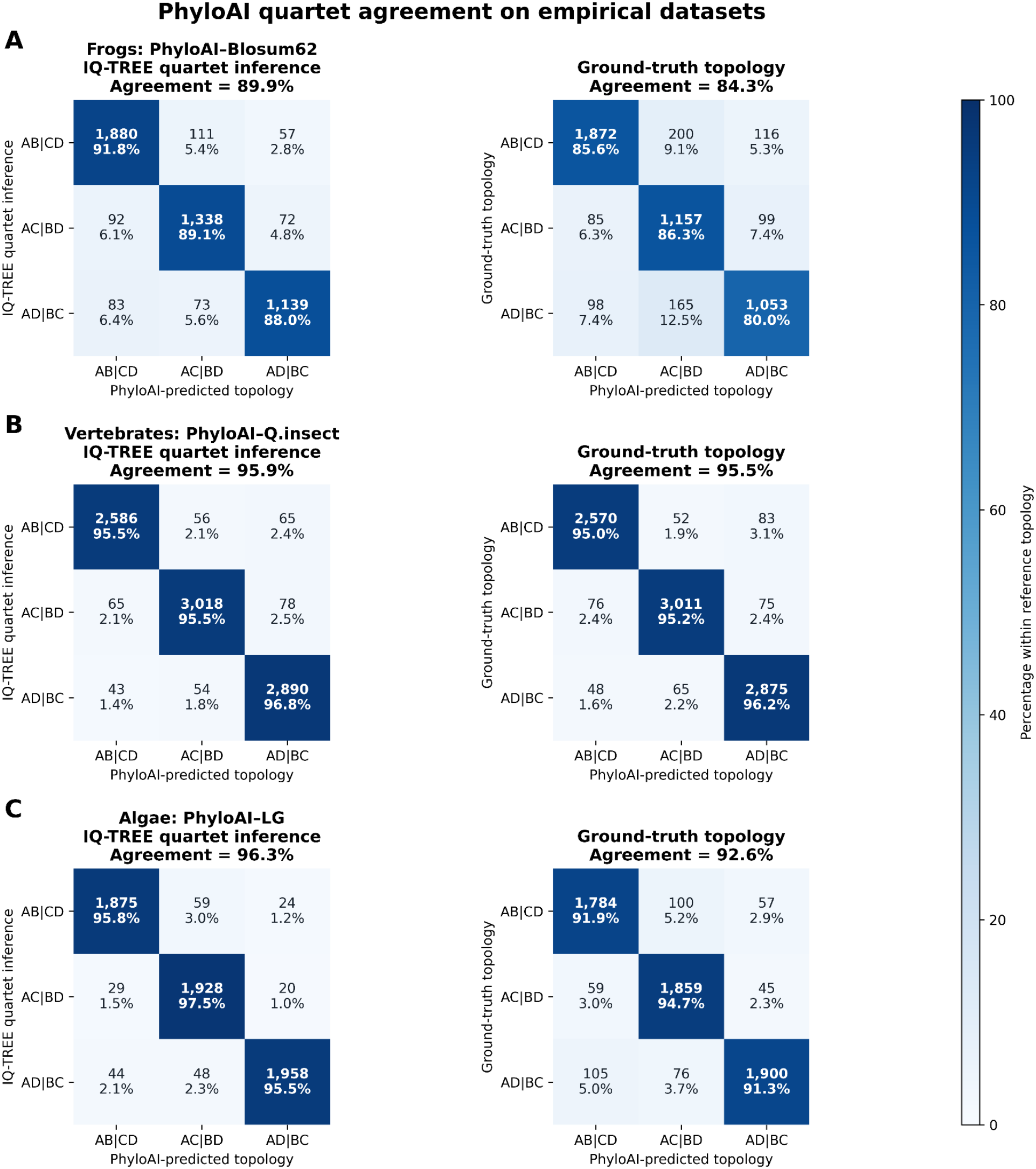
Agreement of PhyloAI quartet predictions with IQ-TREE quartet inference and reference topologies on the frog, vertebrate, and algae empirical datasets. Rows show IQ-TREE or reference quartet topologies, and columns show PhyloAI predictions.

### Inference of N-taxon trees from empirical data

To benchmark the performance of PhyloAI in reconstructing N-taxon trees from empirical data, we tested different combinations of quartet inference and amalgamation algorithms. Table 1 reports normalized Robinson-Foulds distances from the reference topologies for the full-taxon analyses. Additional comparisons on the actual BetaInfer taxon sets are presented separately in Table S8.

**Table 1.** Phylogenetic tree reconstruction methods ranked by their topological agreement with published reference trees for frogs (Irisarri et al., 2011), vertebrates (Irisarri & Meyer, 2016), and algae (Irisarri et al., 2021). Agreement measured as normalized Robinson-Fould distances (nRF). Ranks are shown in parentheses.

| **Method** | **Frogs** | **Vertebrates** | **Algae** |
|---|---|---|---|
| PhyloAI + ASTRAQ (concatenated) | 0.0588 (1) | 0.10 (3) | 0.1111 (4) |
| PhyloAI + ASTRAL (concatenated) | 0.1176 (2) | 0.10 (3) | 0.1111 (4) |
| PhyloAI + QFM-FI (concatenated) | 0.1176 (2) | 0.10 (3) | 0.1111 (4) |
| PhyloAI + ASTRAQw (concatenated) | 0.1765 (6) | 0.10 (3) | 0.1111 (4) |
| PhyloAI + ASTRAL (per-gene) | 0.1176 (2) | 0.15 (8) | 0.2778 (10) |
| PhyloAI + QFM-FI (per-gene) | 0.1176 (2) | 0.20 (9) | 0.2222 (9) |
| PhyloAI + ASTRAQ (per-gene) | 0.1765 (6) | 0.20 (9) | 0.2778 (10) |
| PhyloAI + ASTRAQw (per-gene) | 0.1765 (6) | 0.20 (9) | 0.1667 (8) |
| IQ-TREE (gene trees) + ASTRAL | 0.1765 (6) | 0.10 (3) | 0.0556 (3) |
| FastTree2 (concatenated) | 0.1765 (6) | 0.05 (1) | 0.0 (1) |
| IQ-TREE ModelFinder (concatenated) | 0.2941 (11) | 0.05 (1) | 0.0 (1) |
| Phyloformer + FastME (concatenated) | 0.7647 (12) | 0.75 (12) | 0.2778 (10) |

The frog reference topology was inferred using partitioned maximum likelihood analysis in RAxML (Stamatakis, 2006) on a concatenated alignment (Irisarri et al., 2011). On the concatenated frog dataset, PhyloAI-Fisher-Blosum62 combined with ASTRAQ achieved the closest agreement with the reference topology (Fig. 6, Table 1; nRF = 0.0588), outperforming IQ-TREE gene trees + ASTRAL (nRF = 0.1765), FastTree2 (nRF =0.1765), and unpartitioned IQ-TREE with ModelFinder (nRF = 0.2941) as well as Phyloformer (0.7647). PhyloAI reconstructions with ASTRAL or QFM-FI achieved nRF = 0.1176 with quartets derived from either concatenated or gene alignments (Table 1, Figs. S12-S23).

**Fig. 6.**
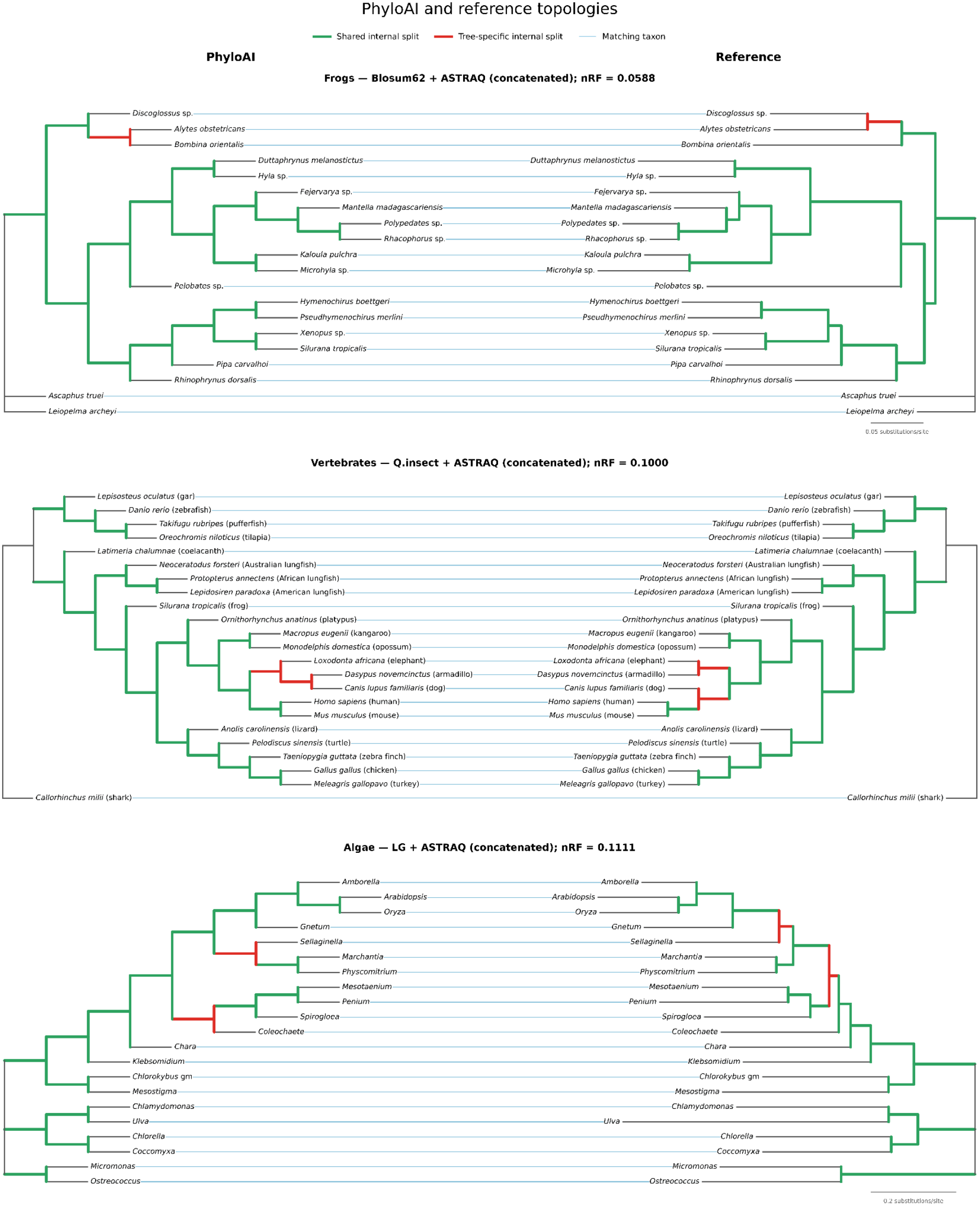
Comparison of PhyloAI-powered reconstructions on empirical data (left) and published reference topologies (right) for the frog, vertebrate, and algae datasets. Green and red branches indicate shared and conflicting bipartitions, respectively. Horizontal blue lines connect corresponding taxa. PhyloAI trees are displayed as cladograms. The PhyloAI-ASTRAQ run on concatenated alignments was selected for each dataset.

The vertebrate reference topology was recovered using Bayesian inference in PhyloBayes under the CAT-GTR+Γ model (Lartillot et al., 2013) on a concatenated alignment (Irisarri & Meyer, 2016). On the concatenated vertebrate dataset, PhyloAI-Fisher-Q.insect with all four amalgamation approaches showed the highest agreement with the reference topology (Table 1, Fig. 6; nRF=0.1000) among machine learning approaches, matching that of IQ-TREE gene trees + ASTRAL (nRF=0.1000). Notably, all of the aforementioned methods recovered lungfishes as a sister group to tetrapods, which represents one of the most challenging branches to resolve in the tree (Irisarri & Meyer, 2016; Irisarri et al., 2017). Compared to machine learning approaches, unpartitioned IQ-TREE and FastTree2 showed slightly closer agreements with the reference (both nRF=0.0500). Using quartets derived from individual gene alignments, PhyloAI showed lower agreement, yielding nRF = 0.1500 when amalgamated with ASTRAL or nRF = 0.2000 when amalgamated with either QFM-FI, ASTRAQ, or ASTRAQw (Table 1, Figs. S24-S35). Phyloformer showed lower agreement (nRF=0.7500).

The algae reference topology was inferred using IQ-TREE under the LG+F+I+Γ₄+C60 mixture model on a concatenated alignment (Irisarri et al., 2021). On the concatenated algae dataset, PhyloAI-Fisher-LG also showed consistent results across amalgamation methods (nRF=0.1111; Fig. 6, Table 1). For this dataset IQ-TREE gene trees + ASTRAL (nRF = 0.0556), unpartitioned IQ-TREE (nRF = 0.0000), and FastTree2 (nRF = 0.0000) showed higher agreements with the reference tree topology (Table 1). PhyloAI on gene alignments reconstructed trees with higher nRF distances, ranging from 0.1667 with ASTRAQw to 0.2778 with ASTRAL or ASTRAQ (Table 1, Figs. S36-S48). The tree reconstructed by Phyloformer had an nRF distance equal to 0.2778.

After pruning inferred and reference trees to the taxa present in the final BetaInfer-ASTRAL trees, concatenated PhyloAI-ASTRAQ showed lower nRF distances than BetaInfer for frogs (nRF=0.0000 vs nRF=0.2500), vertebrates (nRF=0.1667 vs nRF=0.3333), and the 10-taxon algae subset (nRF=0.0000 vs nRF=0.8571), and equal distances for the 15-taxon algae subset (nRF=0.1667) (Table S8). FastTree2 matched the reference topology in all four taxon sets, while unpartitioned IQ-TREE did so in three (nRF=0.1250 for the frog dataset). BetaInfer and Phyloformer showed equal nRF distances for frogs (nRF=0.2500) and the 15-taxon algae (nRF=0.1667) subset, whereas BetaInfer performed better for vertebrates (nRF=0.3333 vs nRF=0.8333) and worse for the 10-taxon algae (nRF=0.8571 vs nRF=0.1429). Among the 20–taxon analysis, only the algae dataset yielded a species tree as BetaInfer did not produce valid gene trees for frog and vertebrate datasets (Fig. 8). For all values see “Supplementary Results for BeInfer analyses”, Table S8.

In summary, amalgamating quartets predicted by PhyloAI produced trees that closely matched the published reference topologies, with the exception of some difficult-to-resolve branches (Fig. 6). PhyloAI reconstructions based on concatenated alignments generally showed closer agreement with the reference topologies than those based on individual gene alignments. For the frog dataset, the PhyloAI-ASTRAQ trees from concatenated alignments outperformed conventional phylogenetic methods (IQ-TREE, FastTree2 and IQ-TREE + ASTRAL), but not for the vertebrate and algae datasets, where IQ-TREE and FastTree2 produced more accurate topologies. All individual trees are shown in “Supplementary Results on Empirical datasets”, Figs. S12-S48.

### Computational efficiency

We report both absolute and relative runtimes. As absolute runtimes depend on the computational environment, relative values provide a more informative measure of computational efficiency across methods.

#### PhyloAI training on amino acid alignments is computationally efficient

Training of the original DeepNNPhylogeny models took approximately one hour per epoch (Kulikov et al. 2024), therefore if the maximum number of epochs (500) were applied, the training would take approximately 21 days per model. The training of PhyloAI-Fisher took around 30s per epoch, making the maximum running time for training around 4 hours per model (∼120x faster). The approximate training times per epoch were 3s for PhyloAI-PCA-32-LA, 1s for PhyloAI-PCA-8, and 28s for PhyloAI-GRP and PhyloAI-SRP. However, we should also add the training times for the corresponding dimensionality reduction models. PCA-32 took 2h, PCA-8 took 3min, and GRP and SRP both took 15 min.

#### PhyloAI is the fastest in predicting quartets

Among all tested approaches for quartet inference, PhyloAI-Fisher was consistently the fastest, requiring 0.000130 to 0.000342 s per quartet using a single CPU core. Runtime remained nearly constant across most alignment lengths and increased only slightly when using 10⁵-site alignments. In comparison, DeepNNPhylogeny required 0.054-0.090 s for preprocessing and NN prediction per quartet, 263-522 times slower than PhyloAI-Fisher. Runtime in IQ-TREE increased steadily with alignment lengths, from 0.130 s per quartet at 50 sites to 100.44 s at 100,000 sites. For the longest tested alignments, PhyloAI-Fisher was approximately 294,000 times faster than IQ-TREE, demonstrating substantially better computational scalability (Fig. 7).

**Fig. 7.**
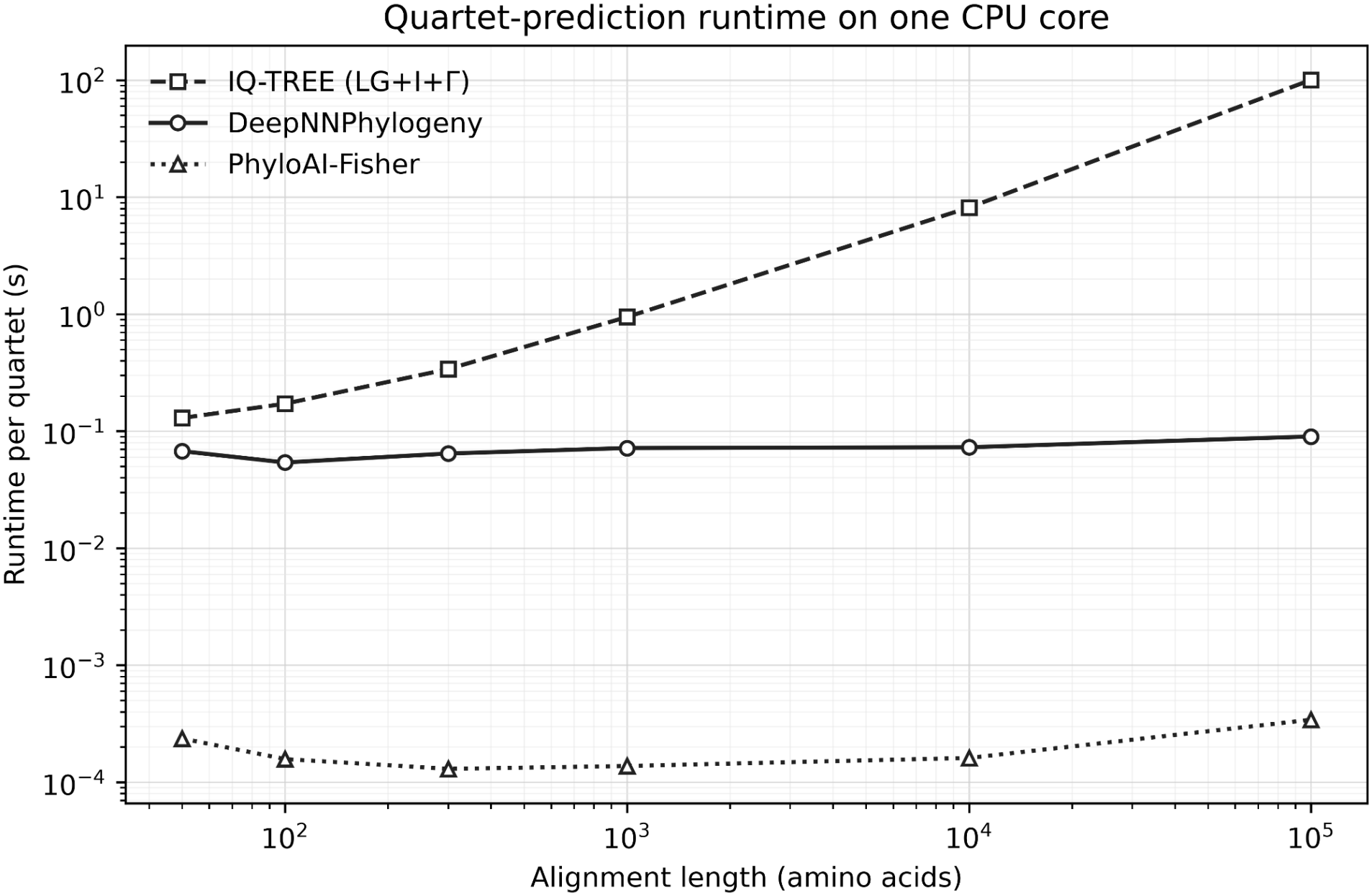
Runtime per quartet for PhyloAI-Fisher, DeepNNPhylogeny, and IQ-TREE under the LG+I+Γ model. Measurements were obtained from all 210 quartets extracted from simulated 10-taxon alignments ranging from 50 to 100,000 amino-acid sites, using a single CPU core. Both axes are logarithmically scaled.

In PhyloAI, multiple sequence alignments need to be converted into site pattern frequency distributions. To speed up alignment-to-site-pattern conversion with respect to DeepNNPhylogeny, we developed an updated version of Quartet Pattern Counter (for details, see Supplement section “Quartet Pattern Counter”), achieving a 265-671-fold speedup in this preprocessing step. While DeepNNPhylogeny extracts 210 quartets from 10-taxon input alignments and processes each of them independently, the Quartet Pattern Counter implemented in PhyloAI processes the complete 10-taxon alignment in a single call, obtaining the site pattern frequency distributions for all quartets and PhyloAI subsequently selects the 10,000 features used for NN predictions. PhyloAI prediction alone was 133-314 times faster than DeepNNPhylogeny, using the reduced 10,000-feature input and batched predictions. Together with the faster preprocessing, these changes led to 263-522-fold speedup reported above.

On experimental data, PhyloAI was computationally much more efficient than IQ-TREE. For the frog, vertebrate, and algae datasets, PhyloAI inferred all quartets in 13.69 ± 1.18 s, 21.39 ± 0.47 s, and 17.27 ± 0.25 s, respectively, running on a single core. By contrast, IQ-TREE needed 36 min, 5 h, and 27.5 h to infer all the quartets for the three datasets, making PhyloAI around 160-5700 times computationally more efficient than IQ-TREE.

#### PhyloAI predictions and ASTRAQ amalgamation were computationally most efficient

On empirical datasets, PhyloAI sped up quartet reconstruction in all tested combinations and datasets compared to unpartitioned IQ-TREE. PhyloAI-ASTRAQ generated the final N-taxon tree in 13.80 ± 1.18 s (frog dataset), 21.86 ± 0.50 s (vertebrates), and 17.41 ± 0.25 s (algae), compared with 51, 541 and 5,752 s for IQ-TREE, corresponding to approximately 3.7, 25, 330-fold speedups, respectively (Fig. 8). FastTree2 was faster than PhyloAI reconstruction for frogs and vertebrates (0.69 and 4 s) whereas PhyloAI-ASTRAQ was the fastest for algae with concatenated alignments. PhyloAI-ASTRAQ reconstructions for all alignments of all genes required more time, taking 41, 202, 827s for the frog, vertebrate, and algae datasets. However, PhyloAI reconstructions from individual gene alignments remained faster than both concatenated IQ-TREE analyses and IQ-TREE gene-tree inference followed by ASTRAL. When comparing the various quartet amalgamation algorithms, ASTRAQ always showed the shortest running times. Phyloformer and BetaInfer-ASTRAL were slower than PhyloAI across all empirical datasets (Fig. 8) on the concatenated alignments.

**Fig. 8.**
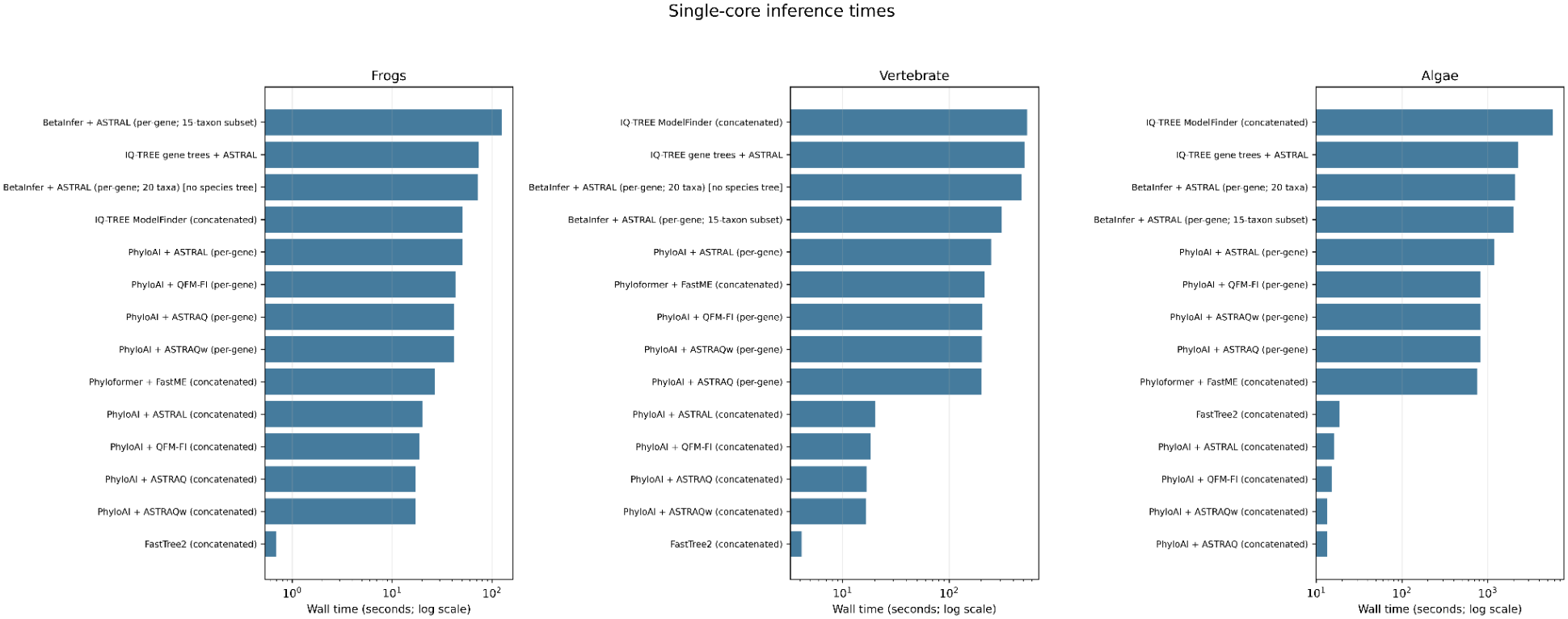
Timeplot of the single-core inferences on empirical protein datasets. Bars show wall-clock runtimes for phylogenetic reconstruction of the frog, vertebrate, and algae datasets; the x-axis is a log-scale. PhyloAI timings include model selection, site-pattern extraction, quartet predictions and tree reconstruction. Phyloformer timings include FastME reconstruction; IQ-TREE+ASTRAL timings include gene-tree inference and species-tree reconstruction. BetaInfer taxon subsets are indicated; unsuccessful runs are marked with “no species tree”. All runs were restricted to one CPU core.

## Discussion

### Dimensionality reduction enables the rapid reconstruction of accurate quartet trees

Using site pattern frequencies of quartet protein alignments presents a substantial computational challenge because these alignments have 160,000 possible site patterns. In this study, we show that dimensionality reduction can make this representation computationally practical while retaining information for quartet topology prediction. This allowed us to extend our previous approach (Kulikov et al., 2024) to a workflow for reconstructing larger trees from empirical protein alignments. The PCA tests illustrate an important distinction between explained variance and predictive information. Eight principal components explained approximately 99.8% of the variance in the fixed-length 1,000,000 amino acid alignments, but only approximately 51.4% in the variable-length dataset. Increasing the number of components to 128 raised the retained variance to 76.4%, yet did not substantially improve prediction accuracy. PhyloAI-PCA-LA also did not achieve the accuracy of the PhyloAI-Fisher NNs. Thus, although PCA enables substantial compression, a high explained variance should not be interpreted as evidence that the information required to distinguish topologies has been preserved. PhyloAI-Fisher uses 10,000 site pattern frequencies selected by the Fisher score together with the alignment length provided to a separate branch of the network. Unlike PCA, which maximizes the proportion of variance retained (Jolliffe & Cadima, 2016), Fisher-score feature selection prioritizes patterns that distinguish among quartet topologies (Fisher, 1936). PhyloAI-Fisher generally achieved the highest accuracy on the simulated data among machine learning approaches. These results show that preserving topology-informative features is more important for predicting quartet topologies than preserving feature-space geometry (GRP, SRP) or maximizing the proportion of variance retained. Increasing the number of Fisher-selected features from 10,000 to 20,000 or 40,000 did not improve prediction accuracy (Figs. S4-S5 and Tables S6-S7), suggesting that any additional phylogenetic signal may have been offset by increased model complexity and greater susceptibility to overfitting. Fisher-score feature selection evaluates each site pattern independently and may miss informative combinations of patterns. Future work could investigate feature-selection or dimensionality reduction methods that account for relationships among site patterns, potentially retaining additional phylogenetic information. We also benchmarked PhyloAI-Fisher against the six-state models as an alternative dimensionality-reduction strategy. Six-state recoding schemes, such as Dayhoff-6, were originally proposed to tackle the problem of alignment saturation and compositional heterogeneity (Susko & Roger, 2007) although the information lost through recoding can outweigh its benefits (Hernandez & Ryan, 2021). Recoding offers a more aggressive reduction than Fisher, decreasing the number of possible patterns from 160,000 to 1,296. Unlike the Fisher-score selection, recoding combines amino acids into predefined groups and therefore irreversibly merges patterns that may contain different phylogenetic information. Nevertheless, PhyloAI-6-state-LA models were competitive with PhyloAI-Fisher. Across 27 tests, PhyloAI-Fisher performed better in 17 cases (two significant), worse in nine (none significant), and equally in one. This indicates that six-state recoding can retain a considerable amount of phylogenetic signal under the conditions examined. However, our tests do not establish whether recoding improves robustness to compositional heterogeneity or saturation.

PhyloAI-Fisher retained accuracy comparable to DeepNNPhylogeny while using only 10,000 features. Across 36 simulation conditions, PhyloAI-Fisher outperformed DeepNNPhylogeny in 18 (two significant), performed worse in 15 (two significant) and achieved equal accuracy in three. Thus, a much smaller input representation supported similar overall predictive performance across the shared models. In addition, PhyloAI-Fisher includes 15 substitution models, compared to the four models available in DeepNNPhylogeny. IQ-TREE was more accurate than PhyloAI-Fisher in 125 of the 135 simulated comparisons. Not unexpectedly, resolving short internal branches remained particularly challenging, even with 10,000 amino acid alignments, mean PhyloAI-Fisher accuracy was 74.45% (Figs. S9-S11). Short internal branches contain limited phylogenetic signal and can be difficult to resolve even using maximum likelihood (Shavit et al., 2007; Di Franco et al., 2022, Kulikov et al. 2024). In contrast, PhyloAI-Fisher showed nearly perfect accuracy with long internal branches (Figs. S6-S8).

### A new machine learning pipeline for inferring N-taxon trees from empirical data

The high accuracy on simulated data allowed us to evaluate whether PhyloAI could also recover relationships from empirical protein alignments. The empirical analysis demonstrated high agreement (89.93-96.26%) between PhyloAI-Fisher predictions and IQ-TREE-inferred quartet topologies. Agreement between PhyloAI predicted quartets and reference trees was also high (84.25-95.49%). These comparisons support the practical applicability of PhyloAI. The higher reference-topology agreement observed for the empirical datasets than in short internal branch simulations suggests that the latter represent particularly challenging conditions that may be less prevalent among empirical quartets.

The high quartet agreement observed on empirical datasets enabled PhyloAI to recover topologies closely matching the published reference trees. To reconstruct larger N-taxon trees, the workflow combines PhyloAI-predicted quartets using ASTRAQ, ASTRAL, or QFM-FI. Although IQ-TREE showed a higher individual-quartet accuracy on simulated data, agreement with published reference topologies varied among empirical datasets. PhyloAI more closely matched the frog reference whereas IQ-TREE performed better for vertebrates and algae (Fig. 6). However, the limited number of empirical datasets precludes general conclusions about the relative performance of the two methods. In the vertebrate dataset, PhyloAI recovered lungfishes as the sister group to tetrapods, a fast and ancient divergence that has historically been difficult to resolve (Irisarri & Meyer, 2016). However, it did not recover a reference relationship of the Afrotheria and Xenarthra that has been central for debates about early placental evolution (Tarver et al., 2016), although the taxonomic representation is probably insufficient to resolve these specific relationships (Irisarri et al. 2017). In the algae dataset, PhyloAI did not recover Zygnematophyceae (*Spirogloea, Penium, Mesotaenium*) as sister to land plants, another historically difficult relationship to resolve (Wickett et al., 2014). These comparisons measure agreement with published reference topologies rather than definitive biological correctness, so accuracy remains difficult to assess. For the empirical datasets presented in this study, PhyloAI trees obtained from concatenated alignments were more similar to published reference trees than those reconstructed from quartet topologies inferred for all gene alignments. This is probably the case because shorter gene alignments contain less phylogenetic signal, making quartet predictions more error prone. The relative performance of data concatenation and summary-coalescent approaches likely depend on the level of gene-tree discordance, incomplete lineage sorting, or heterogeneous evolutionary processes in the dataset at hand. Concatenation can pool phylogenetic signal across individual loci but can also exacerbate systematic error in phylogenomic-scale datasets (Irisarri & Meyer, 2016; Irisarri et al., 2017; Shen et al., 2017) whereas summary coalescent analyses can outperform concatenation in the presence of high levels of incomplete lineage sorting (Mirarab et al., 2014), although they can also suffer from poorly resolved source locus trees (Molloy & Warnow, 2018).

Few machine-learning tools currently support N-taxon tree reconstruction from protein alignments (Ly-Trong et al., 2024; Nesterenko et al., 2025; Dotan et al., 2026). Among the machine learning methods evaluated here, PhyloAI offered the best overall balance of reference-topology agreement, computational efficiency, and applicability to empirical datasets. The machine learning phylogenetics pipeline presented here combines substitution model selection, quartet predictions, and quartet amalgamation. ModelDetector is a fast machine learning-based alternative to ModelFinder. It selected different models than ModelFinder for the frog and vertebrate datasets but agreed on the algae dataset. In the frog and vertebrate datasets, ModelDetector selected PhyloAI-models which produced a more accurate reconstruction for the frog dataset and both vertebrate trees had equal nRF distances, providing no evidence that ModelFinder improves tree reconstruction accuracy (Table. S9). ModelFinder consistently favoured Q.plant for frogs and vertebrates under AIC, AICc, and BIC, and the best tested variants of the ModelDetector-selected substitution models had substantially lower BIC support (ΔBIC = 992.40 and 637.56, respectively). For frogs, however, ModelDetector ranked Q.plant second (0.243), behind BLOSUM62 (0.369), suggesting partial agreement despite their different top-ranked models. The disagreement was more pronounced for vertebrates, where ModelDetector strongly favoured Q.insect (0.979). Regarding run times, ModelDetector was 60-9,000 times faster than ModelFinder, and therefore we selected ModelDetector to be used in conjunction with PhyloAI.

After comparing the performance of several quartet amalgamation algorithms, we favour ASTRAQ as the default amalgamation method in our pipeline, as it recovered the best frog tree and showed equal accuracy for the other approaches for concatenated vertebrate and algae analysis while requiring less computing time. Weighting did not consistently improve accuracy in our ASTRAQw analysis. Although wASTRAL benefited from weighting gene-tree quartets (Zhang & Mirarab, 2022), weighting methods do not always outperform their unweighted versions. In the noisy-quartet benchmark of Mim et al. (2023), QMC achieved the best accuracy among the tested methods in 20 out of 120 conditions, compared with 4 for wQMC. Together, these observations suggest that weighting offers potential benefits, although its usefulness may depend on the data and inference approach. The suitability of NN-assigned softmax probabilities as quartet weights also requires further evaluation. QFM-FI provides a useful alternative but did not consistently improve compared to ASTRAQ. Meanwhile, ASTRAL was slower than the other amalgamation methods without improving accuracy, making it a less favourable choice for our workflow. Together, these results support a workflow combining ModelDetector, PhyloAI-Fisher quartet predictions from concatenated alignments, and ASTRAQ amalgamation for fast and accurate phylogenetic reconstruction.

### Benchmark of available machine learning phylogenetic software

To our knowledge, this study introduces the first comparative benchmark of several machine learning methods for phylogenetic reconstruction on empirical protein datasets. Phyloformer estimates evolutionary distances from an alignment and reconstructs trees using FastME, whereas PhyloAI directly classifies quartet topologies before amalgamation. Reliance on a distance matrix may limit Phyloformer’s topological accuracy, since the conversion of alignments to distances removes information, which is an inherent limitation of distance-based phylogenetic methods (Yang, 1994) that is acknowledged by its authors (Nesterenko et al., 2025). In our benchmarks, Phyloformer produced substantially higher nRF distances than PhyloAI for frogs and vertebrates, although the difference was smaller for algae. Differences between the empirical datasets and the methods’ training distributions may also contribute, but this explanation requires further investigation. BetaInfer instead generates a Newick tree directly from unaligned sequences (Dotan et al., 2026). It requires accommodating the sequence input and producing a complete, valid tree within the available context and generation limits. In our tests, these constraints restricted both the eligible loci and the proportion of loci yielding valid trees. Of the 5 frog, 21 vertebrate and 107 algae loci, respectively, 3, 10, 58 (algae 15-taxon) and 44 (algae 20-taxon) passed the context-length filter; among these eligible loci, only 2, 5, 16, and 1 yielded valid gene trees. These results emphasize the importance of evaluating output validity.

PhyloAI’s compact representation also provides a substantial computational advantage. Model storage decreased from approximately 1.4 GB in DeepNNPhylogeny to 32 MB for PhyloAI-Fisher, a 44-fold decrease, and training time per epoch decreased from approximately one hour to 30 seconds, a 120-fold difference. Although training was performed on CPUs, GPU acceleration could further reduce training times for both architectures. PhyloAI also achieved substantially faster prediction through more efficient conversion of alignments to site patterns, batched predictions, and a simplified network architecture. For individual quartet predictions, PhyloAI was up to 294,000 times faster than IQ-TREE and up to 522 times faster than DeepNNPhylogeny (Kulikov et al., 2024), including pattern conversion and network prediction. These gains make PhyloAI a promising alternative for quartet analysis, which could be used among other applications, for assessing phylogenetic signal through an approach analogous to four-cluster likelihood mapping (Strimmer & Von Haeseler, 1997). Compared with unpartitioned IQ-TREE inference, the complete PhyloAI-ASTRAQ workflow showed 3.7 to 330-fold speedups. FastTree2 remained faster for frogs (1,845 sites) and vertebrates (9,587 sites), while PhyloAI workflow was faster for the longer concatenated algae alignment (38,278 sites). The simulated quartet timing benchmark also supports an increasing computational advantage with alignment length. Therefore, its application to genome-scale alignment could show even larger gains in computational efficiency. However, while PhyloAI scales well with alignment length the number of possible quartets increases rapidly with more taxa included. Further tests are therefore required to determine what proportion of predicted quartets can be retained without reducing the accuracy of the reconstructed tree.

### Conclusions

In this study, we show that Fisher-score feature selection enables compact and computationally efficient amino acid quartet prediction. We incorporate this feature into a new machine learning phylogenetic software, PhyloAI, which is a complete redesign of previously published NNs (DeepNNPhylogeny), including reduced input representation methods for amino acid alignments, faster site-pattern extraction, and a workflow for reconstructing larger N-taxon trees by quartet amalgamation. We conducted a first benchmark of available machine learning phylogenetic methods on empirical protein data, showing that PhyloAI outperforms all other available machine learning methods in both accuracy and computational efficiency. Although PhyloAI’s accuracy for individual quartet inference remains below that of maximum likelihood, our PhyloAI-enabled phylogenetic pipeline achieved comparable performances on empirical datasets.

## Acknowledgements

Computations were performed at the LIB HPC cluster and we thank Alex Donath and Sebastian Martin for technical support. The authors gratefully acknowledge the computing time and resources provided on the Marvin HPC cluster at the University of Bonn, as well as technical and scientific support from the HPC@HRZ team and the High Performance Computing & Analytics Lab (HPC/A Lab). We are grateful to Daria Yurlova for the amazing PhyloAI logo.

## Data Availability

The content of this paper corresponds to the PhyloAI version 1.0.0 (https://github.com/KulyaNikita/PhyloAI) and ASTRAQ version 0.5.8 (https://github.com/KulyaNikita/ASTRAQ). All the pre-trained PhyloAI-Fisher models used in the PhyloAI software can be accessedon Kaggle: (https://www.kaggle.com/models/nikitakulya/phyloai-protein-models).

## Usage of AI

The development of the main PhyloAI package was assisted with codex (OpenAI), the development of the dependencies (QPC, ASTRAQ, PolyMoSim) was assisted with Claude code (Anthropic). ChatGPT (OpenAI) was used for polishing the text of this manuscript.

