## Supplementary Materials for "PhyloAI: Feature Space Complexity Reduction for Amino Acid Quartet Tree Reconstruction and Scalable Phylogenetic Tree Inference"




- Data Simulation 1
- Dimensionality reduction with Principal Component Analysis and Random Projections 3
  - For the fixed-length simulated dataset 4
  - For the variable-length dataset 6
- Training on fixed-length 1,000,000 amino acid alignments 8
- Training on variable-length 50-1,000,000 amino acid alignments 9
- Neural Network Architectures 10
- Parameters of test simulations 11
- Supplementary Materials and Methods for BetaInfer 11
- Selection of the final architecture of PhyloAI-Fisher models 12
- Tests with Fisher NNs trained on fixed-length 1,000,000 amino acid alignments 13
- Tests with PhyloAI-Fisher NNs trained on variable-length dataset 15
- Supplementary results on simulated data 18
  - Long internal branches 18
  - Short internal branches 22
- Supplementary Results for BetaInfer analyses 26
- Supplementary Results on Empirical datasets 28
- Quartet Pattern Counter 59



This supplement provides additional methods and results for PhyloAI. The sections follow the order in which they are first cited in the main text, from data simulation and network training to evaluations on simulated and empirical datasets and the implementation of Quartet Pattern Counter.

#### Data Simulation

**Table S1**. Parameters used in training data simulation. Branch lengths are measured as the average number of substitutions per site. PCA: Principal component analysis; RP: random projections. Dayhoff-6, KGB-6, and S&R-6 are six-state recoded versions of Dayhoff, WAG, and JTT matrices, respectively.

| | |
|---|---|
| **Fixed-length training dataset alignment lengths** | 1,000,000 amino acids |
| **Variable-length training dataset alignment lengths** | 50-1,000,000 amino acids |
| **Terminal branch lengths** | 0.02-0.5 |
| **Internal branch lengths (intermediate to long)** | 0.02-0.5 |
| **Internal branch lengths (short)** | 0.001-0.02 |
| **Number of alignments with intermediate to long internal branch length** | 150,000 |
| **Number of alignments with short internal branch length** | 150,000 |
| **Proportion of invariant sites** | 0.0 to 0.5; uniformly distributed |
| **Shape parameter of gamma distribution** | 0.01 to 4.0; uniformly distributed |

| | |
| --- | --- |
| **Models included** | Dayhoff, JTT, WAG, LG, Blosum62, VT, PMB, DCMut, JTTCMut, Q.pfam, Q.plant, Q.yeast, Q.mammal, Q.bird, Q.insect<br>*Dayhoff-6, *KGB-6, *S&R-6 |
| **Size of simulated training data set array** | (300,000; 160,000) |
| **Size of training data set array after PCA reduction** | (300,000; 8) |
| **Size of training data set array after RP reduction** | (300,000; 1,396) |
| **Size of training data set array after six-state recoding** | (300,000; 1,296) |
| **Size of training data set array after feature selection with Fisher score** | (284,784; 10,000+1) |

#### Dimensionality Reduction with Principal Component Analysis and Random Projections

The first dimensionality reduction method we tested was principal component analysis (PCA). Using the fixed-length training dataset, we applied PCA to the 160,000 original features and retained the first 1024, 512, 256, 128, 64, 32, 16, 8, or 4 components (see Supplement; Principal Component Analysis and Random Projections Dimensionality Reduction section). We ultimately selected eight components that consistently explained more than 99% of the total variance for each substitution model on alignments of 1,000,000 amino acids (Supplement Fig. S1 & Table S2). For RP approaches, the number of RP components were chosen by balancing the dimensionality of the projected data against the error parameter, which specifies the maximum allowed distortion of pairwise distances when high-dimensional data are projected into a lower-dimensional space. For both GRP and SRP models, the number of projected dimensions was automatically determined by the training dataset size (300000,160000) and the specifier error parameter ($\varepsilon$), following the Johnson-Lindestrauss lemma (Dasgupta & Gupta, 2003). Setting $\varepsilon = 0.3$ resulted in 1,396 dimensions for all substitution models (Table S3). For the variable-length training dataset (Q.plant), we also fitted PCA models with 8, 16, 32, 64, and 128 components and calculated the cumulative explained variance for each configuration (Figure S2). Results showed that the principal components explained substantially less of the total variance when shorter alignments were also included (Figure S2).

##### Fixed-length simulated dataset

We selected the number of PCA components empirically because computational limitations prevented automatic dimensionality selection using Minka’s method (Minka, 2000) in our implementation. We also tested Kernel PCA methods, which add a non-linear component to dimensionality reduction. However, non-linear PCA models are heavy, on the order of hundreds of gigabytes, which makes them completely unsuitable for analysis. The first eight components explained approximately 99.8% of the total variance. Thus, substantial dimensionality reduction retained nearly all variation in this 1,000,000 amino acid alignment dataset (Fig. S1, Table S2).

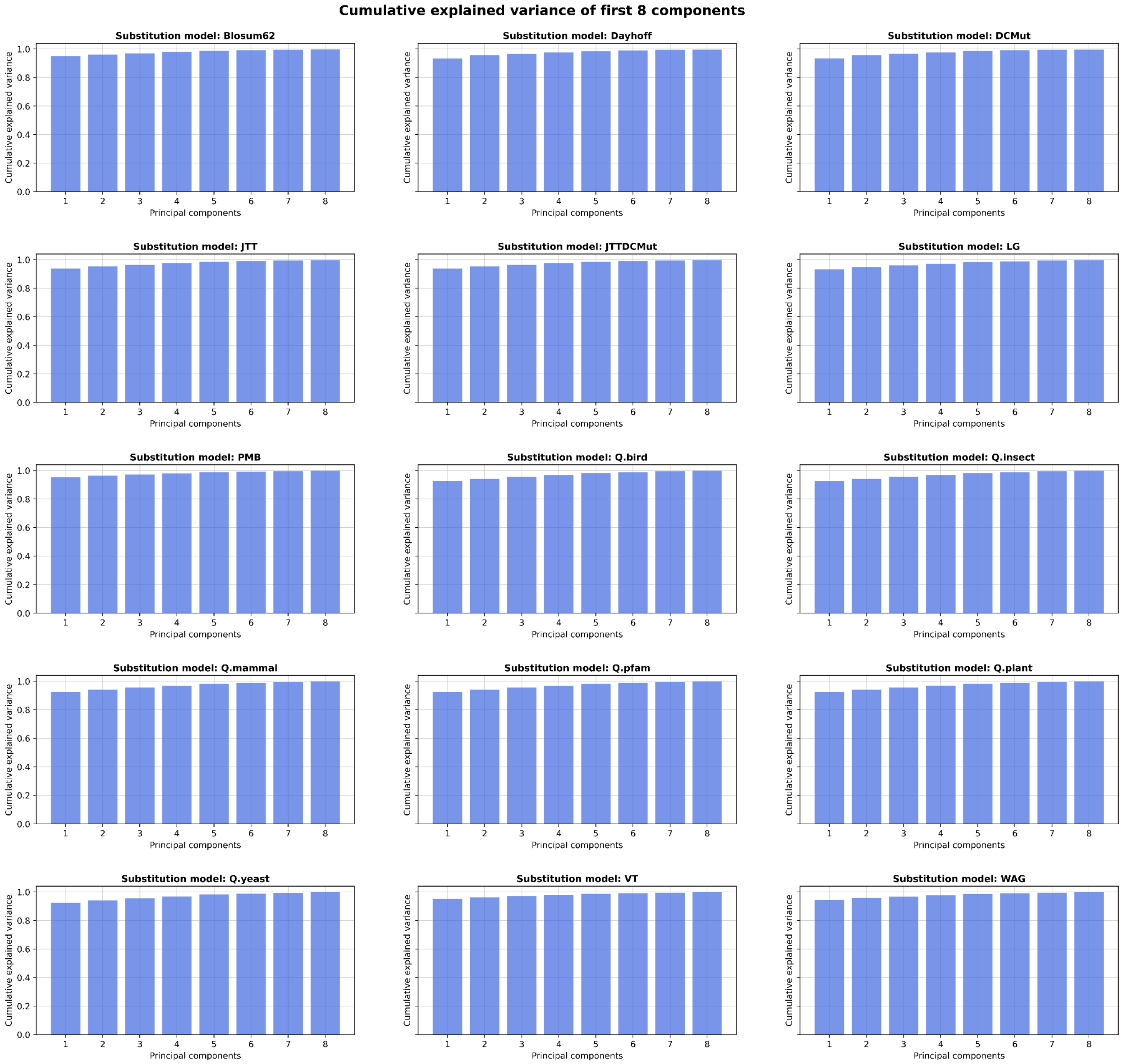


**Fig S1**. Explained variance by the first eight principal components of the amino acid models of PhyloAI models trained on 1,000,000 amino acid alignments.

**Table S2**: Explained variance (%) by the first eight principal components of the PCA.

| Model | Variance explained by the first eight principal components |
| --- | --- |
| Dayhoff | 0.998 |
| JTT | 0.9982 |
| WAG | 0.9983 |

| | |
| --- | --- |
| LG | 0.9980 |
| DCMut | 0.9982 |
| JTTCMut | 0.9982 |
| Blosum62 | 0.9983 |
| PMB | 0.9984 |
| VT | 0.998 |
| Q.pfam | 0.9979 |
| Q.plant | 0.9979 |
| Q.bird | 0.998 |
| Q.mammal | 0.9979 |
| Q.insect | 0.9979 |
| Q.yeast | 0.9979 |

#### Variable-length dataset

Given the moderate quartet prediction accuracy of PhyloAI-PCA, we examined how the inclusion of shorter alignments affected the proportion of variance retained by PCA. We applied PCA to the variable-length Q.plant training dataset with 8, 16, 32, 64, and 128 components. For each PCA model, cumulative explained variance was calculated by summing the explained variance of the retained components, rather than averaging values calculated separately for individual alignment lengths. The first eight components explained approximately 51% of the variance in the variable-length dataset (Fig. S2), while for the fixed-length Q.plant dataset that contains only alignments of 1,000,000 amino acids, the first eight components explained 99.80% (Table S2) of the variance. Increasing the number of retained components to 128 increased the cumulative explained variance to 76% (Fig. S2), which remained substantially below the proportion explained by just the first eight components in the fixed-length dataset. Retaining more than 128 components would increase the computational demand of the model, limiting the practical benefits of dimensionality reduction.

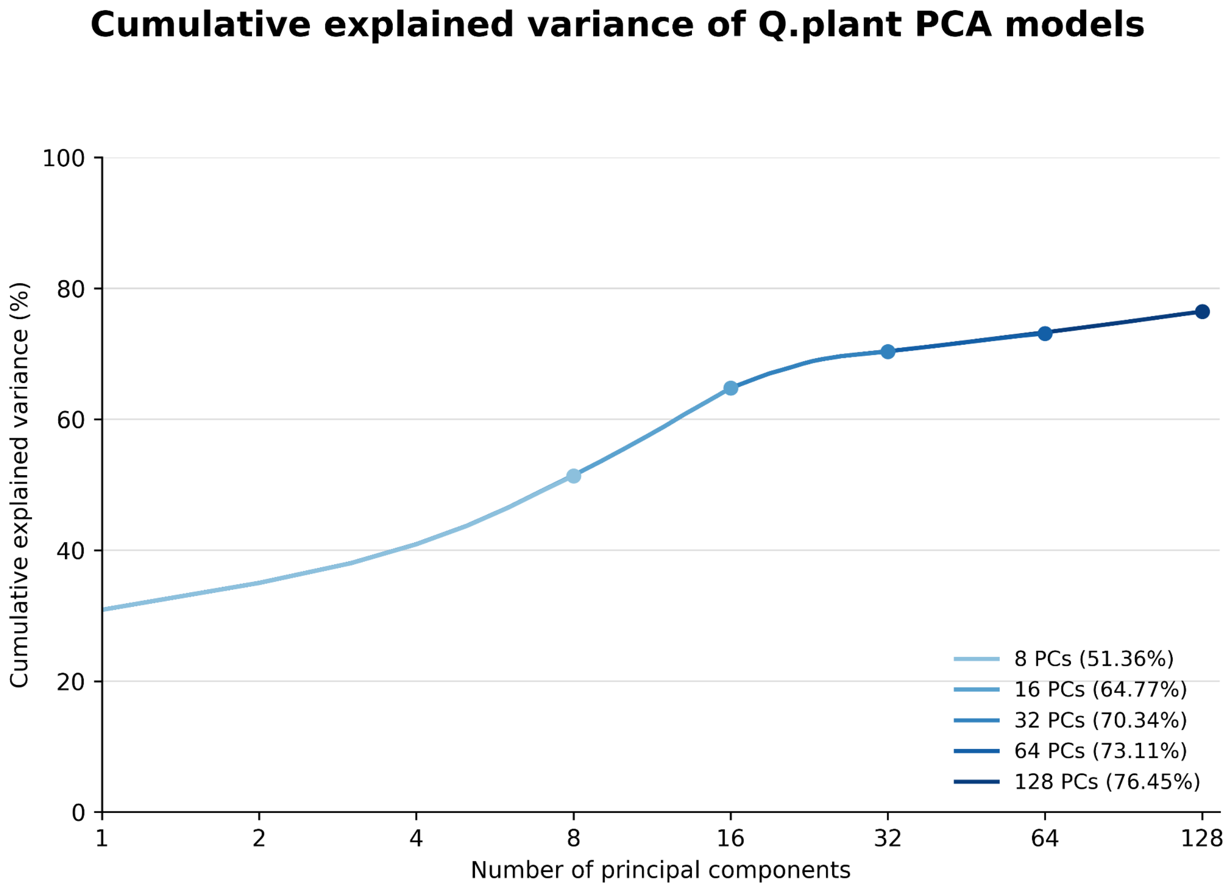


**Fig S2**. Explained variance by the first 8, 16, 32, 64, 128 components of the amino acid models of PhyloAI models trained on alignments with diverse length from 50 to 1,000,000 amino acids.

In addition to PCA methods, we also used Sparse Random Projections (SRP) and Gaussian Random Projections (GRP) methods; (https://scikit-learn.org/1.5/modules/random_projection.html#random-projection) to reduce dataset complexity. To reduce input dimensionality and facilitate NNs’ training while limiting projection error, we tested $\varepsilon$ values of 0.1, 0.2, 0.3. The resulting number of dimensions are shown in Table 3S.

For both GRP and SRP, the number of target dimensions was set to the minimum given by the Johnson–Lindenstrauss lemma for a given $\varepsilon$ (Dasgupta & Gupta, 2003; Achlioptas, 2003). This bound depends only on the number of samples and on $\varepsilon$, not on the original dimensionality of the data or on the type of projection. Because all datasets contained the same number of samples, GRP and SRP were therefore projected to the same number of dimensions for a given $\varepsilon$, independent of the substitution model. Note that the Johnson–Lindenstrauss bound guarantees the approximate preservation of pairwise distances, not optimal classification accuracy. Because PhyloAI-RP achieved the lowest accuracies of all tested approaches, we did not pursue random projections further.

Both PCA and RPs are implemented in Scikit-learn Python library (Pedregosa et al., 2011) and were integrated into the PhyloAI model training code.

**Table S3**. Number of dimensions of amino acid dataset after Random Projections.

| **For all aa models** | | | |
| --- | --- | --- | --- |
| | $\varepsilon=0.1$ | $\varepsilon=0.2$ | $\varepsilon=0.3$ |
| GRP | 10774 | 2900 | 1396 |
| SRP | 10774 | 2900 | 1396 |

#### Training on fixed-length 1,000,000 amino acid alignments

PhyloAI-PCAs was trained on the training data after projection onto the first eight principal components, i.e. on one (300,000; 8) matrix per substitution model. Because of the much smaller number of input features, we used a considerably simpler and shallower network than Kulikov et al. (2024) (Fig. S3) as more complex architectures resulted in lower overall accuracies (not shown). To train NNs on data reduced with GRP and SRP as well as for six-state models, we used the three-branch architecture (B3) from DeepNNPhylogeny because it achieved the highest overall accuracy in Kulikov et al., (2024). For the NNs trained on the site patterns chosen by the Fisher score, we used the B1 and B3 architectures from DeepNNPhylogeny (Kulikov et al. 2024; Fig. S3). NNs trained on Fisher-score-selected site patterns from the fixed-length dataset showed lower accuracies and were therefore not included in the final comparisons.

#### Training on variable-length 50-1,000,000 amino acid alignments

Using this dataset, we trained length-aware NNs with PCA-based dimensionality reduction (PhyloAI-PCA-LA). We initially tested 32, 64, and 128 principal components (PCA32, PCA64, PCA128), each combined with the alignment length provided either as a raw value or log10-transformed. These variants were evaluated on alignments simulated under Q.plant. PhyloAI-PCA-LA used a shallow architecture (Fig. S3), whereas the length-aware NNs on six-state recoded alignments (PhyloAI-6-state-LA) used the B3 architecture adapted from DeepNNPhylogeny (Kulikov et al. 2024).

### Neural Network Architectures

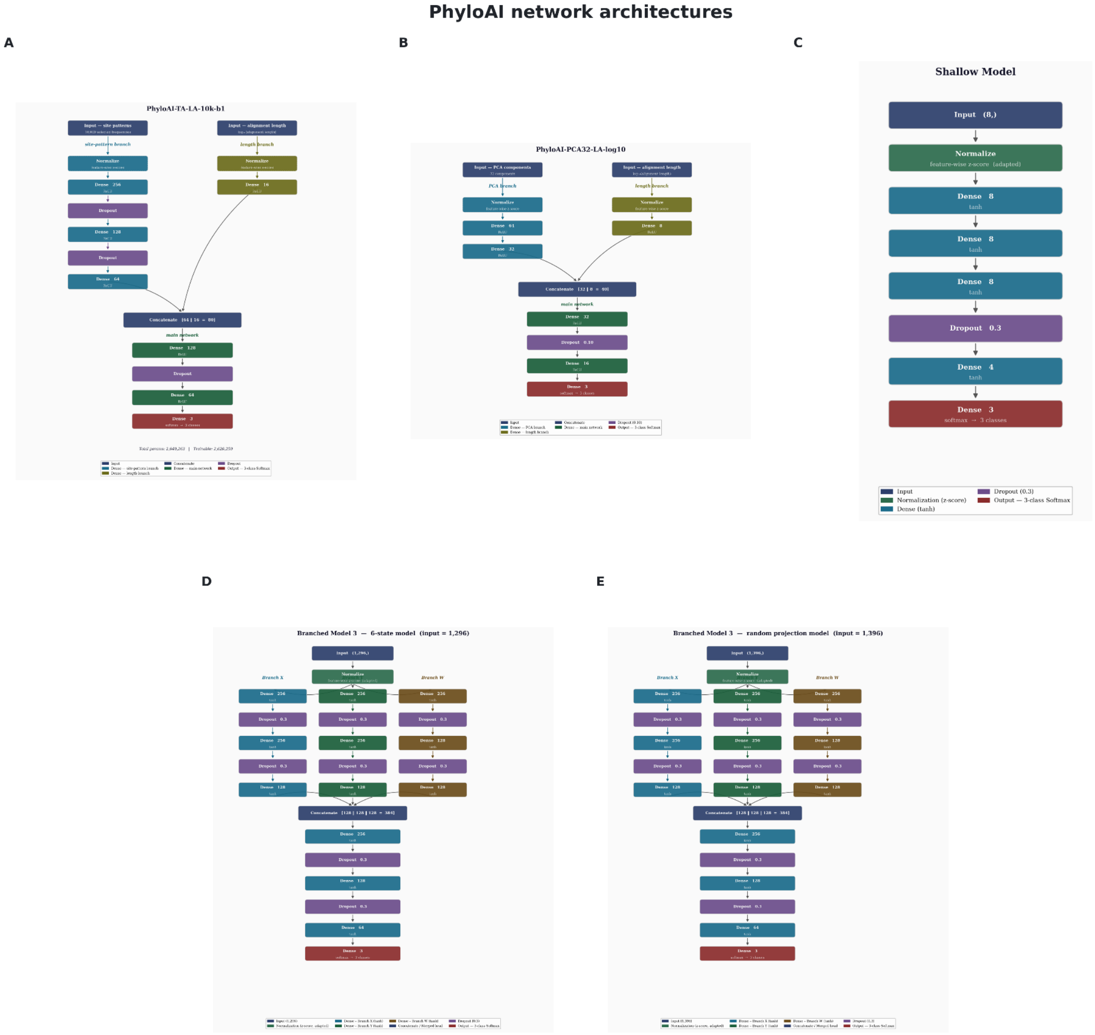



**Fig S3**. Schematic representation of the five neural network architectures used in this study. The top row shows (A) the PhyloAI-Fisher-10k architecture, which uses as input 10,000 Fisher-score-selected site-pattern features together with alignment length; (B) the length-aware shallow architecture using as input 32 PCA features and alignment length; and (C) the shallow architecture applied to eight PCA-reduced features. The bottom row shows (D) the three-branch B3 architecture applied to 1,296 features obtained by six-state recoding and (E) the three-branch B3 architecture applied to 1,396 features obtained by random projection.

### Parameters of test simulations

**Table S4**. Branch length ranges used in test data simulation. Branch length is measured by the average number of substitutions per site.

| Mode | Terminal Branches | Internal Branch |
| --- | --- | --- |
| Long internal | (0.02-0.5) | (0.1-0.5) |
| Intermediate internal | (0.02-0.5) | (0.02-0.1) |
| Short internal | (0.02-0.5) | (0.001-0.02) |

### Supplementary Materials and Methods for BetaInfer

Gaps from empirical alignments were removed prior to analysis. Two taxon-sampling strategies were evaluated. BetaInfer’s context-length limit of 2,048 tokens did not allow to conduct the analysis on concatenated alignments, therefore we inferred individual gene trees with BetaInfer and subsequently combined them using ASTRAL to reconstruct species trees. Initial analyses used the 20-taxon input limit of the program by excluding no taxa from frogs, three taxa from vertebrates (*Gallus gallus*, *Macropus eugenii*, *Taeniopygia guttata*), and one from algae (Chara). Excluded taxa were chosen randomly while maintaining the phylogenetic diversity in each dataset. Subsequent analyses targeted 15 taxa to reduce prompt length and keep taxon sampling closer to the model’s training range. Taxon absence in individual loci resulted in eligible 15-taxon analyses containing 11-15 taxa for frogs (excluded: *Alytes obstetricans, Bombina orientalis, Discoglossus sp., Pelobates sp., Pseudhymenochirus merlini*), 13-15 for vertebrates (excluded: *Lepidosiren paradoxa, Gallus gallus, Macropus eugenii, Anolis carolinensis, Ornithorhynchus anatinus, Takifugu rubripes, Pelodiscus sinensis, and Taeniopygia guttata*), and 8-15 for algae (excluded: *Amborella, Chara, Chlamydomonas, Mesotaenium, Ostreococcus, Penium*). Genes requiring 2,048 tokens or more were excluded before inference (Table S5). Generated leaves were mapped back to the input taxa. BetaInfer occasionally generated malformed Newich trees, omitted input taxa or duplicated taxon identifiers, therefore output trees were accepted only if they ended with a semicolon, contained balanced parentheses, and represented every expected taxon exactly once, without duplicated, missing or additional leaves. Valid gene trees generated by BetaInfer were supplied as unrooted trees to ASTRAL v.5.7.8. The initial analyses produced no valid trees for frogs or vertebrates and the single loci for algae dataset. The 15-taxon analyses yielded final trees containing 11 frog, 15 vertebrate, and 15 algae taxa (Table S5). Thus, reducing taxon sampling increased the number of genes passing the token filter.

**Table S5.** Gene presence in empirical datasets analysed by BetaInfer.

| Analysis | Dataset | Total genes | Excluded by token limit | Eligible genes | Rejected output | Valid gene trees |
| --- | --- | --- | --- | --- | --- | --- |
| 20-taxon | Frogs | 5 | 4 | 1 | 1 | 0 |
| 20-taxon | Vertebrates | 21 | 12 | 9 | 9 | 0 |
| 20-taxon | Algae | 107 | 63 | 44 | 43 | 1 |
| 15-taxon | Frogs | 5 | 2 | 3 | 1 | 2 |
| 15-taxon | Vertebrates | 21 | 11 | 10 | 5 | 5 |
| 15-taxon | Algae | 107 | 49 | 58 | 42 | 16 |

#### Selection of the final architecture for PhyloAI-Fisher models

Tests on WAG and Q.plant alignments showed that topology- and length-aware NNs with Fisher score-selected features (PhyloAI-Fisher) outperformed models that ignore alignment length (PhyloAI-TA) trained on fixed-length alignments and models that use PCA to reduce site pattern complexity (PhyloAI-PCA-LA) trained on variable-length alignments reduced to 32, 64, or 128 retained principal components. Among the architectures and feature set tested: B1 and 10,000 Fisher-selected features performed best (Fig. S5). Therefore, PhyloAI-Fisher models with B1 architecture and $10^3$ features were retained for the further tests described here. For the detailed comparisons see the sections below (Fig. S4-S5 and Tables S6-S7).

### Tests with Fisher NNs trained on fixed-length 1,000,000 amino acid alignments

Across all tested methods, quartet-topology accuracy increased with alignment length and internal branch length (Figure S4, Table S6). IQ-TREE achieved the highest accuracy in every condition, followed generally by DeepNNPhylogeny and PhyloAI-PCA. The PhyloAI-Fisher models performed best with 10,000 selected patterns; increasing the representation to 20,000 or 40,000 patterns did not improve accuracy, and the B1 and B3 architectures performed similarly. All methods approached perfect accuracy for 10,000-amino acid alignments with long internal branches, whereas short internal branches remained challenging even with long alignments. These results indicate that adding more selected site-pattern features alone does not improve PhyloAI-Fisher inference and that performance is primarily limited by weak phylogenetic signal in datasets simulated under short internal branches.

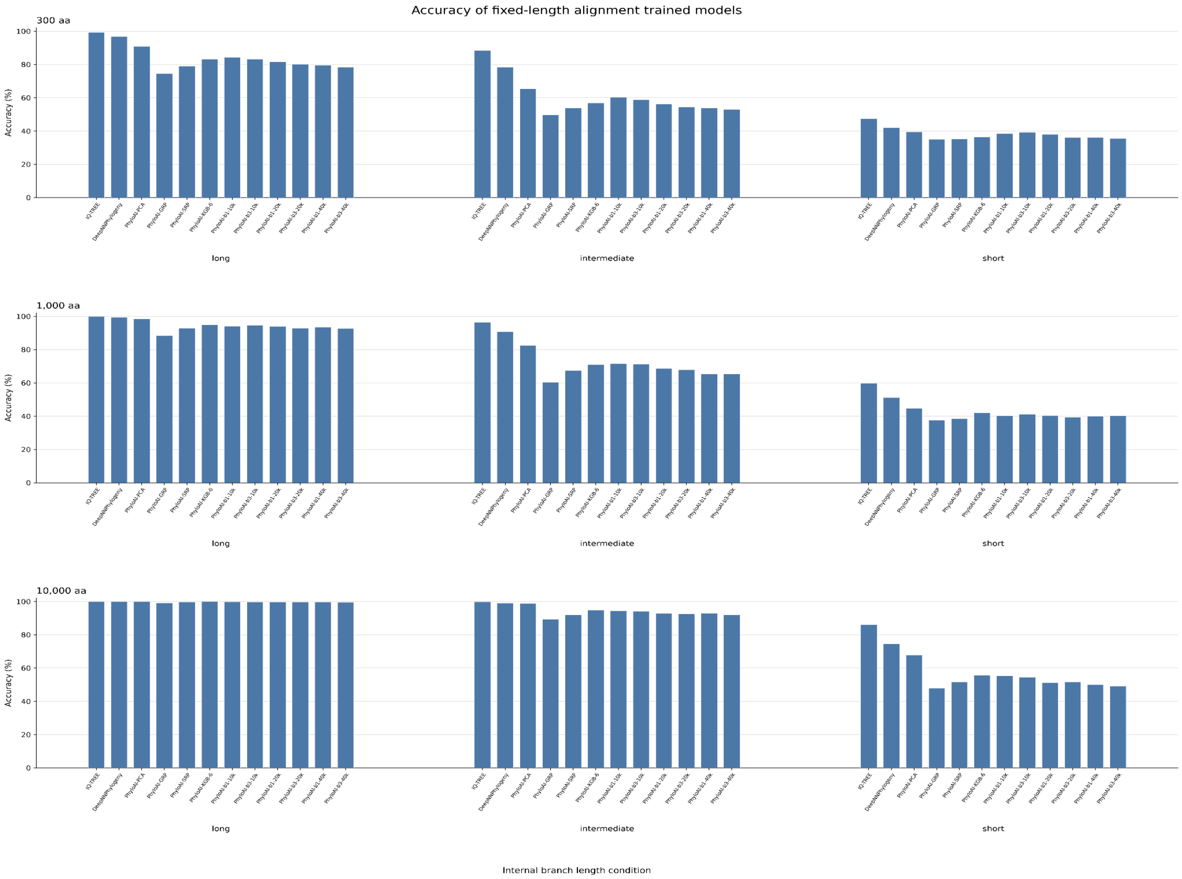

**Fig. S4** Quartet-topology prediction accuracy of fixed-length alignment trained models for WAG-simulated alignments of 300, 1,000, and 10,000 amino acids. Internal branches were sampled from short (0.001-0.02), intermediate (0.02-0.1), or long (0.1-0.5 substitutions per site) ranges; bars show accuracy across 3,000 simulated quartets per condition.

**Table S6.** Quartet-topology prediction accuracy (%) of fixed alignment length trained models across alignment lengths and internal-branch-length conditions. Internal branches were short (0.001-0.02), intermediate (0.02-0.1), or long (0.1-0.5 substitutions per site). aa : amino acid

| Model | 300 aa long | 300 aa intermediate | 300 aa short | 1000 aa long | 1000 aa intermediate | 1000 aa short | 10000 aa long | 10000 aa intermediate | 10000 aa short |
| --- | --- | --- | --- | --- | --- | --- | --- | --- | --- |
| **IQ-TREE** | 99.3 | 88.5 | 47.5 | 99.9 | 96.4 | 59.9 | 100 | 99.8 | 86.1 |
| **DeepNNPhylogeny** | 96.9 | 78.4 | 42.0 | 99.5 | 90.8 | 51.3 | 100 | 99.0 | 74.5 |
| **PhyloAI-PCA** | 90.9 | 65.5 | 39.6 | 98.5 | 82.5 | 44.8 | 100 | 98.9 | 67.9 |
| **PhyloAI-GRP** | 74.5 | 49.7 | 35.1 | 88.5 | 60.5 | 37.5 | 99.2 | 89.3 | 47.9 |
| **PhyloAI-SRP** | 79.1 | 53.9 | 35.3 | 92.9 | 67.4 | 38.6 | 99.8 | 92.0 | 51.7 |
| **PhyloAI-KGB-6** | 83.2 | 57.0 | 36.4 | 94.8 | 71.1 | 42.1 | 99.9 | 94.8 | 55.8 |
| **PhyloAI-b1-10k** | 84.3 | 60.3 | 38.4 | 94.2 | 71.5 | 40.4 | 99.9 | 94.5 | 55.4 |

| | | | | | | | | | |
|---|---|---|---|---|---|---|---|---|---|
| **PhyloAI-b3-10k** | 83.2 | 58.8 | 39.3 | 94.6 | 71.4 | 41.2 | 99.8 | 94.2 | 54.4 |
| **PhyloAI-b1-20k** | 81.6 | 56.3 | 38.1 | 94.0 | 68.8 | 40.5 | 99.7 | 92.9 | 51.2 |
| **PhyloAI-b3-20k** | 80.2 | 54.4 | 36.1 | 92.9 | 67.9 | 39.4 | 99.7 | 92.5 | 51.7 |
| **PhyloAI-b1-40k** | 79.5 | 53.9 | 36.2 | 93.6 | 65.5 | 40.1 | 99.7 | 93.0 | 50.2 |
| **PhyloAI-b3-40k** | 78.5 | 53.1 | 35.5 | 92.7 | 65.5 | 40.3 | 99.5 | 91.9 | 49.1 |

#### Tests with PhyloAI-Fisher NNs trained on variable-length datasets

Among PhyloAI models, the topology- and length-aware B1 network using 10,000 selected site patterns (*PhyloAI-Fisher*) achieved the highest overall accuracy and was the best PhyloAI model in six of the nine conditions. The corresponding B3 model performed similarly and was marginally more accurate for short internal branches at alignment lengths of 300 and 10,000 amino acids. Increasing the number of selected patterns from 10,000 to 20,000 or 40,000 did not improve performance, suggesting that the additional features provided little useful phylogenetic information or reduced generalization. Length-aware PCA models modestly improved upon conventional PCA in some short-alignment and intermediate-branch conditions, but differences among 32, 64, and 128 components and between raw and log-transformed alignment length were generally small. The best Q.plant PhyloAI model closely matched the accuracy of NNs trained on original site patterns, although IQ-TREE remained more accurate.

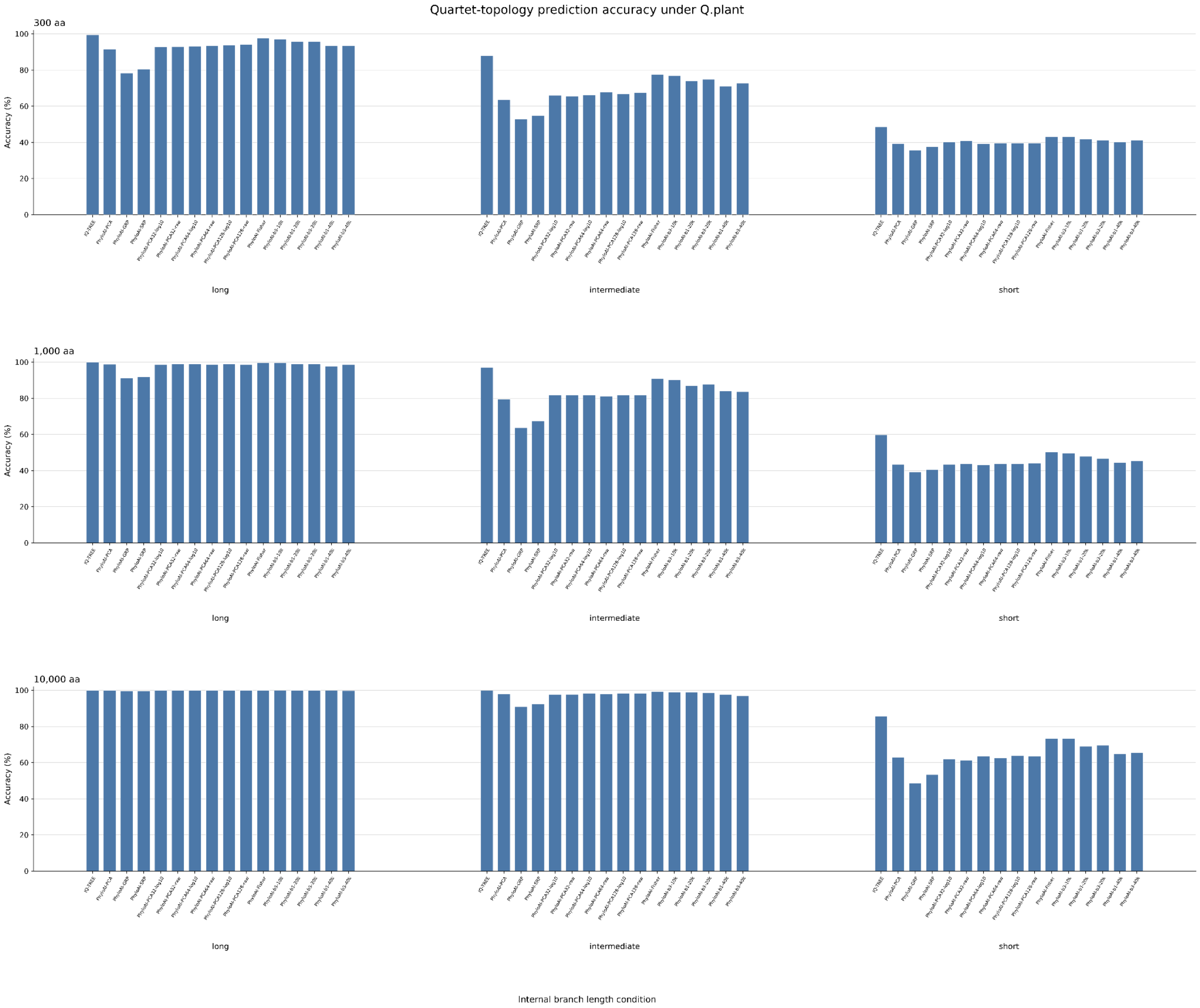


**Fig S5**. Quartet-topology prediction accuracy under the Q.plant substitution model across alignment lengths of 300, 1,000, and 10,000 amino acids. Internal branches were sampled from short (0.001-0.02), intermediate (0.02-0.1), or long (0.1-0.5 substitutions per site) ranges. Bars show accuracy across 3,000 simulated quartets per condition.

**Table S7**. Quartet-topology prediction accuracy (%) of IQ-TREE and PhyloAI models for Q.plant-simulated alignments. Results are reported for three alignment lengths and short (0.001-0.02), intermediate (0.02-0.1), and long (0.1-0.5 substitutions per site) internal branches. Each value is based on 3,000 simulated quartets without bootstrap resampling. aa : amino acids.

| Model | 300 aa long | 300 aa intermediate | 300 aa short | 1000 aa long | 1000 aa intermediate | 1000 aa short | 10000 aa long | 10000 aa intermediate | 10000 aa short |
|---|---|---|---|---|---|---|---|---|---|
| **IQ-TREE** | 99.4 | 88.0 | 48.5 | 100 | 97.0 | 59.8 | 100 | 99.8 | 85.7 |
| **PhyloAI-PCA** | 91.6 | 63.6 | 39.3 | 98.8 | 79.5 | 43.3 | 100 | 98.1 | 63.0 |
| **PhyloAI-GRP** | 78.3 | 53.0 | 35.5 | 91.2 | 63.7 | 39.1 | 99.6 | 91.0 | 48.6 |
| **PhyloAI-SRP** | 80.4 | 54.8 | 37.6 | 91.7 | 67.3 | 40.5 | 99.6 | 92.3 | 53.3 |
| **PhyloAI-LA-PCA32-raw** | 92.9 | 65.6 | 40.8 | 98.9 | 81.7 | 43.7 | 100 | 97.8 | 61.2 |
| **PhyloAI-LA-PCA32-log** | 92.7 | 66.0 | 40.1 | 98.5 | 81.8 | 43.3 | 100 | 97.7 | 62.0 |
| **PhyloAI-LA-PCA64-raw** | 93.4 | 67.8 | 39.6 | 98.7 | 81.1 | 43.7 | 100 | 98.0 | 62.6 |
| **PhyloAI-LA-PCA64-log** | 93.0 | 66.1 | 39.3 | 98.9 | 81.9 | 43.2 | 100 | 98.3 | 63.5 |
| **PhyloAI-LA-PCA128-raw** | 94.1 | 67.4 | 39.5 | 98.5 | 81.9 | 44.1 | 100 | 98.3 | 63.4 |
| **PhyloAI-LA-PCA128-log** | 93.8 | 66.7 | 39.6 | 98.9 | 81.7 | 43.7 | 100 | 98.4 | 63.7 |

| | | | | | | | | | |
|---|---|---|---|---|---|---|---|---|---|
| **PhyloAI-Fisher-10k-b1** | 97.6 | 77.5 | 43.0 | 99.5 | 90.9 | 50.3 | 100 | 99.2 | 73.3 |
| **PhyloAI-Fisher-10k-b3** | 97.1 | 76.8 | 43.2 | 99.5 | 90.1 | 49.6 | 99.9 | 99.0 | 73.4 |
| **PhyloAI-Fisher-20k-b1** | 95.7 | 73.9 | 41.9 | 99.0 | 86.9 | 47.8 | 100 | 98.9 | 68.9 |
| **PhyloAI-Fisher-20k-b3** | 95.8 | 74.8 | 41.3 | 98.9 | 87.7 | 46.5 | 100 | 98.5 | 69.6 |
| **PhyloAI->Fisher-40k-b1** | 93.5 | 71.0 | 40.2 | 97.6 | 84.0 | 44.4 | 99.9 | 97.7 | 64.7 |
| **PhyloAI-Fisher-40k-b3** | 93.4 | 72.8 | 41.1 | 98.5 | 83.5 | 45.2 | 99.8 | 96.9 | 65.6 |

#### Supplementary results on simulated data

##### Long internal branches

For long internal branches (0.100-0.500 substitutions per site), PhyloAI-Fisher outperformed PhyloAI-PCA, particularly for shorter alignments (Figs. S6-S8). PhyloAI-Fisher mean accuracies were 97.29%, 99.56%, and 99.98% at 300, 1,000, 10,000 amino acid-long alignments, respectively, compared to 90.86%, 98.28%, and 99.94% for PCA. Differences between PhyloAI-Fisher and PhyloAI-PCA were statistically significant for 15, 14, and 1 of the 15 substitution models at alignment lengths of 300, 1,000, 10,000 amino acid sites, respectively (p-value $< 0.05$ after Holm-Bonferroni correction).

PhyloAI-Fisher and PhyloAI-6-state-LA showed similar results: 97.21% versus 97.27% accuracy at 300 amino acids, 99.54% versus 99.54% at 1,000 amino acids, and 100.00% versus 99.96% at 10,000 amino acids. Differences were not statistically significant. PhyloAI and DeepNNPhylogeny showed 97.32% versus 96.83%, 99.55% versus 99.48%, and 99.99% versus 99.99%, respectively. PhyloAI-Fisher was significantly better for JTTDCMut at 300 amino acids (97.50% versus 96.47%; p-value=0.00455 with Holm-Bonferroni correction). The absence of significant differences at longer alignments reflects near-perfect performance of the various PhyloAI models. Although PhyloAI-Fisher showed the highest accuracy among NN models for long internal branches, maximum likelihood inference was more accurate in almost all performed tests (Fig. S6-8).

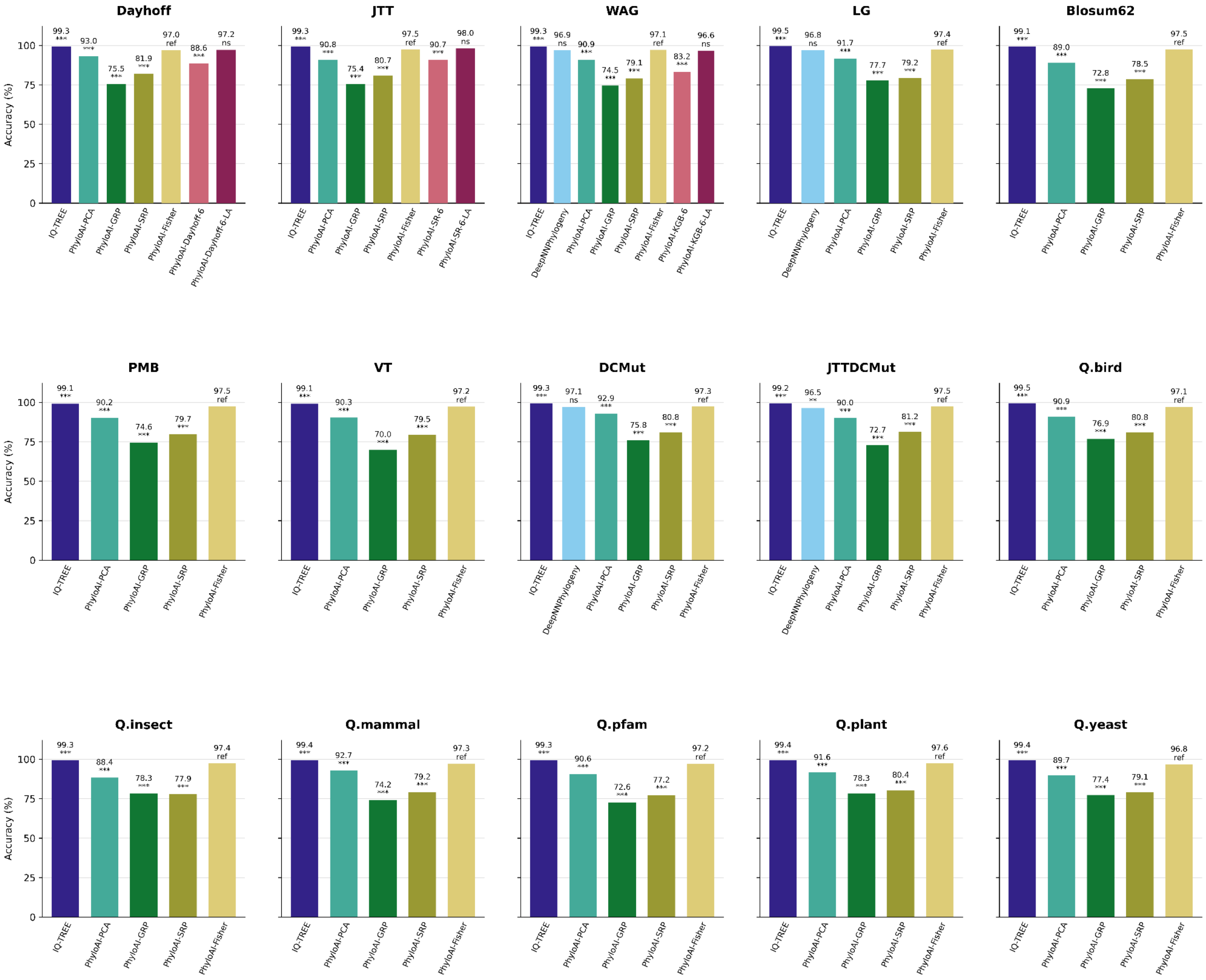



**Fig. S6** Quartet topology prediction accuracy across 15 amino-acid substitution models for 300 amino acid simulated alignments with long internal branches (0.100-0.500 per site). Each method was evaluated on 3,000 quartets. The statistical differences of all methods are compared against PhyloAI-Fisher models using paired McNemar tests with Holm-Bonferroni corrections. p-values with $p \geq 0.05$, $0.01 < p \leq 0.05$, $0.001 < p \leq 0.01$ and $p \leq 0.001$ are flagged with “ns”, “*”, “**”, and “***”, respectively.

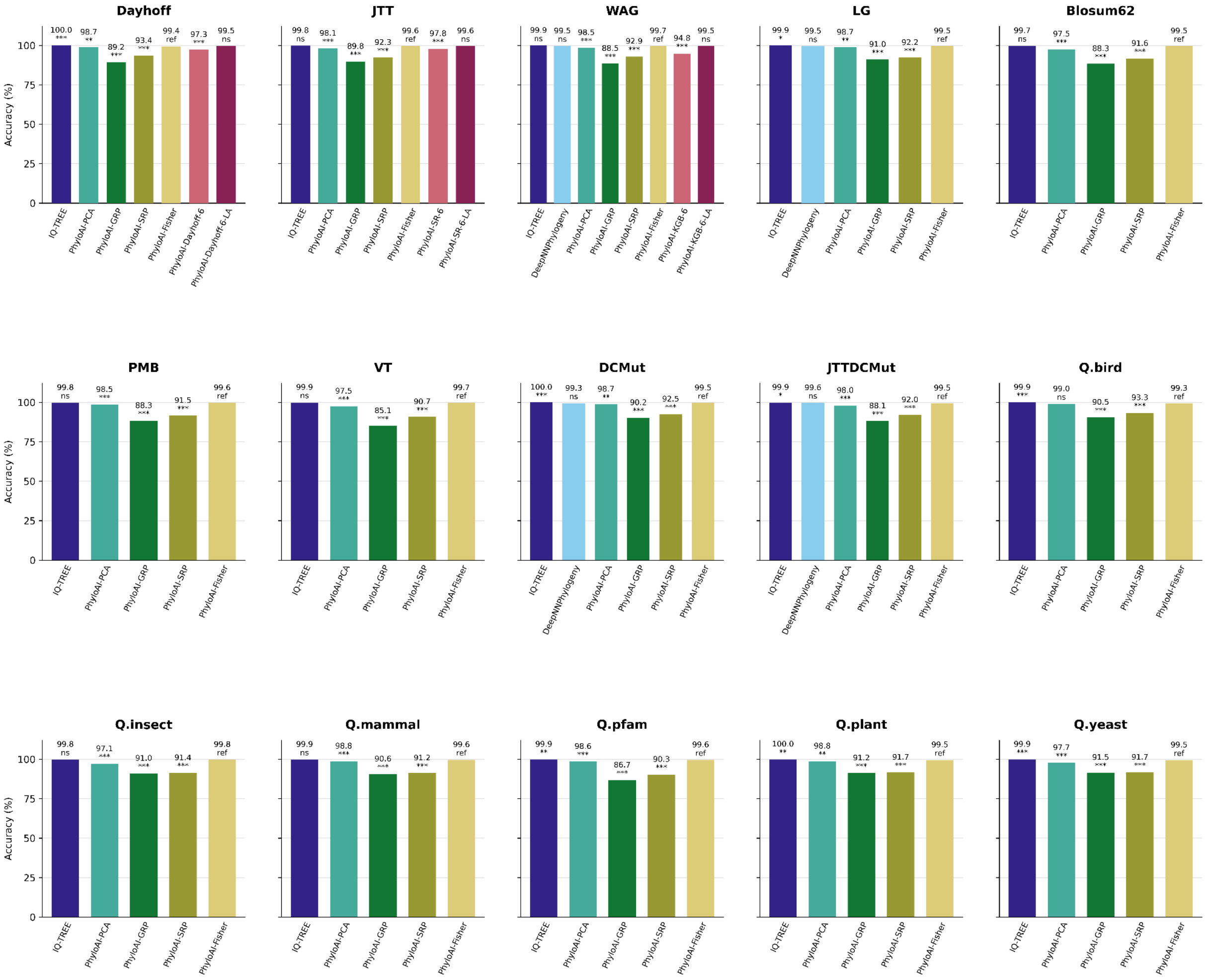


**Fig. S7.** Quartet topology prediction accuracy across 15 amino-acid substitution models for 1,000 amino acid simulated alignments with long internal branches (0.100-0.500 per site). Each method was evaluated on 3,000 quartets. Statistical comparisons follow Fig. S6.

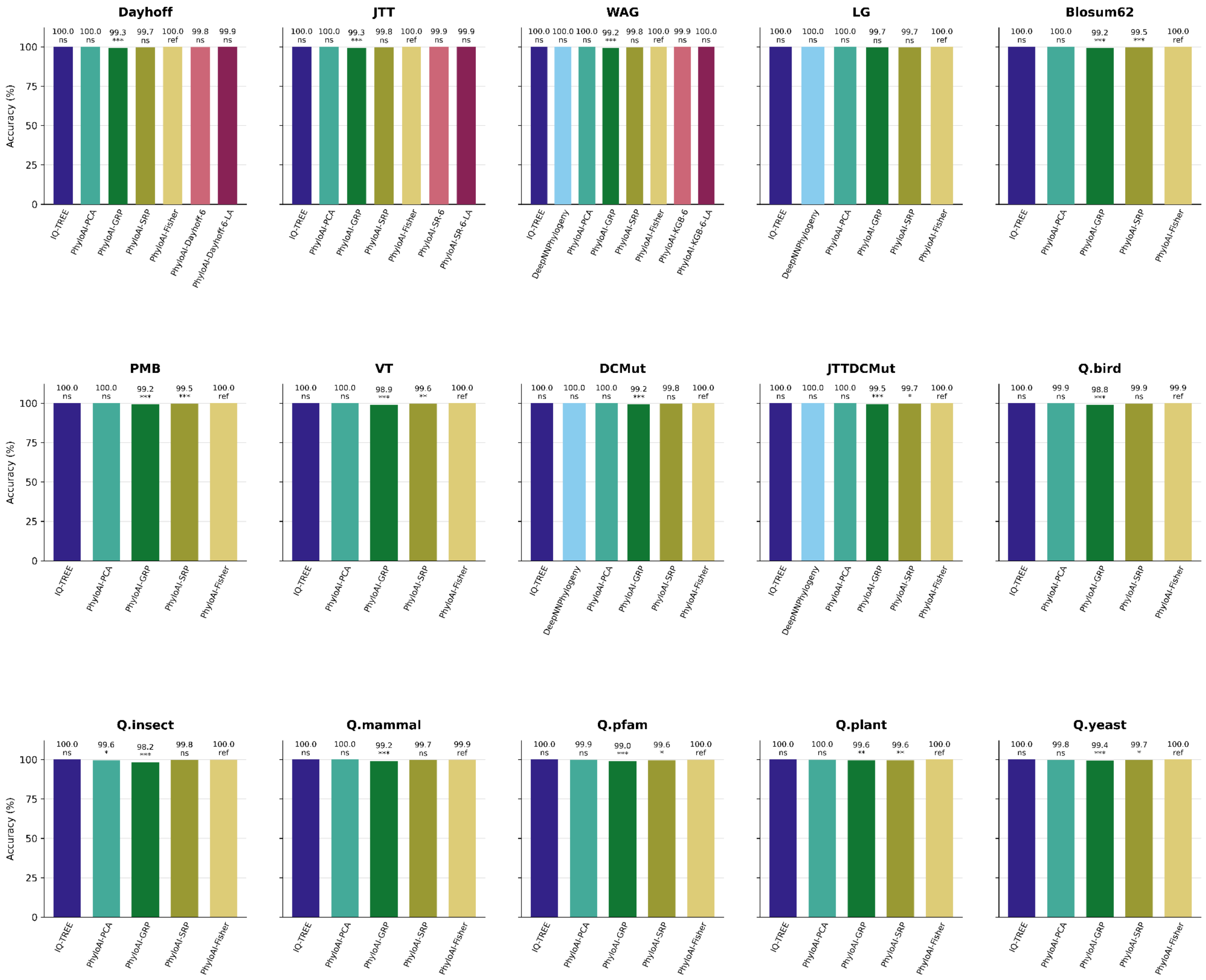



**Fig. S8.** Quartet topology prediction accuracy across 15 amino-acid substitution models for 10,000aa simulated alignments with long internal branches (0.100-0.500 per site). Each method was evaluated on 3,000 quartets. Statistical comparisons follow Fig. S6.

##### Short internal branches

For alignments simulated with short internal branches (0.001-0.020 substitutions per site), prediction accuracy of all methods was substantially lower than for those simulated under long internal branch lengths (Figs. 9S-11S). Mean PhyloAI-Fisher accuracies were 43.41%, 50.70%, and 74.45% at 300, 1,000, 10,000 amino acids, respectively, compared to 39.32%, 44.22% and 64.23% of PhyloAI-PCA. PhyloAI-Fisher showed a significantly higher accuracy (p-value $< 0.05$) than PhyloAI-PCA for all tests, except LG (42.73% versus 40.23%; p-value = 0.1443 with Holm-Bonferroni correction) and Q.mammal (41.97% versus 39.60%; p-value = 0.0818 with Holm-Bonferroni correction) both at 300 amino acids.

Compared with PhyloAI-6-state-LA, PhyloAI-Fisher showed slightly higher mean accuracy: 43.34% versus 42.56%, 50.84% versus 50.19%, and 74.43% versus 73.74% at 300, 1,000, 10,000 amino acids, respectively. None of the differences were significant. Compared to DeepNNPhylogeny, mean accuracies were 43.62% versus 42.89%, 51.27% versus 51.33%, and 74.57% versus 76.23%, respectively. The only significant difference was observed for the LG model at 10,000 amino acids, where DeepNNPhylogeny outperformed PhyloAI-Fisher (77.03% versus 73.57%, p-value = 0.000134 after Holm-Bonferroni correction).

Although PhyloAI-Fisher showed the highest accuracy among all NN models for short internal branches, maximum likelihood inference was always more accurate (Figs. S9-S11).

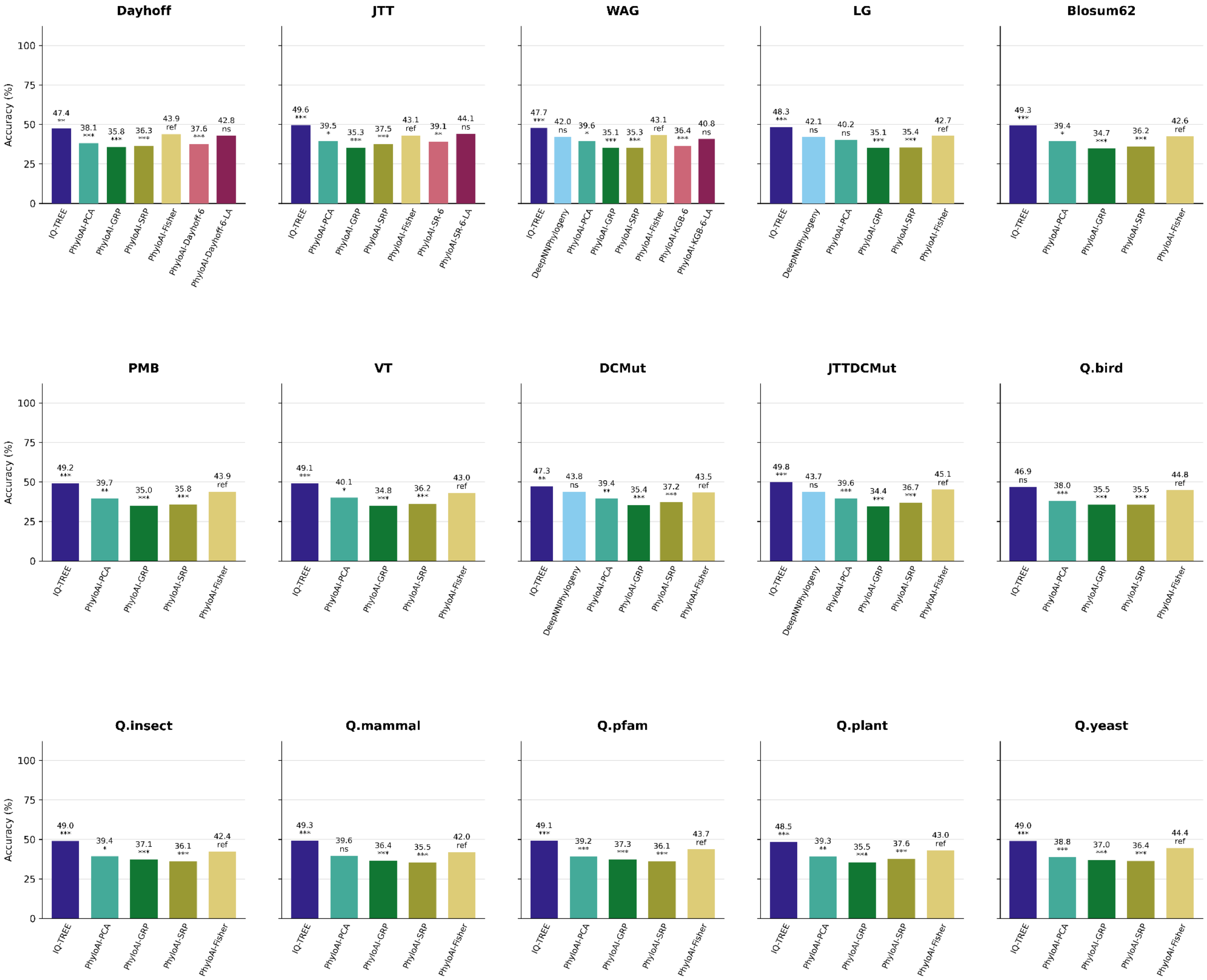


**Fig. S9.** Quartet topology prediction accuracy across 15 amino-acid substitution models for 300 amino acid simulated alignments with short internal branches (0.001-0.020 per site). Each method was evaluated on 3,000 quartets. Statistical comparisons follow Fig. S6.

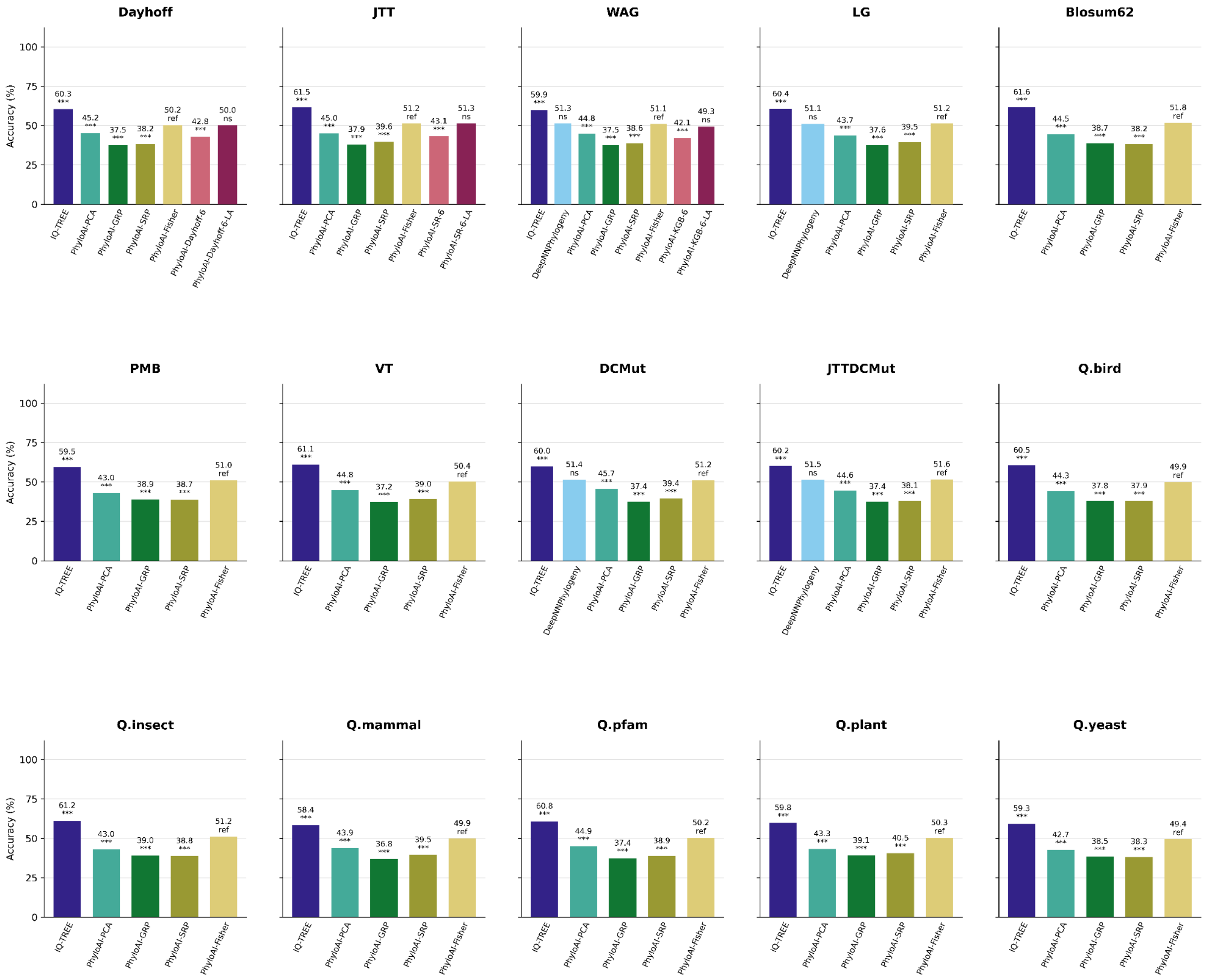


Fig. S10 Quartet topology prediction accuracy across 15 amino-acid substitution models for 1,000 amino acid simulated alignments with short internal branches (0.001-0.020 per site). Each method was evaluated on 3,000 quartets. Statistical comparisons follow Fig. S6.

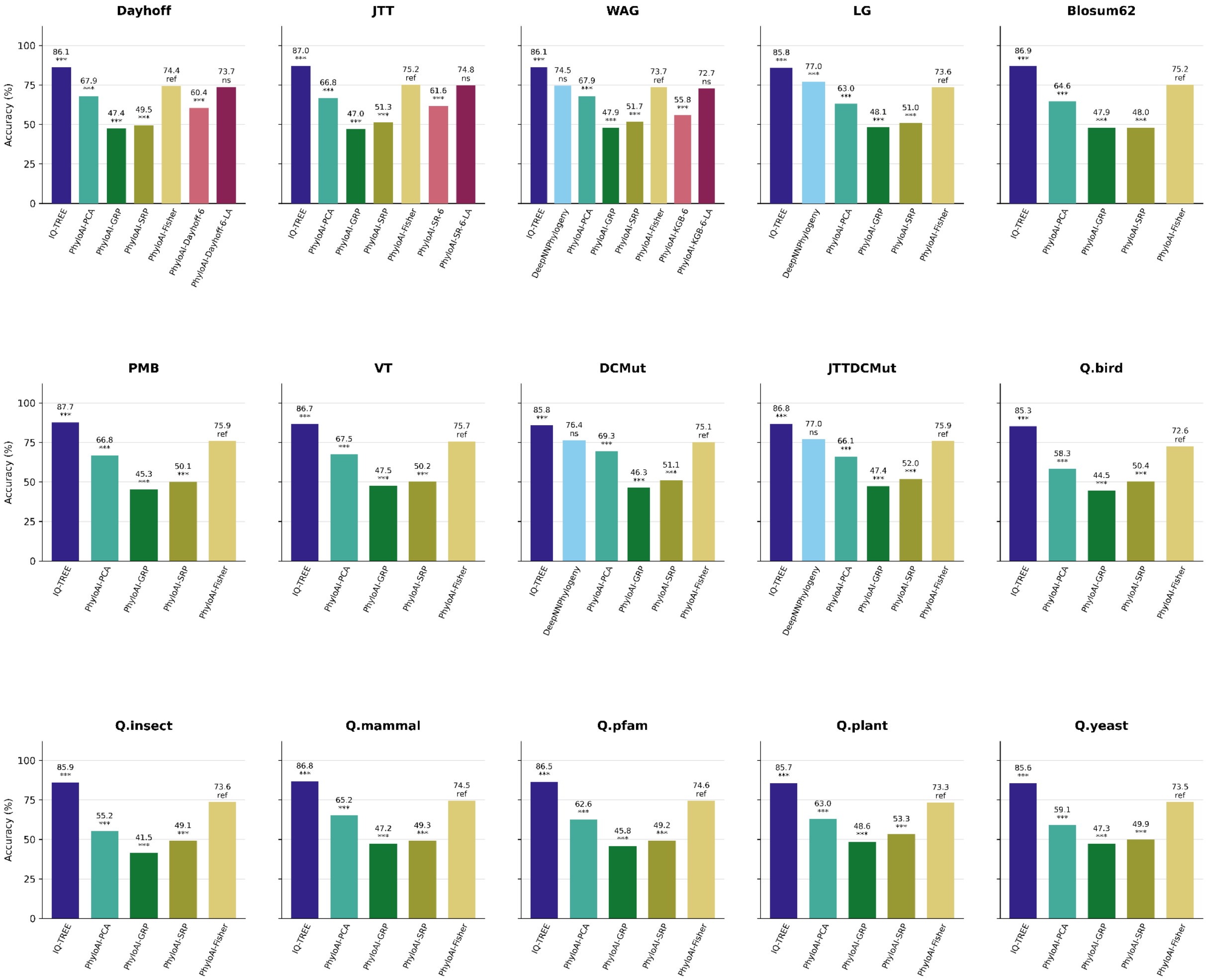


**Fig. S11** Quartet topology prediction accuracy across 15 amino-acid substitution models for 10,000 amino acid simulated alignments with short internal branches (0.001-0.020 per site). Each method was evaluated on 3,000 quartets. Statistical comparisons follow Fig. S6.

### Supplementary Results for BetaInfer analyses

**Table S8.** Normalized Robinson-Foulds distances between reference and BetaInfer topologies using comparable taxon sampling (20- or 15-taxon datasets) Within each table column, reconstructed and reference trees contain the same taxa. Lower values indicate higher topological agreement; nRF=0.000 denotes an identical topology. Selected taxa denote the initial BetaInfer input set; retained taxa denote the taxa in the final BetaInfer–ASTRAL tree used for nRF calculations.

| Method | Frogs 15 selected species; 11-retained | Vertebrates 15 selected species; 15-retained | Algae 15 selected species; 15-retained | Algae 20 selected species; 10-retained |
| --- | --- | --- | --- | --- |
| BetaInfer + ASTRAL | 0.250 | 0.333 | 0.167 | 0.857 |
| FastTree2; concatenated | 0.000 | 0.000 | 0.000 | 0.000 |
| IQ-TREE ModelFinder (concatenated) | 0.125 | 0.000 | 0.000 | 0.000 |
| IQ-TREE (gene trees) + ASTRAL | 0.000 | 0.167 | 0.083 | 0.000 |
| Phyloformer + FastME (concatenated) | 0.250 | 0.833 | 0.167 | 0.143 |
| PhyloAI + ASTRAL (concatenated) | 0.000 | 0.167 | 0.167 | 0.000 |
| PhyloAI + QFM-FI (concatenated) | 0.000 | 0.167 | 0.167 | 0.000 |
| PhyloAI + ASTRAQ (concatenated) | 0.000 | 0.167 | 0.167 | 0.000 |

| | | | | |
|---|---|---|---|---|
| PhyloAI + ASTRAQw (concatenated) | 0.000 | 0.167 | 0.167 | 0.000 |
| PhyloAI + ASTRAL (per-gene) | 0.000 | 0.250 | 0.167 | 0.143 |
| PhyloAI + QFM-FI (per-gene) | 0.000 | 0.333 | 0.167 | 0.143 |
| PhyloAI + ASTRAQ (per-gene) | 0.000 | 0.333 | 0.167 | 0.143 |
| PhyloAI + ASTRAQw (per-gene) | 0.000 | 0.333 | 0.167 | 0.143 |

#### Supplementary Results on Empirical datasets

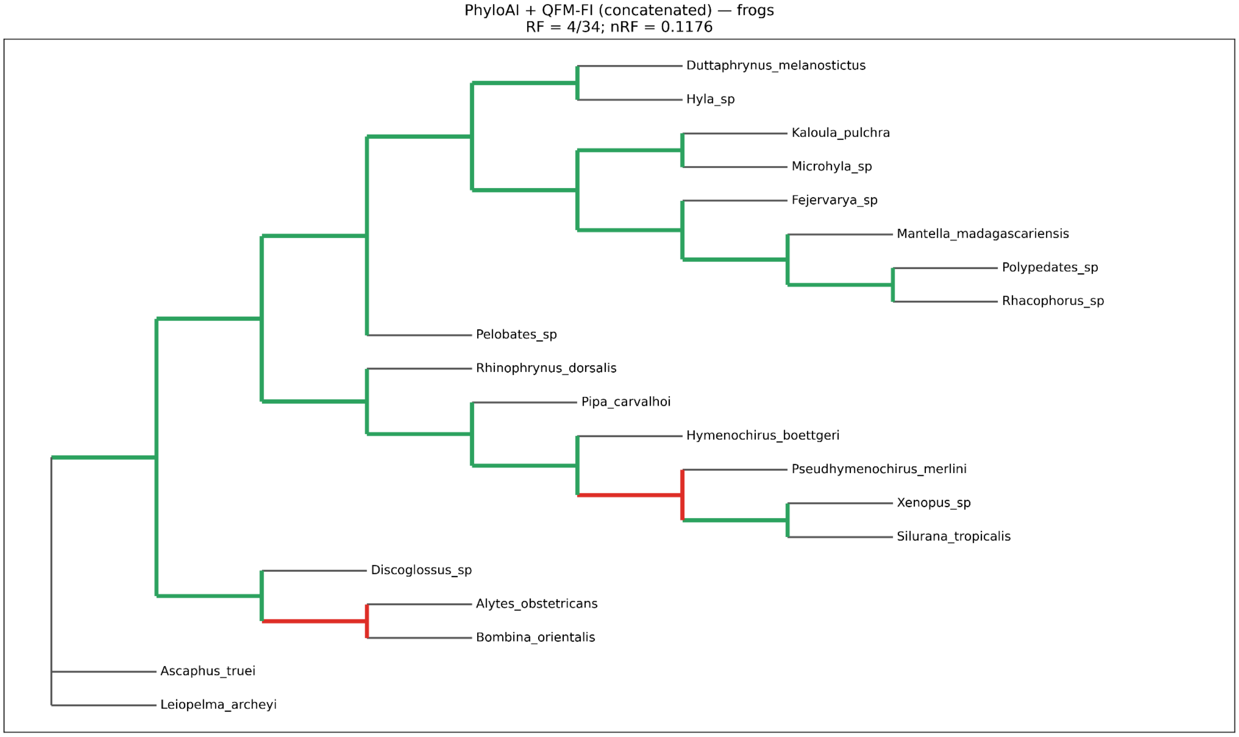


**Fig. S12.** Frog tree inferred with PhyloAI+QFM-FI on a concatenated dataset.

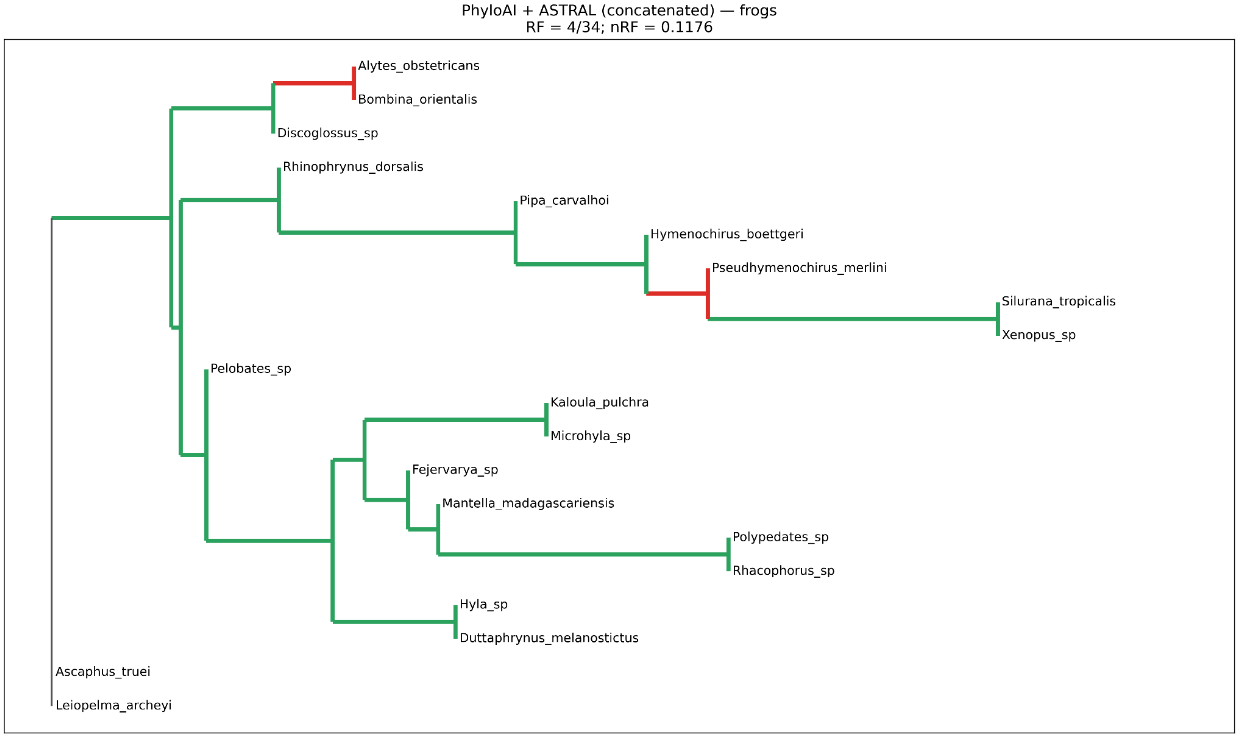


**Fig. S13.** Frog tree inferred with PhyloAI+ASTRAL on a concatenated dataset.

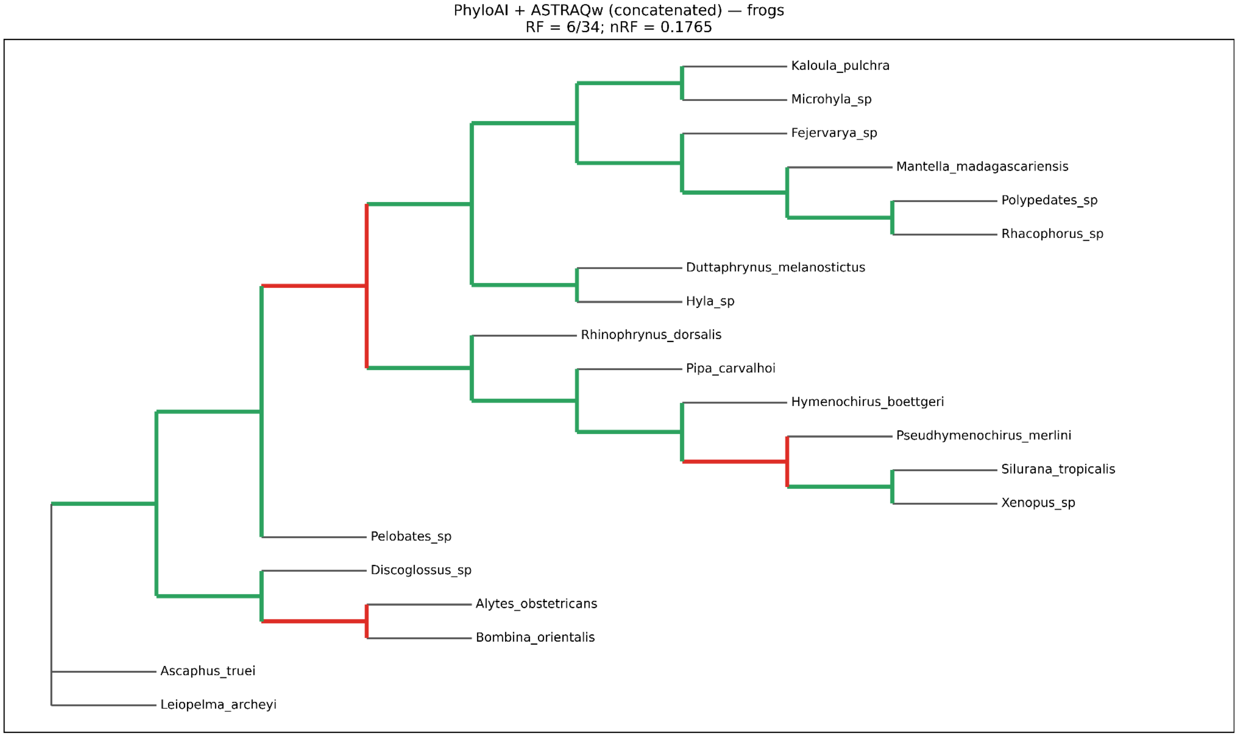


**Fig. S14.** Frog tree inferred with PhyloAI+ASTRAQw on a concatenated dataset.

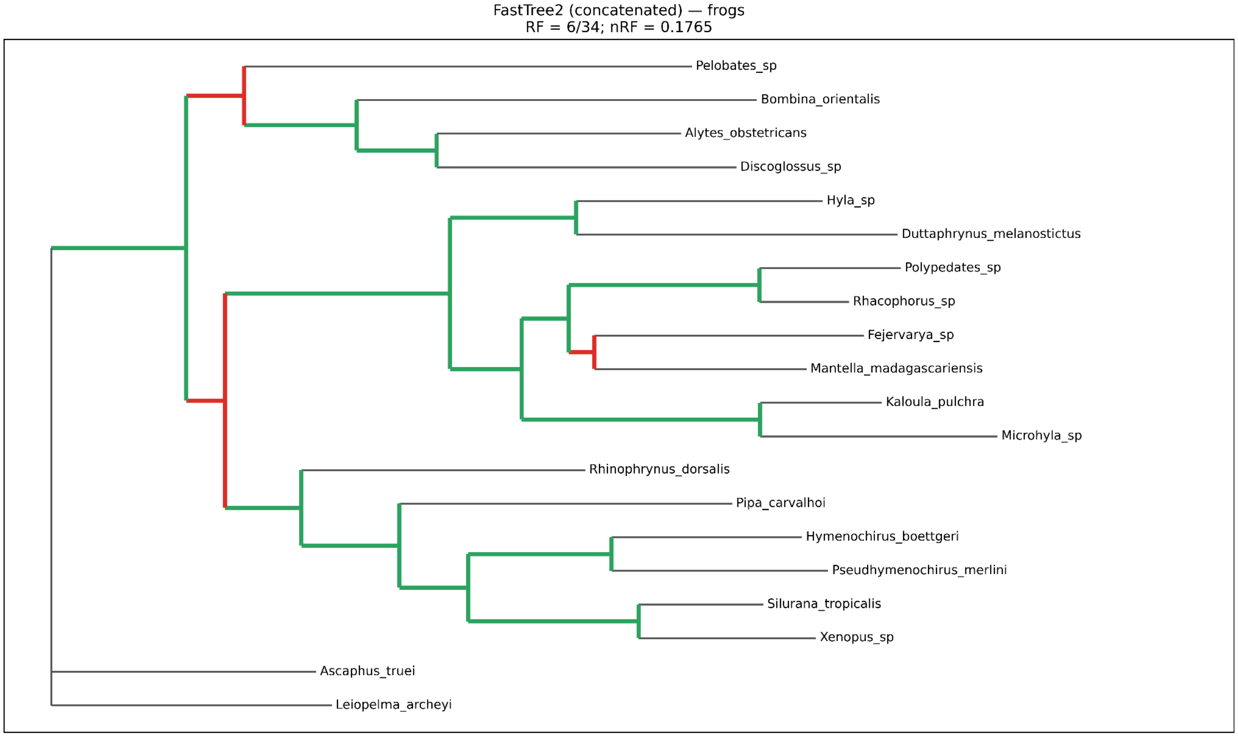


**Fig. S15.** Frog tree inferred with FastTree2 on a concatenated dataset.

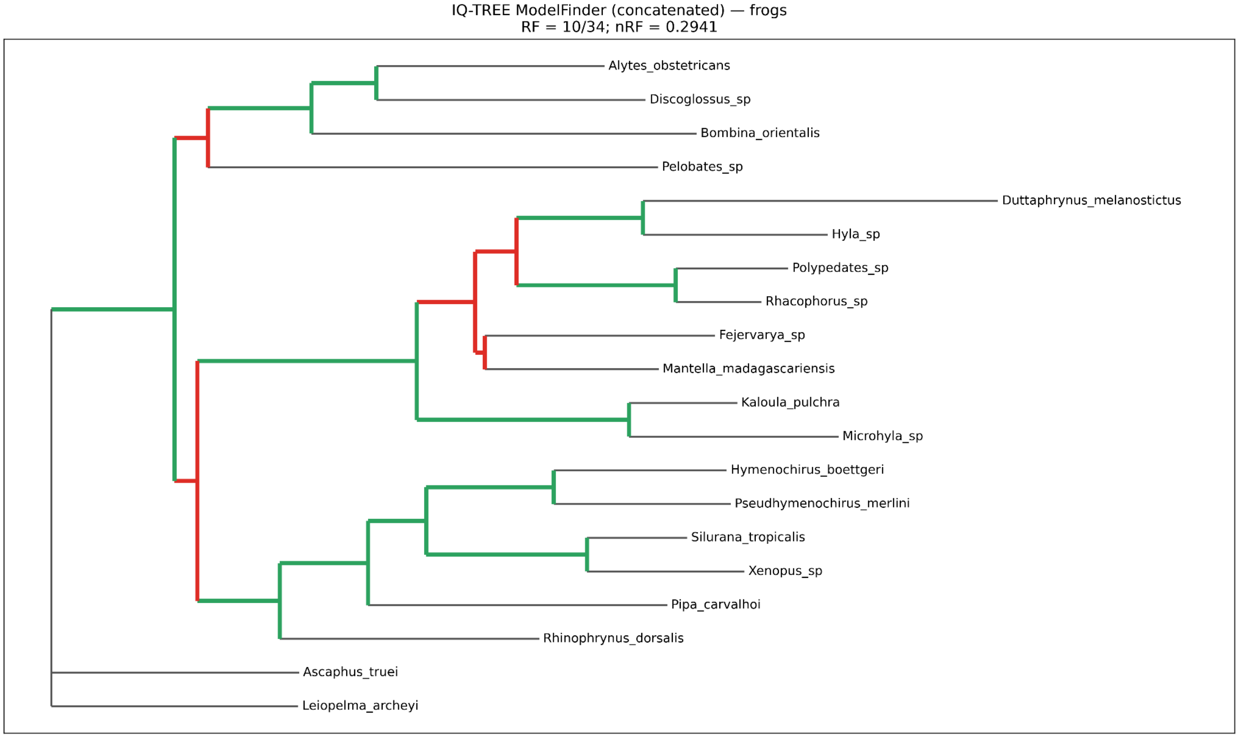

**Fig. S16.** Frog tree inferred with IQ-TREE on a concatenated dataset.

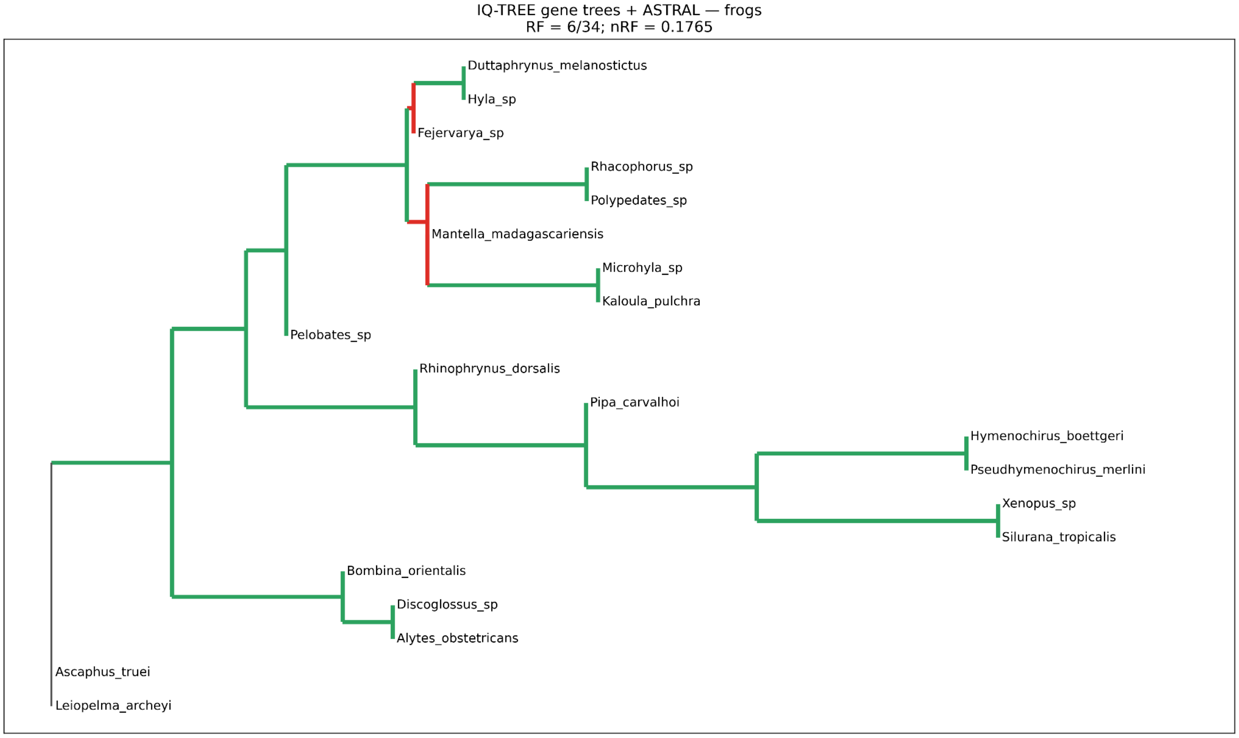


**Fig. S17.** Frog tree inferred with IQ-TREE-ASTRAL using a per-locus analysis approach.

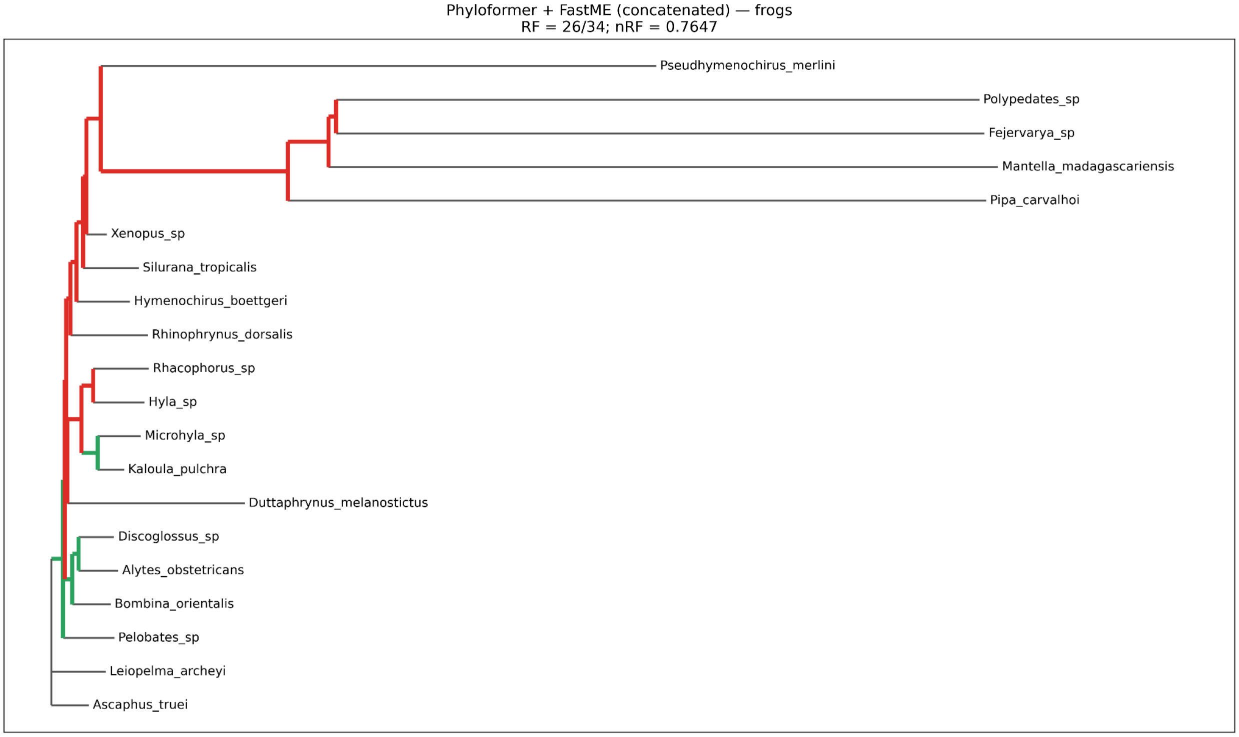


**Fig. S18.** Frog tree inferred with Phyloformer+FastME on a concatenated dataset.

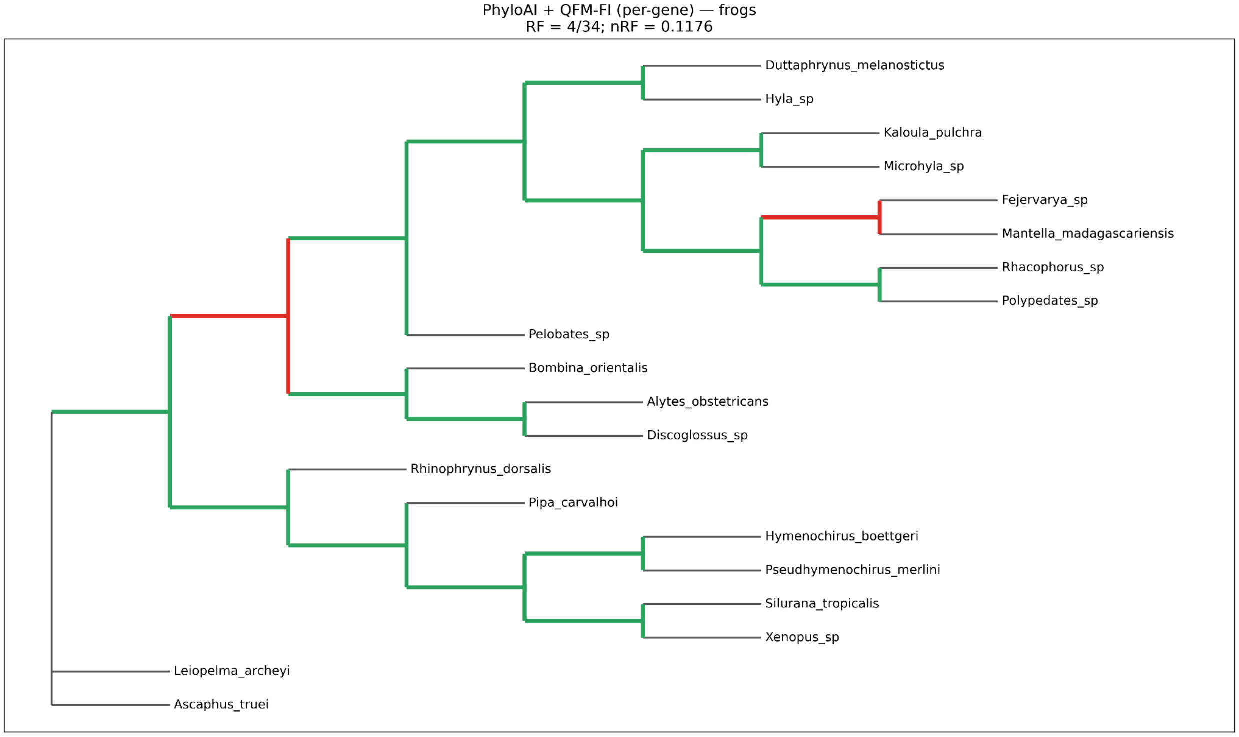


**Fig. S19.** Frog tree inferred with PhyloAI+QFM-FI using a per-locus analysis approach.

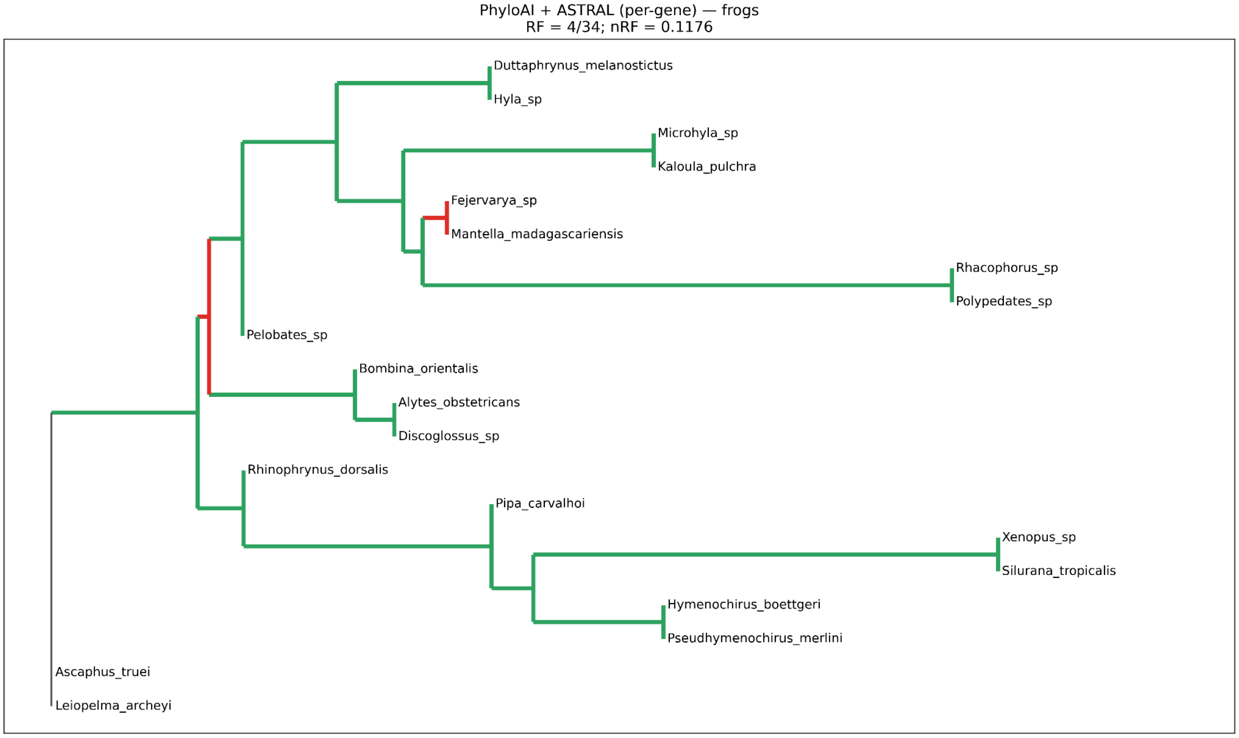

**Fig. S20.** Frog tree inferred with PhyloAI+ASTRAL using a per-locus analysis approach.

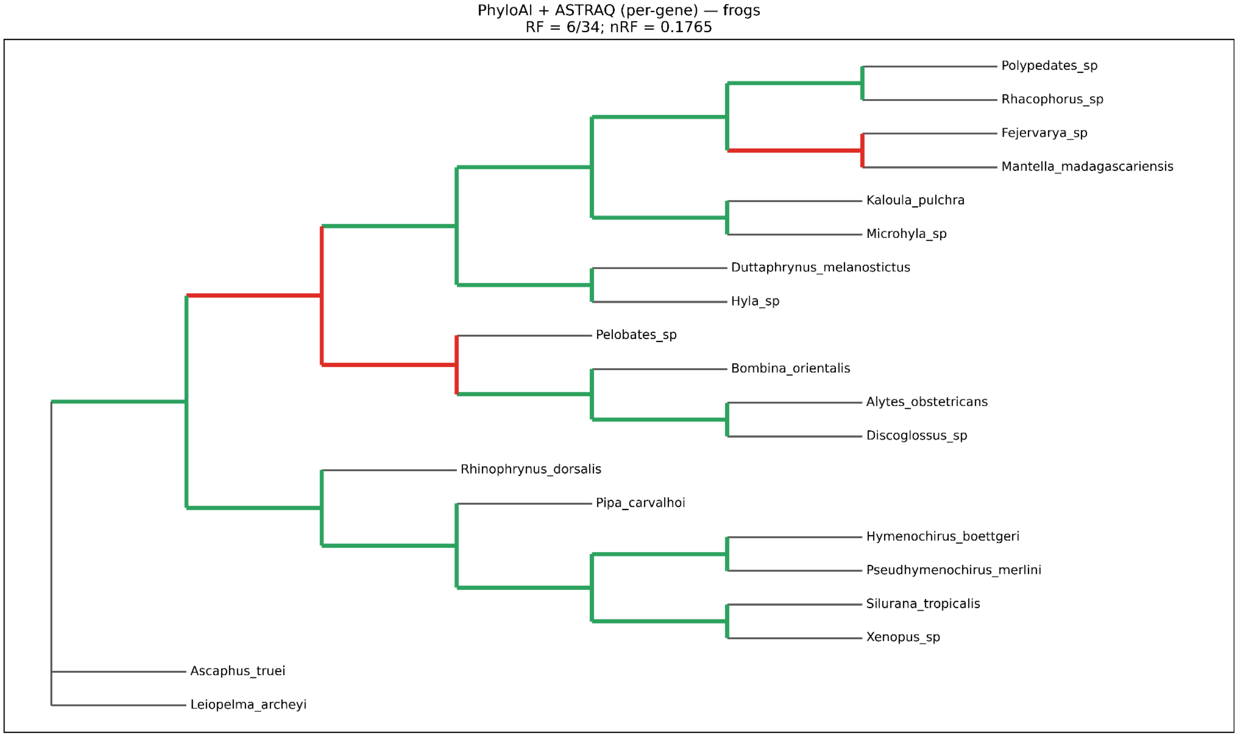


**Fig. S21.** Frog tree inferred with PhyloAI+ASTRAQ using a per-locus analysis approach.

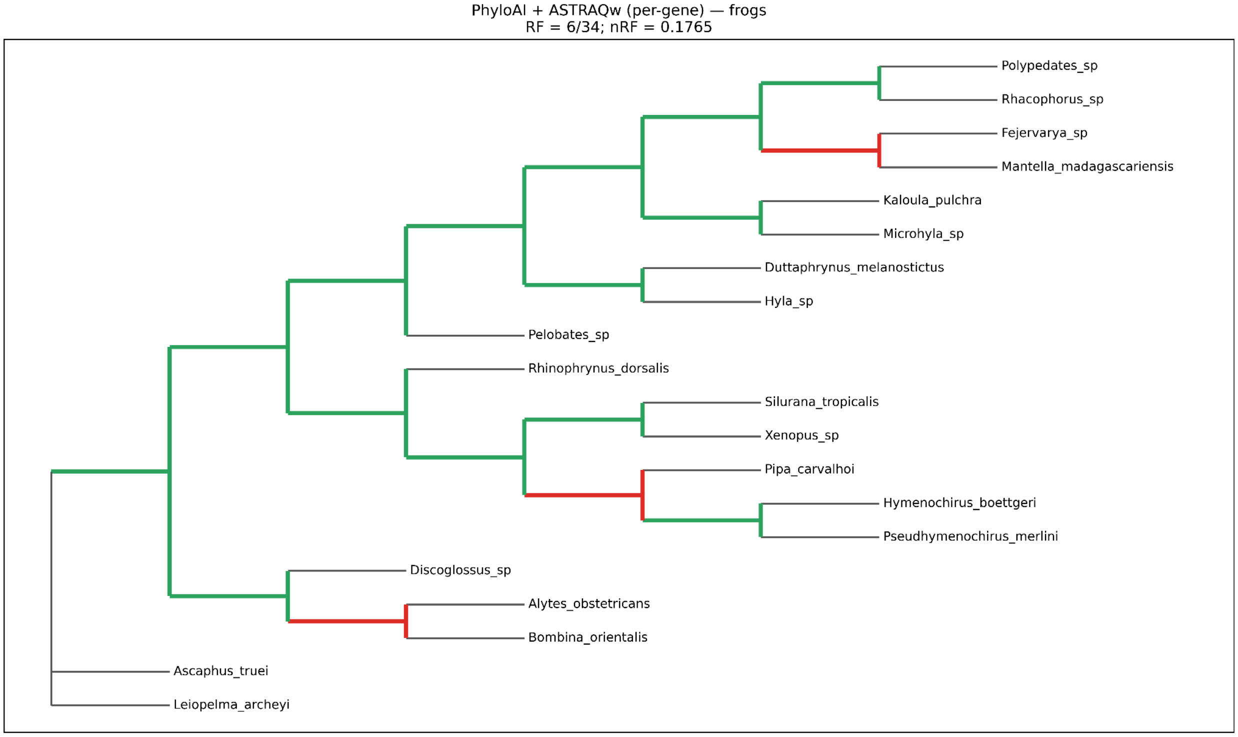



**Fig. S22.** Frog tree inferred with PhyloAI+ASTRAQw using a per-locus analysis approach.

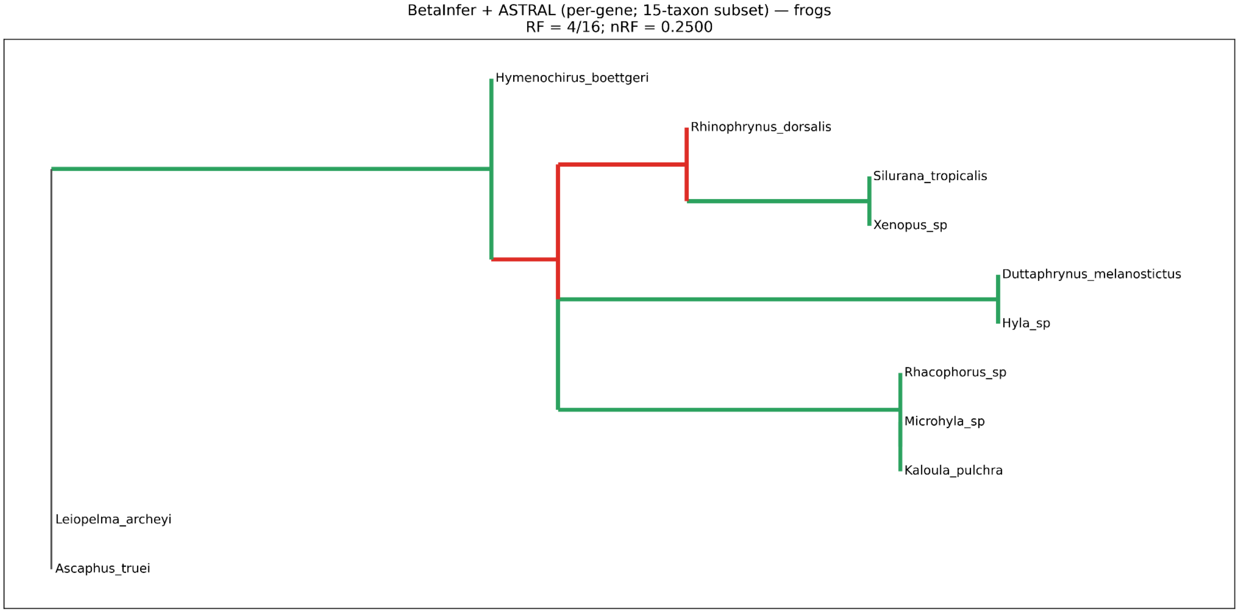



**Fig. S23.** Frog tree inferred with BetaInfer+ASTRAL (15-taxa subset; 11-taxa retained) using a per-locus analysis approach.

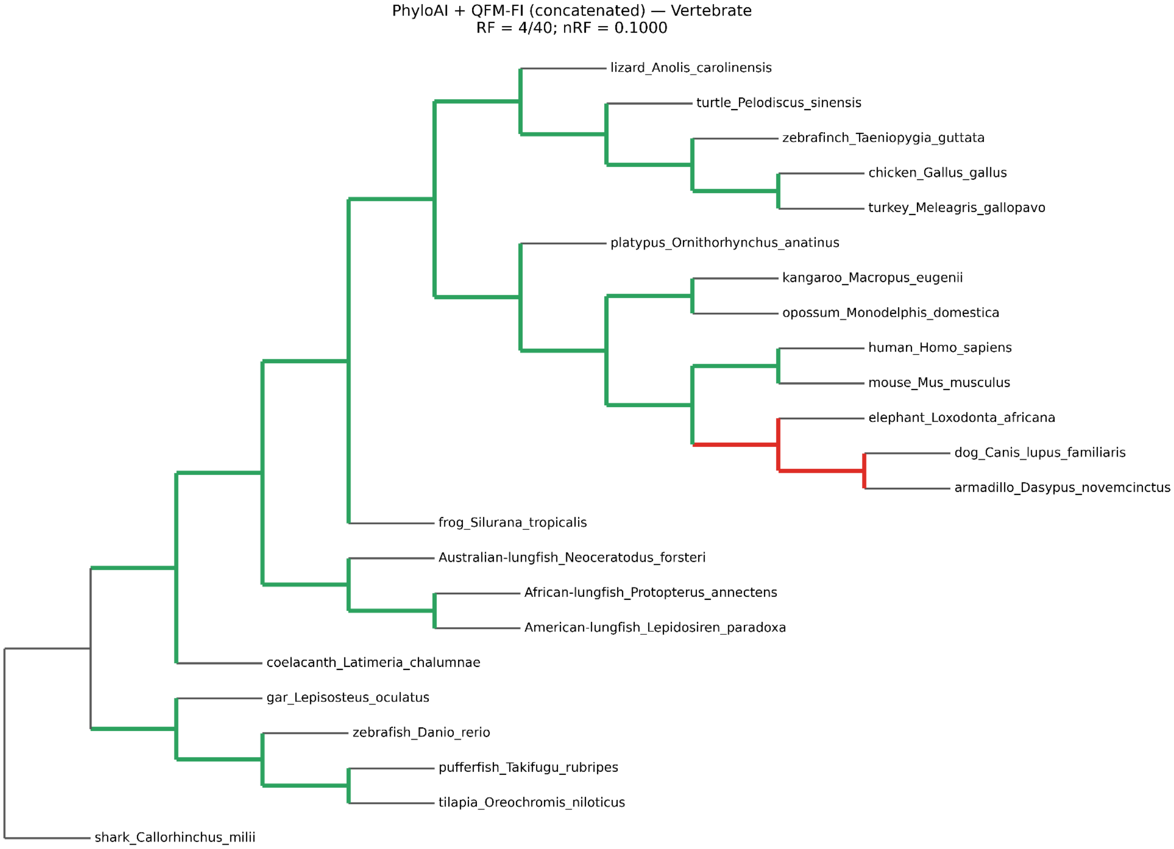


**Fig. S24.** Vertebrate tree inferred with PhyloAI+QFM-FI on a concatenated dataset.

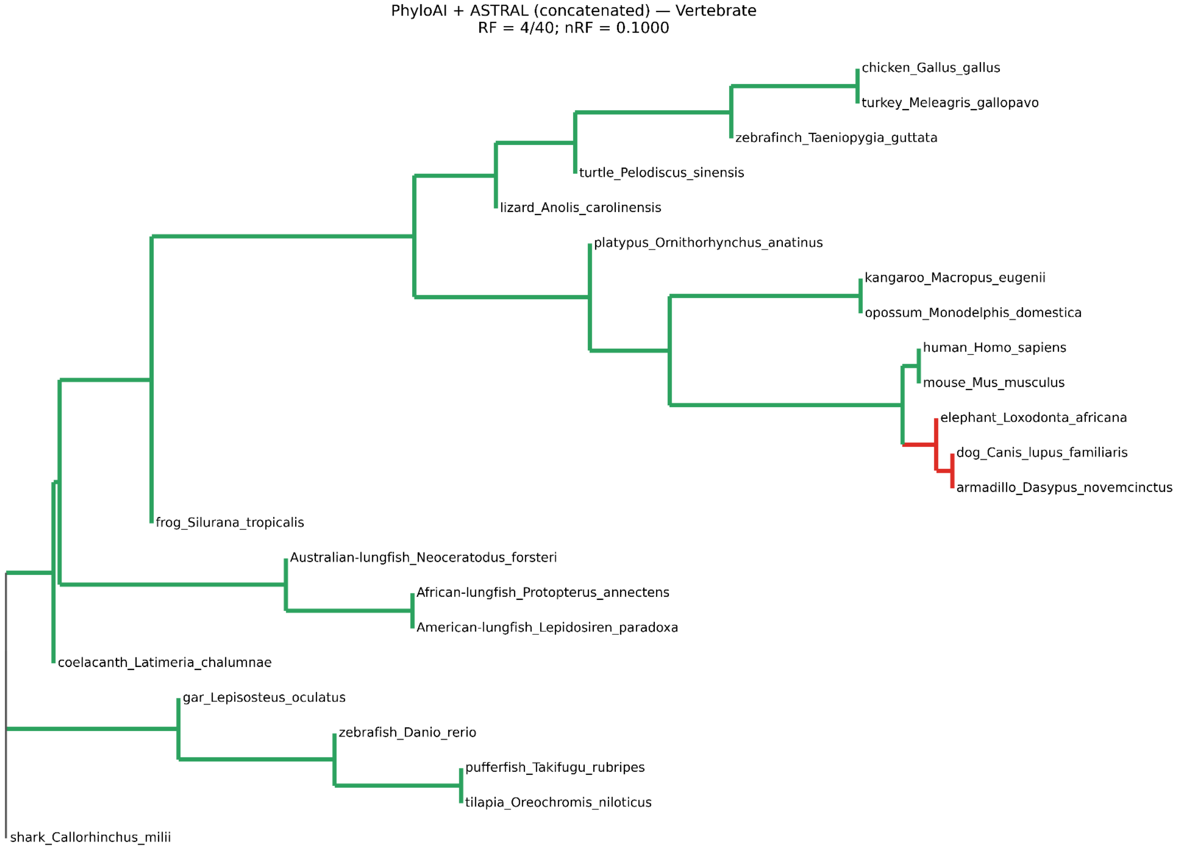


**Fig. S25.** Vertebrate tree inferred with PhyloAI+ASTRAL on a concatenated dataset.

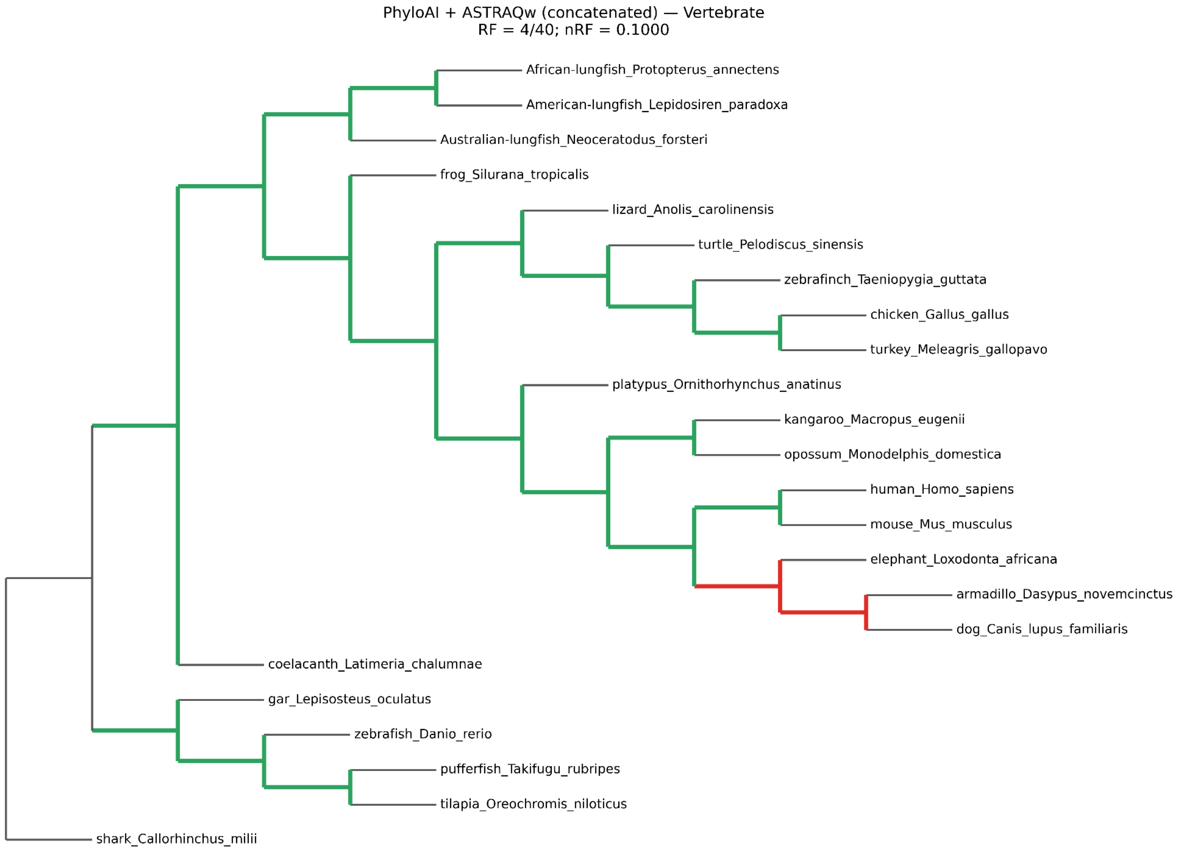


**Fig. S26.** Vertebrate tree inferred with PhyloAI+ASTRAQw on a concatenated dataset.

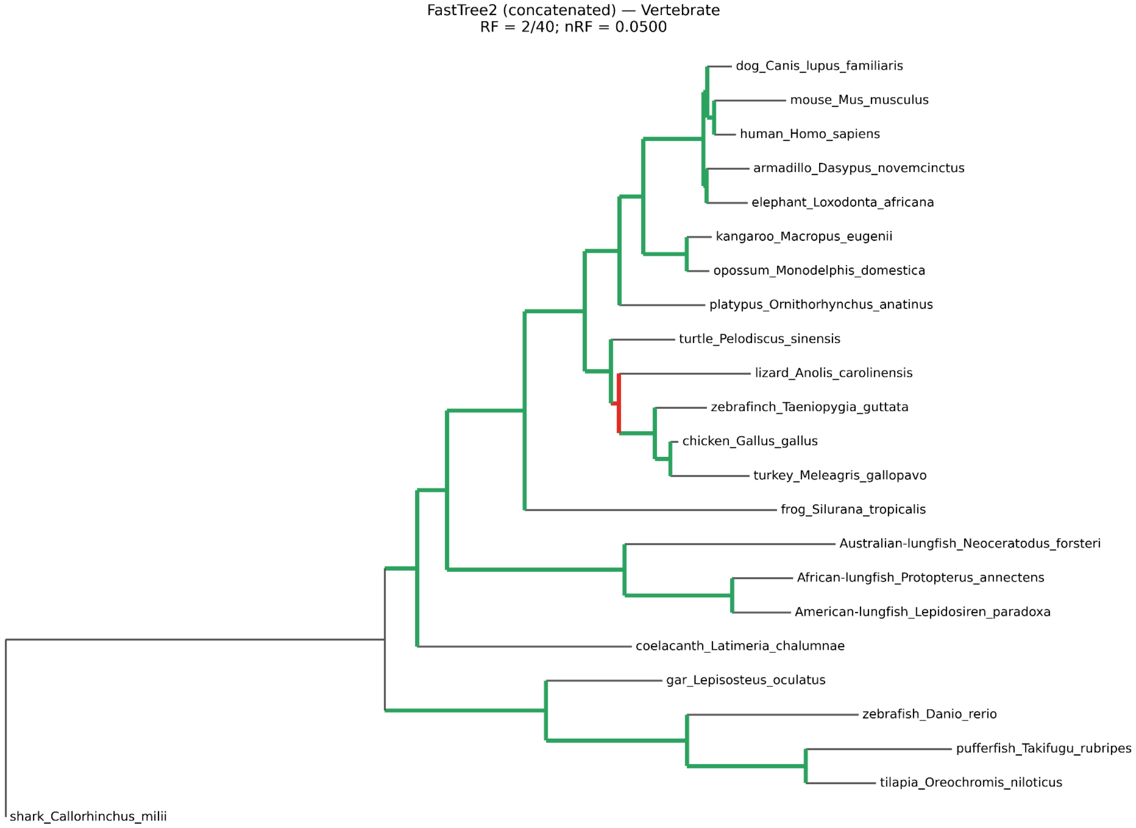


**Fig. S27.** Vertebrate tree inferred with FastTree2 on a concatenated dataset.

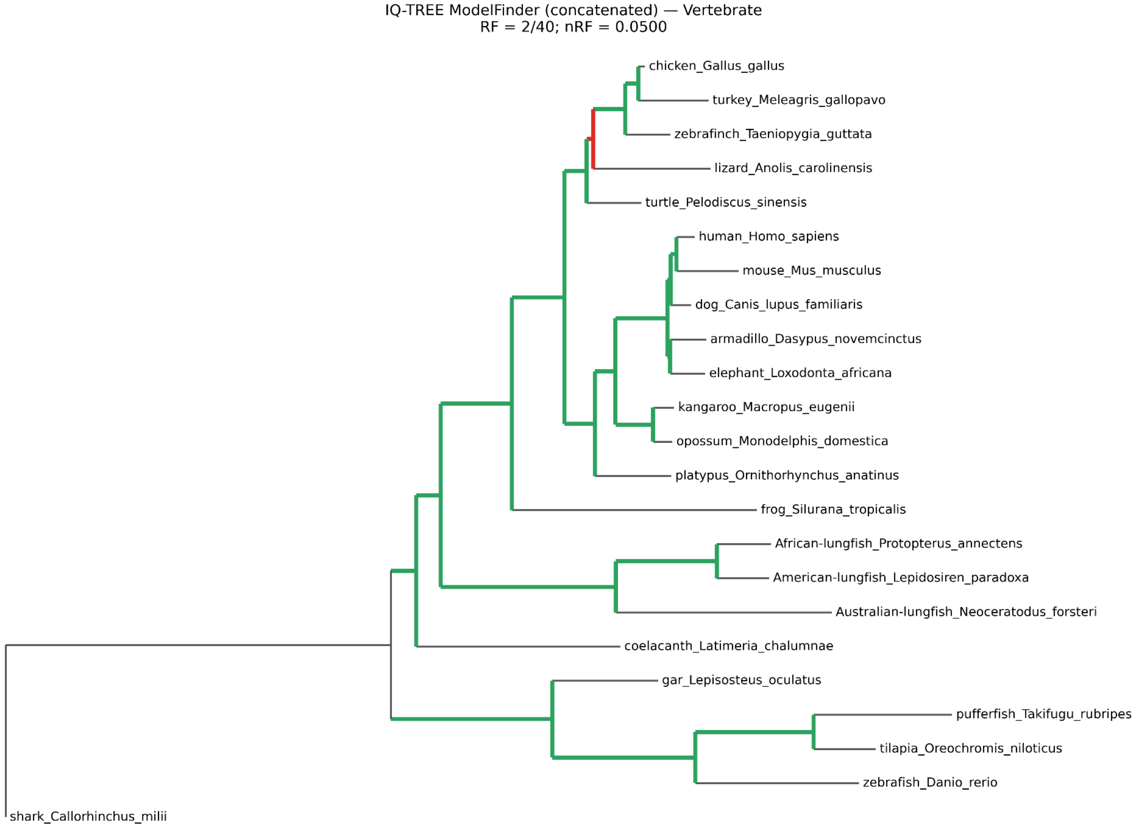


**Fig. S28.** Vertebrate tree inferred with IQ-TREE on a concatenated dataset.

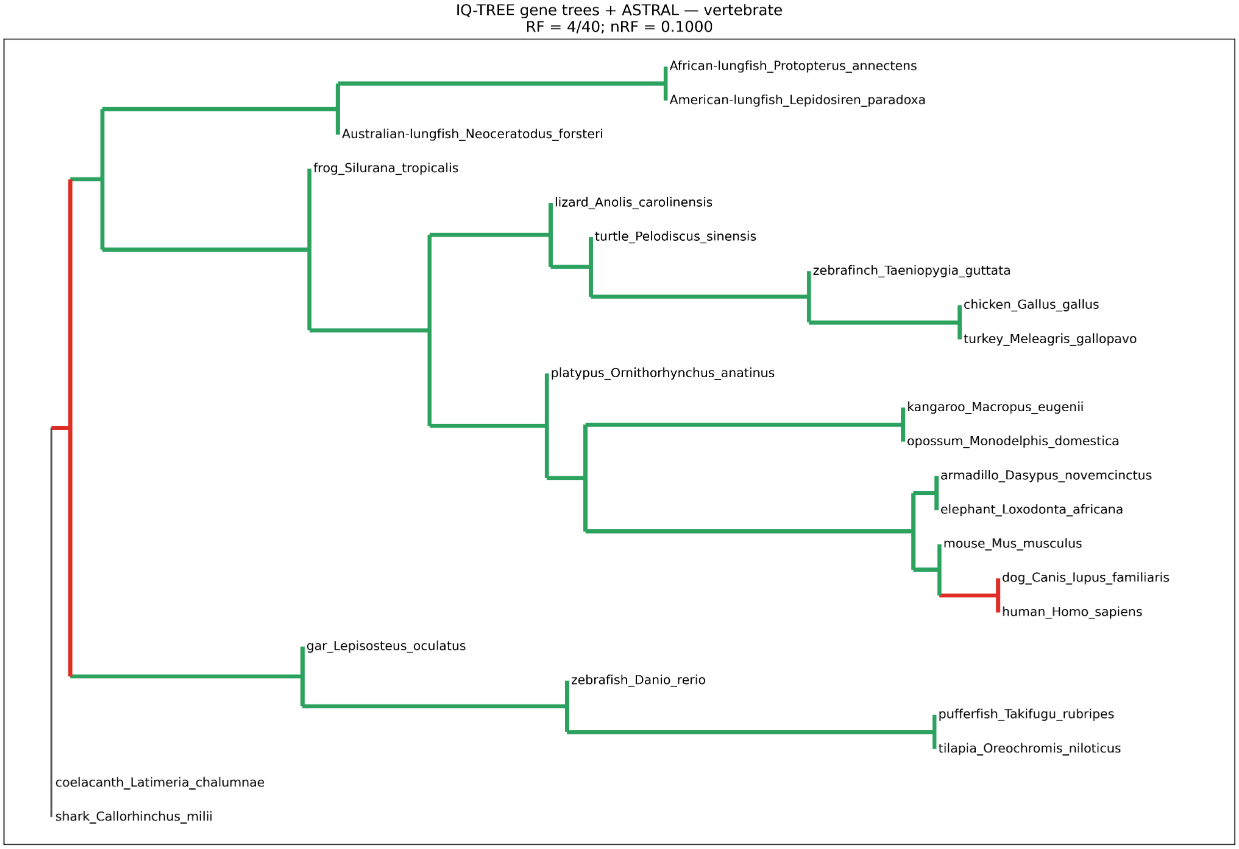


**Fig. S29.** Vertebrate tree inferred with IQ-TREE (gene trees) + ASTRAL on a concatenated dataset.

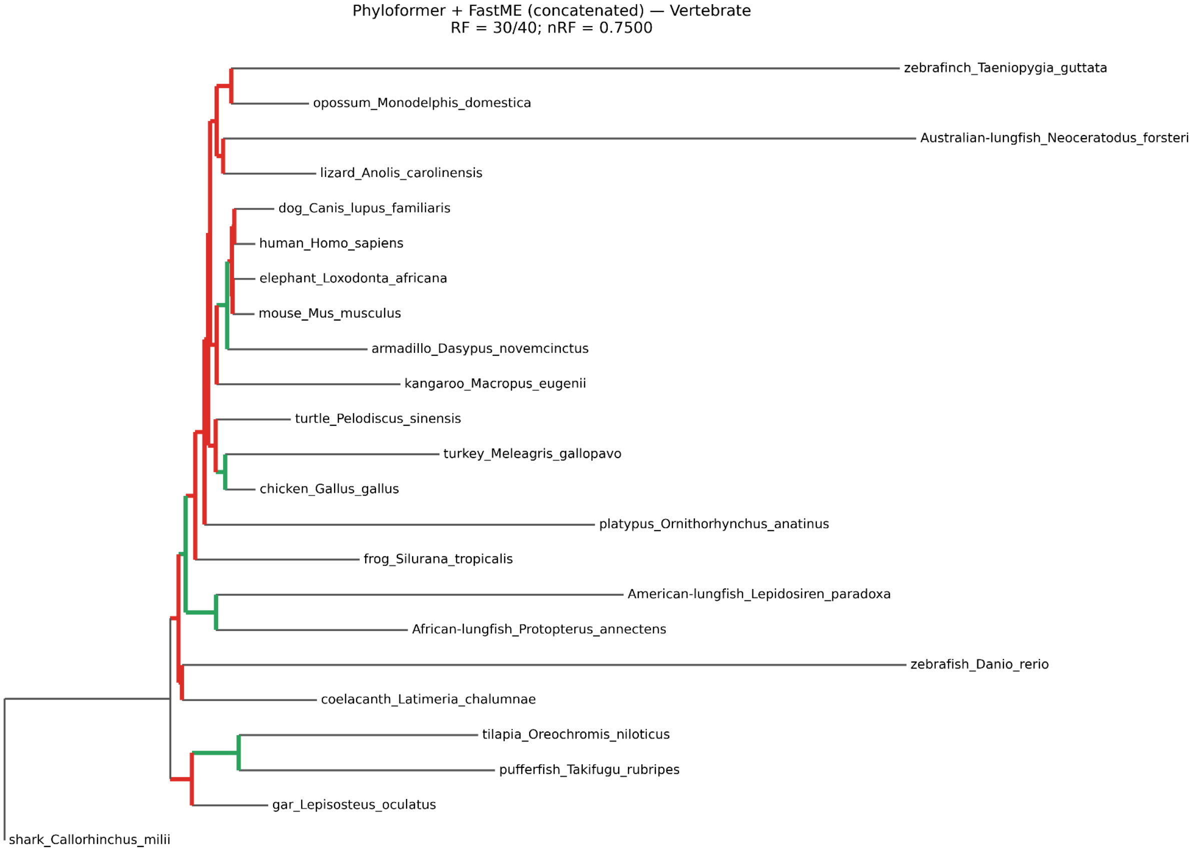


**Fig. S30.** Vertebrate tree inferred with Phyloformer+FastME on a concatenated dataset.

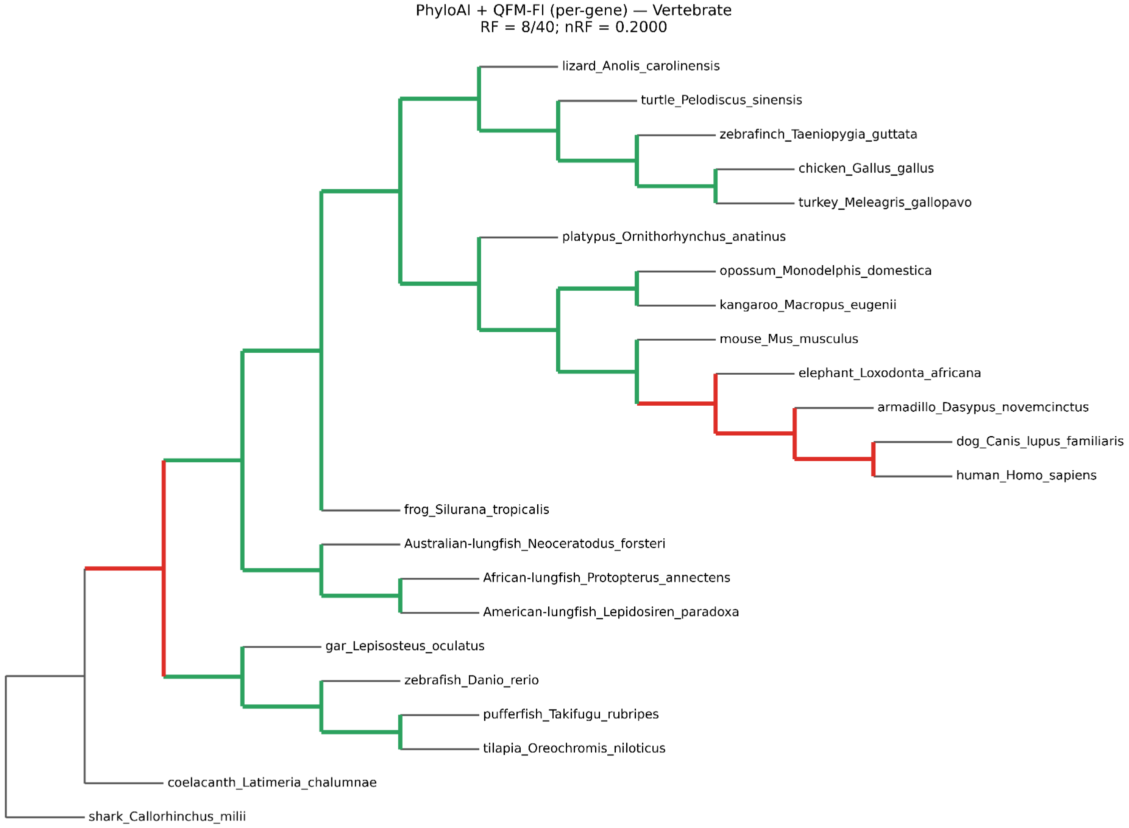


**Fig. S31.** Vertebrate tree inferred with PhyloAI+QFM-FI using a per-locus analysis approach.

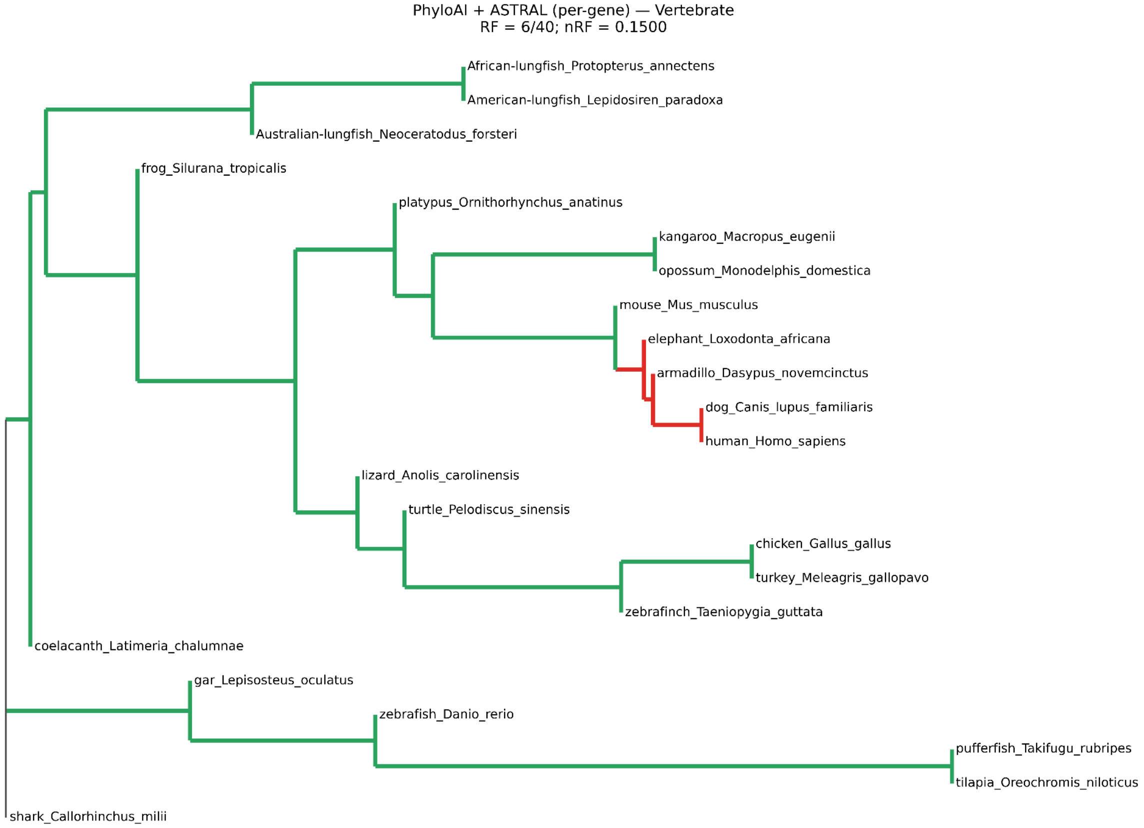


**Fig. S32.** Vertebrate tree inferred with PhyloAI+ASTRAL using a per-locus analysis approach.

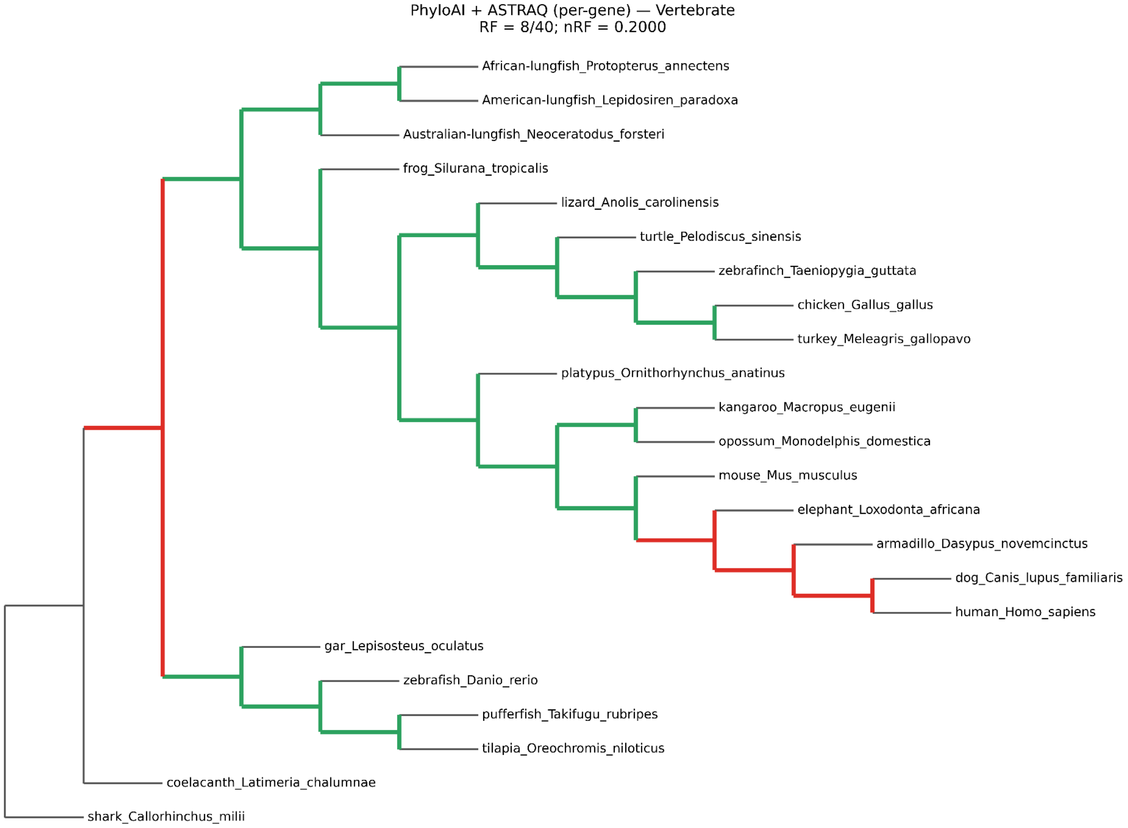



**Fig. S33.** Vertebrate tree inferred with PhyloAI+ASTRAQ using a per-locus analysis approach.

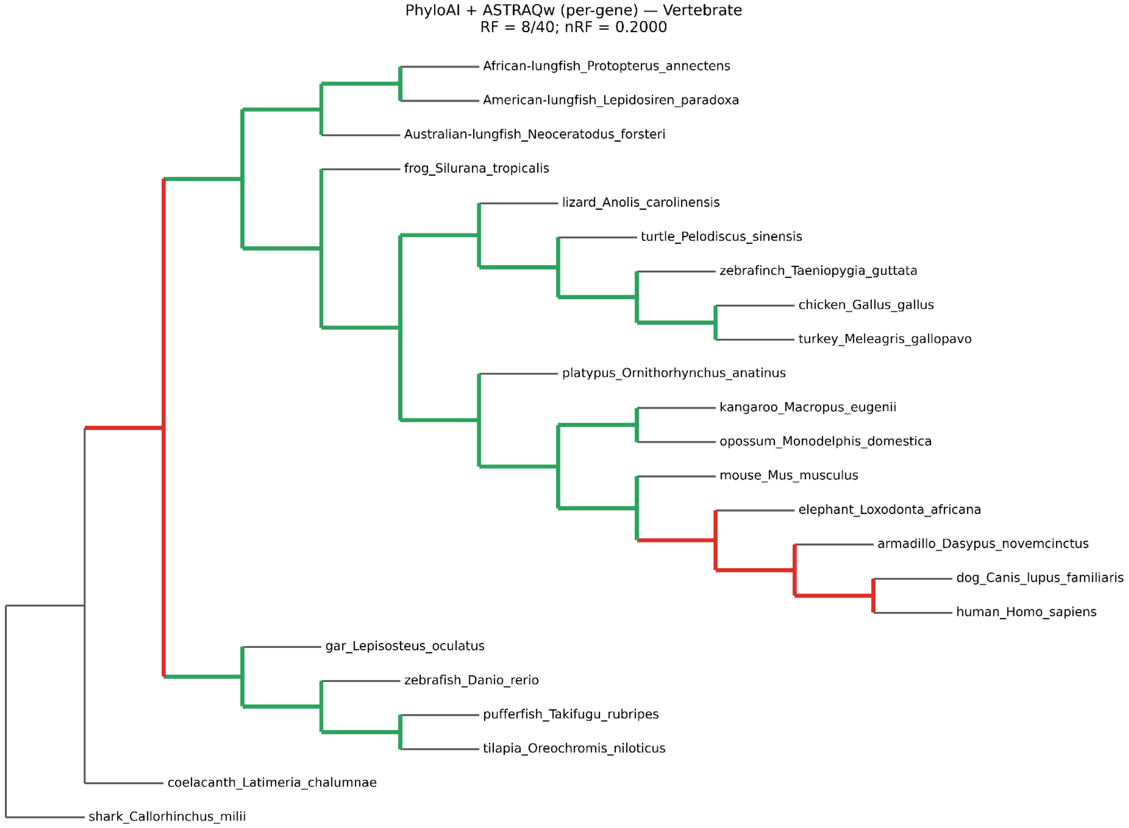



**Fig. S34.** Vertebrate tree inferred with PhyloAI+ASTRAQw using a per-locus analysis approach.

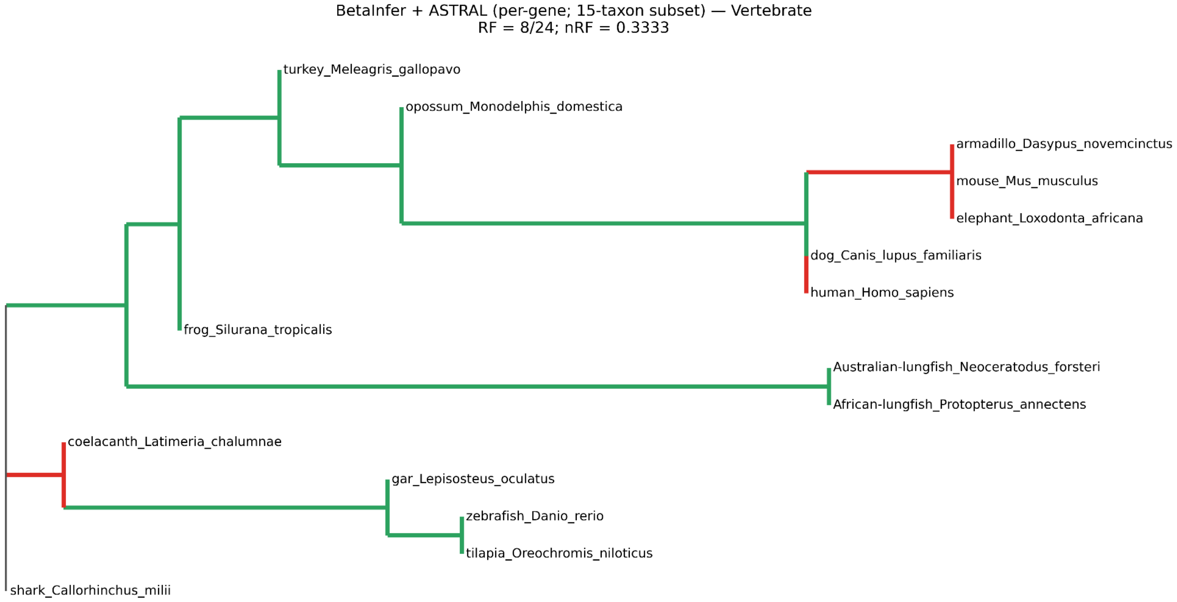

**Fig. S35.** Vertebrate tree inferred with BetaInfer+ASTRAL (reduced 15-taxa dataset) using a per-locus analysis approach.

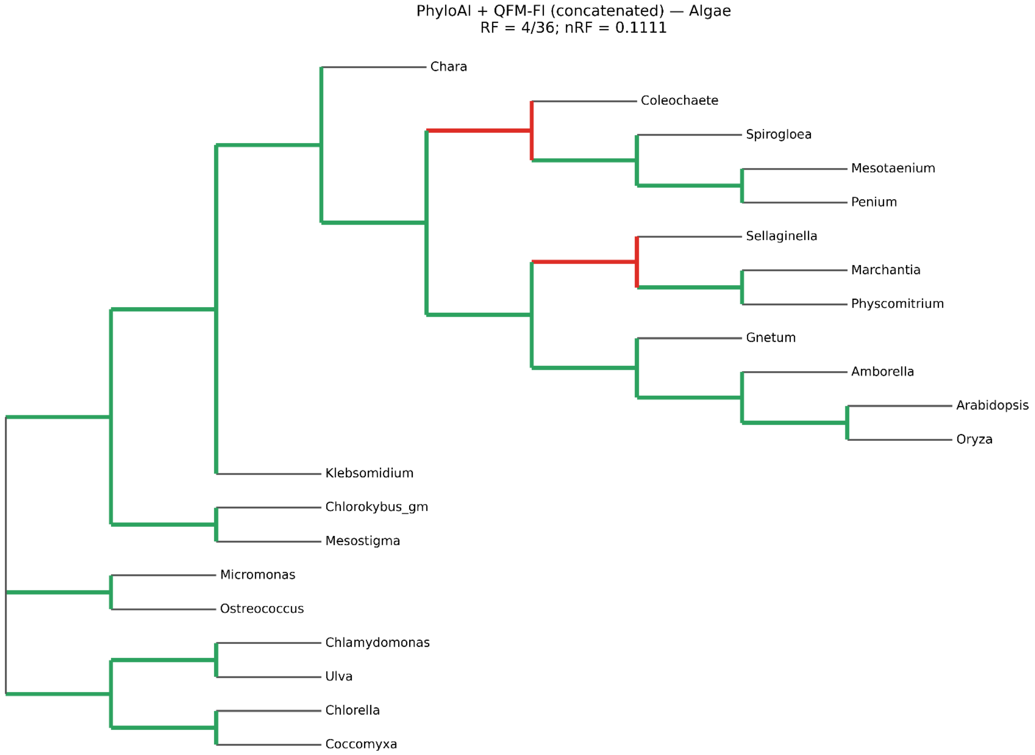


**Fig. S36.** Algae tree inferred with PhyloAI+QFM-FI on a concatenated dataset.

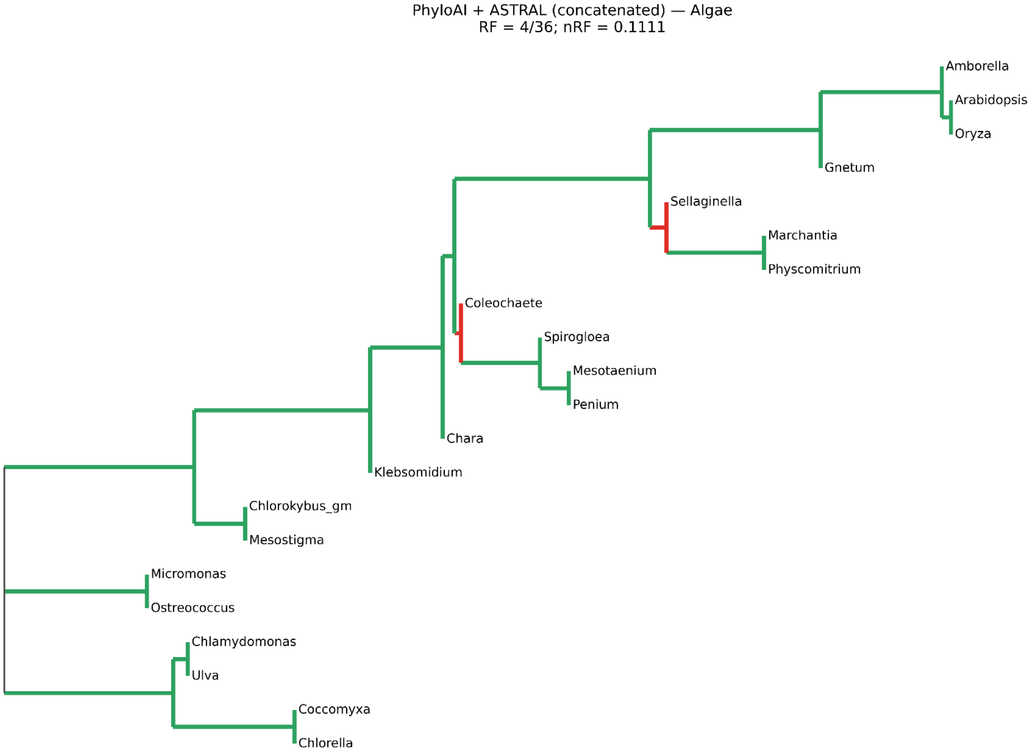


**Fig. S37.** Algae tree inferred with PhyloAI+ASTRAL on a concatenated dataset.

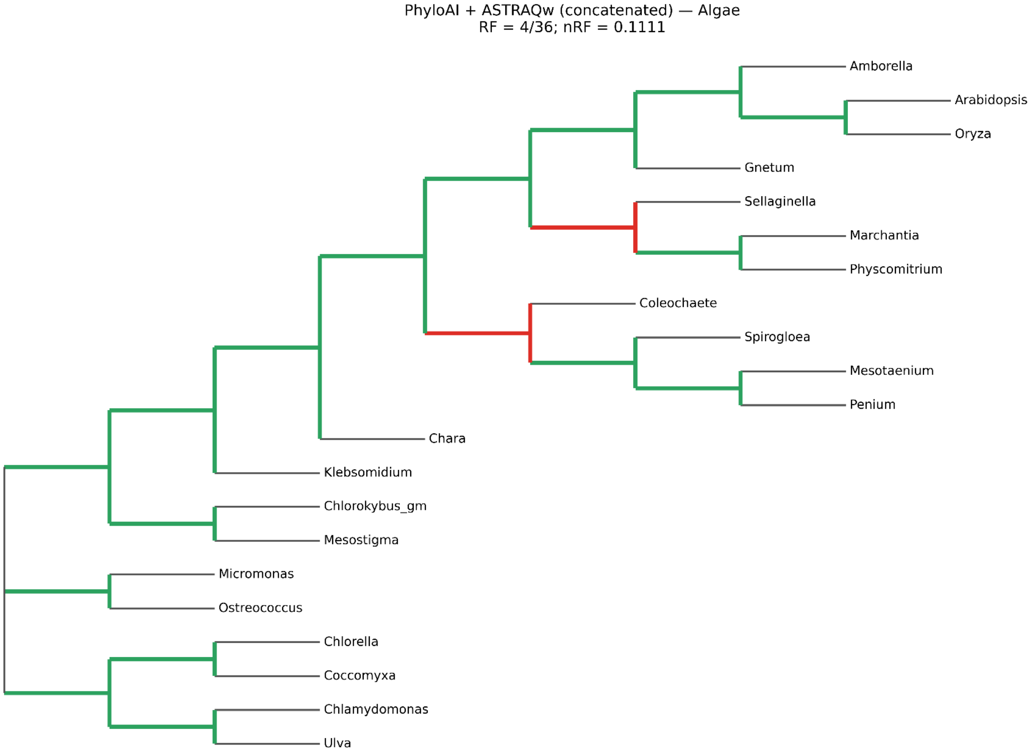



**Fig. S38.** Algae tree inferred with ASTRAQw on a concatenated dataset.

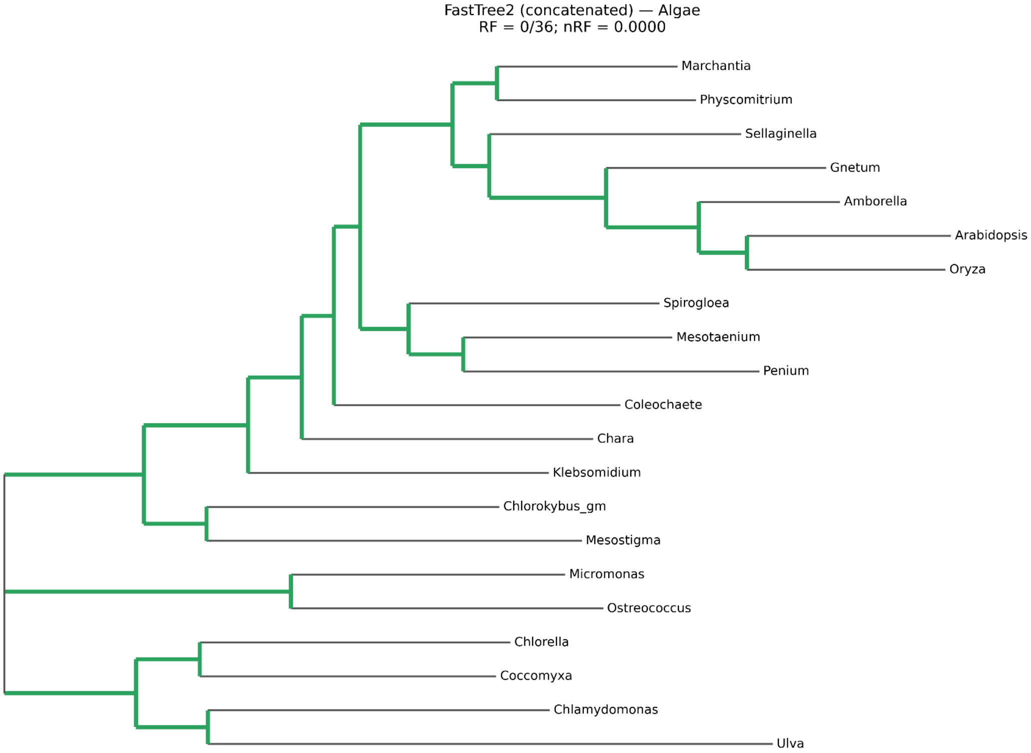

**Fig. S39.** Algae tree inferred with FastTree2 on a concatenated dataset.

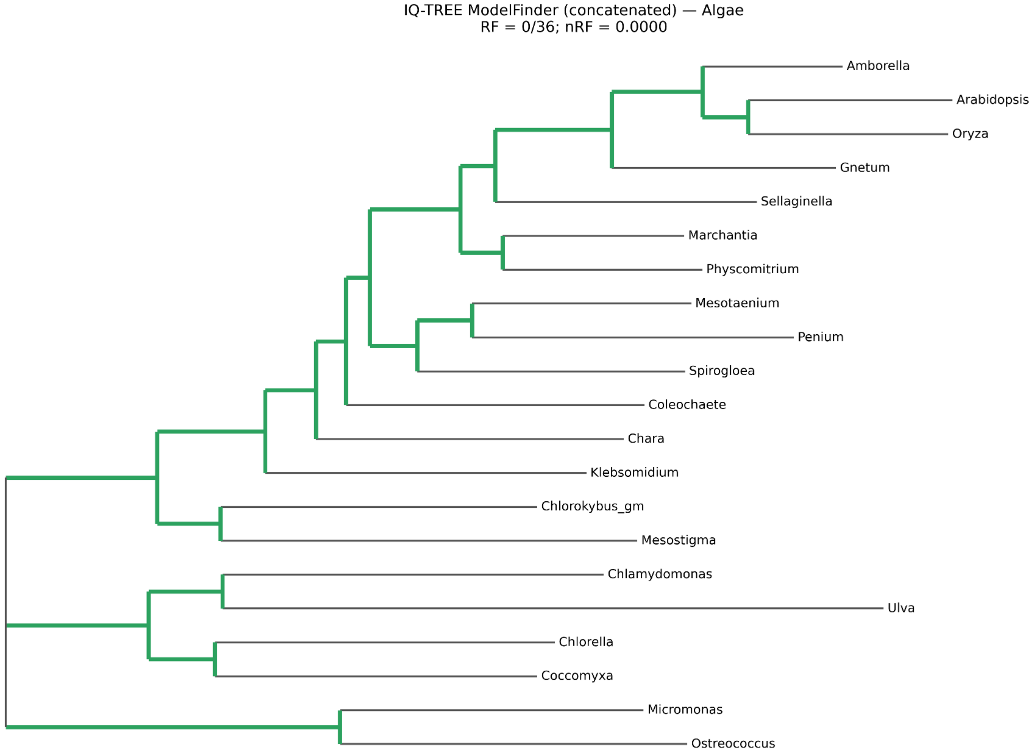


**Fig. S40.** Algae tree inferred with IQ-TREE on a concatenated dataset.

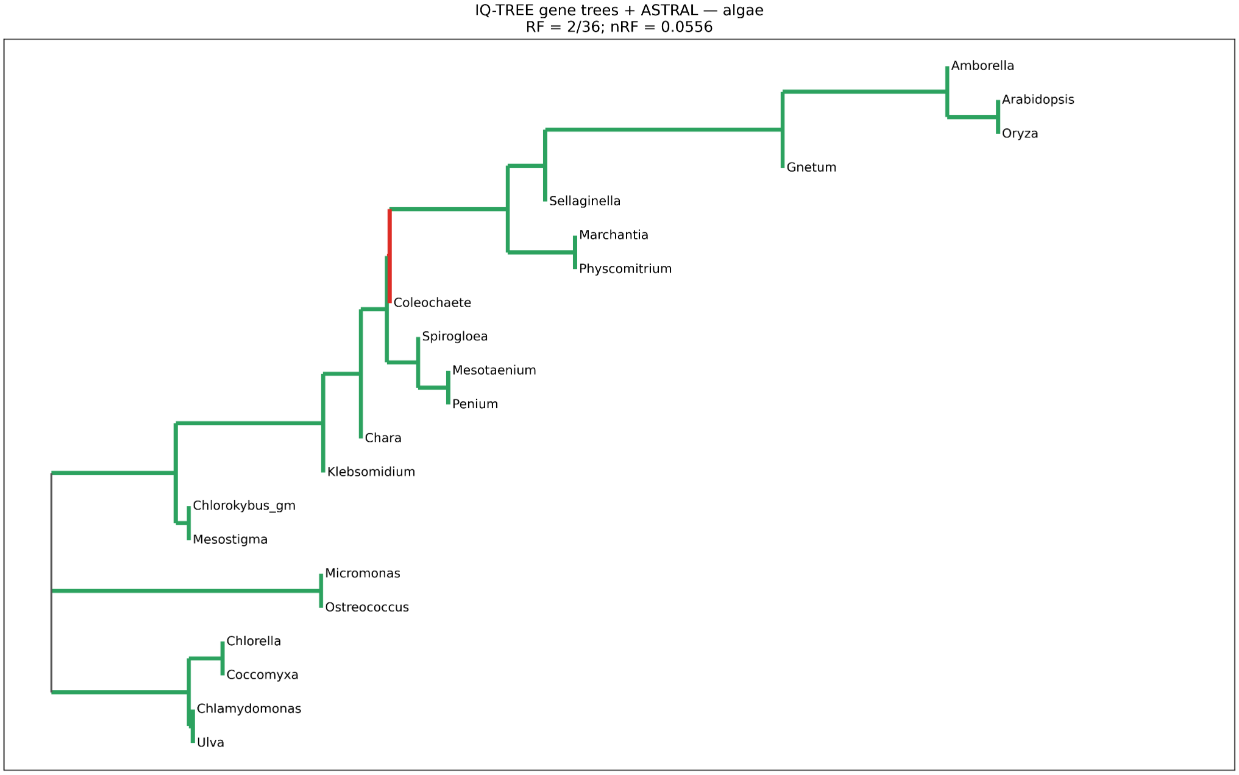


**Fig. S41.** Algae tree inferred with IQ-TREE (gene trees) +ASTRAL.

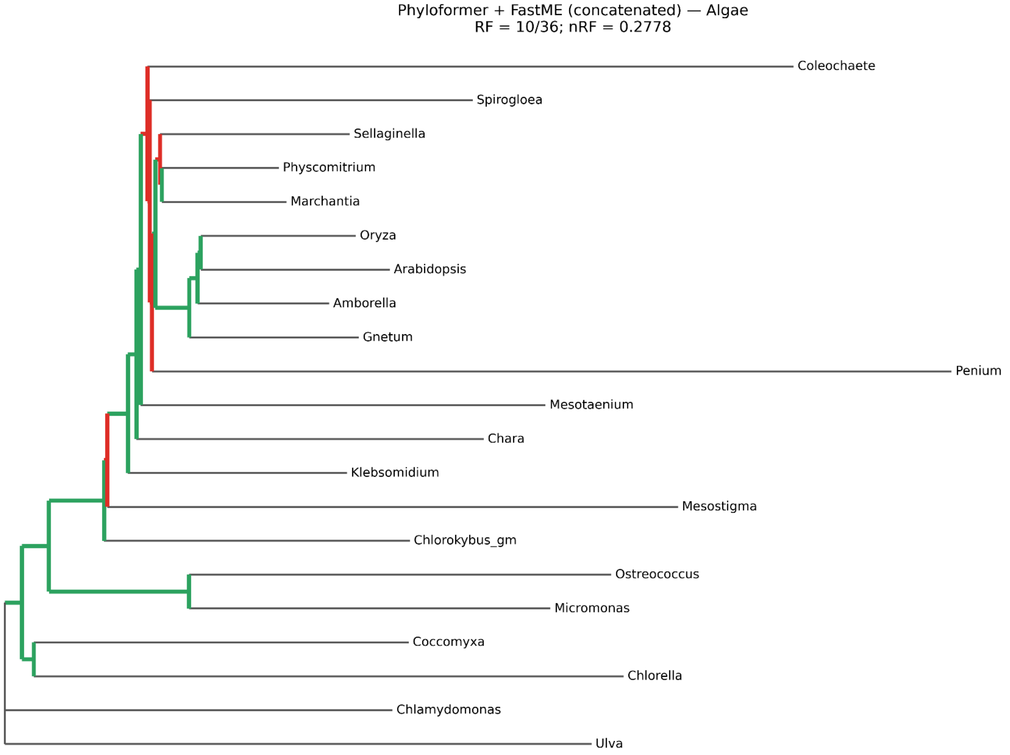

**Fig. S42.** Algae tree inferred with Phyloformer+FastME on a concatenated dataset.

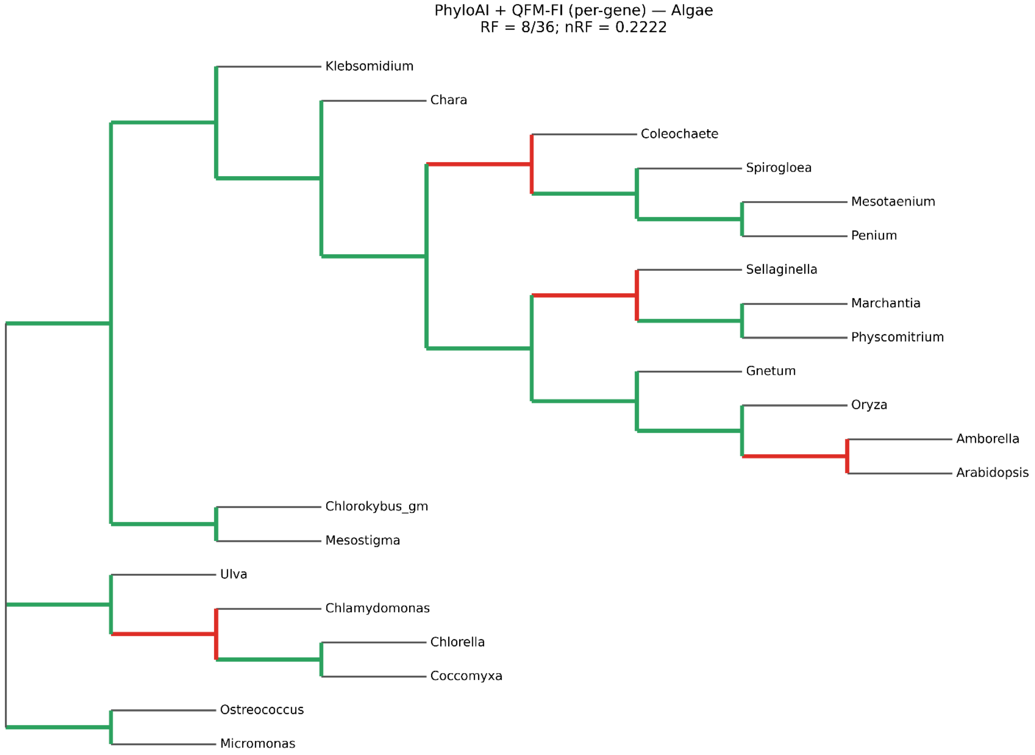


**Fig. S43.** Algae tree inferred with PhyloAI+QFI-FI using a per-locus analysis approach.

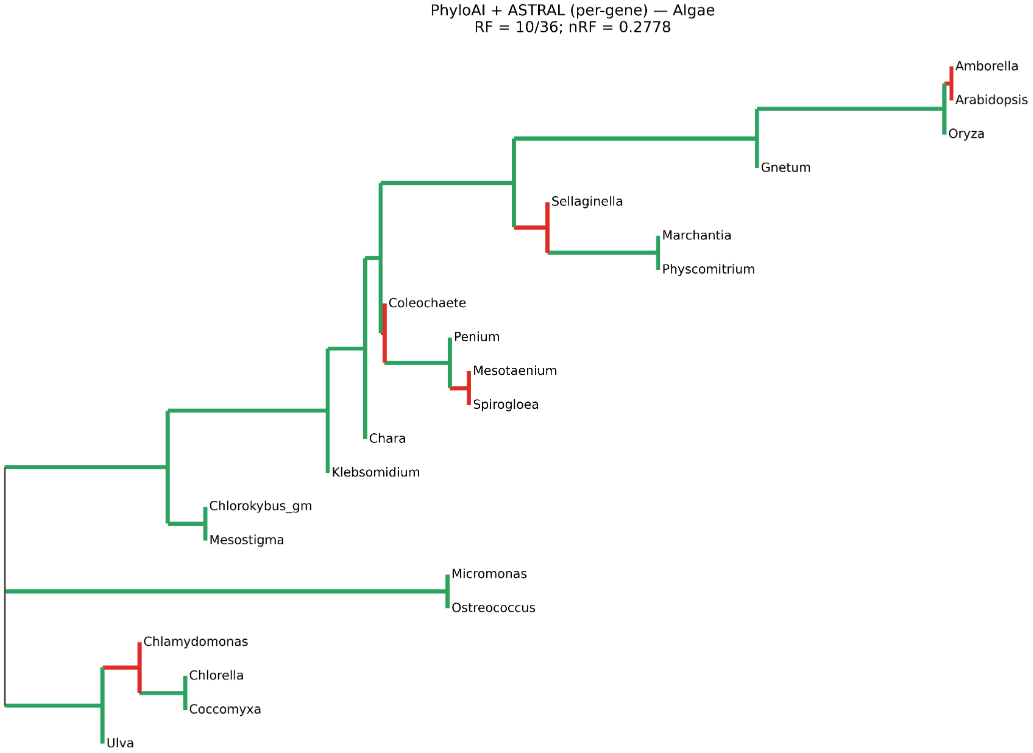


**Fig. S44.** Algae tree inferred with PhyloAI+ASTRAL using a per-locus analysis.

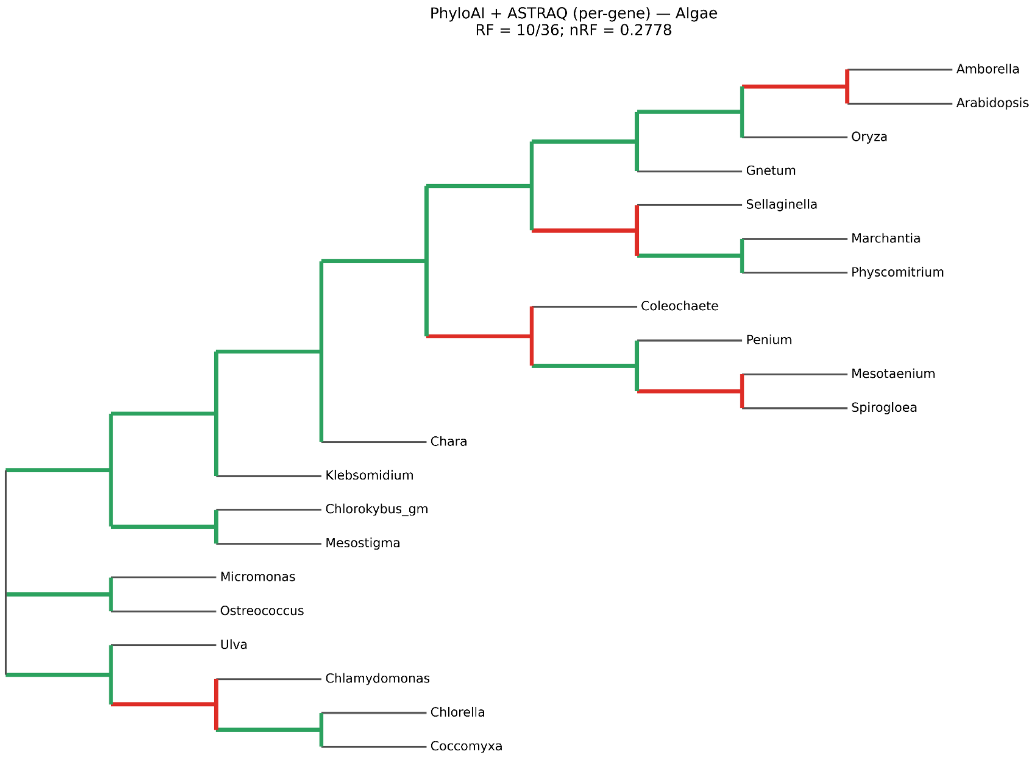


**Fig. S45.** Algae tree inferred with PhyloAI+ASTRAQ using a per-locus analysis.

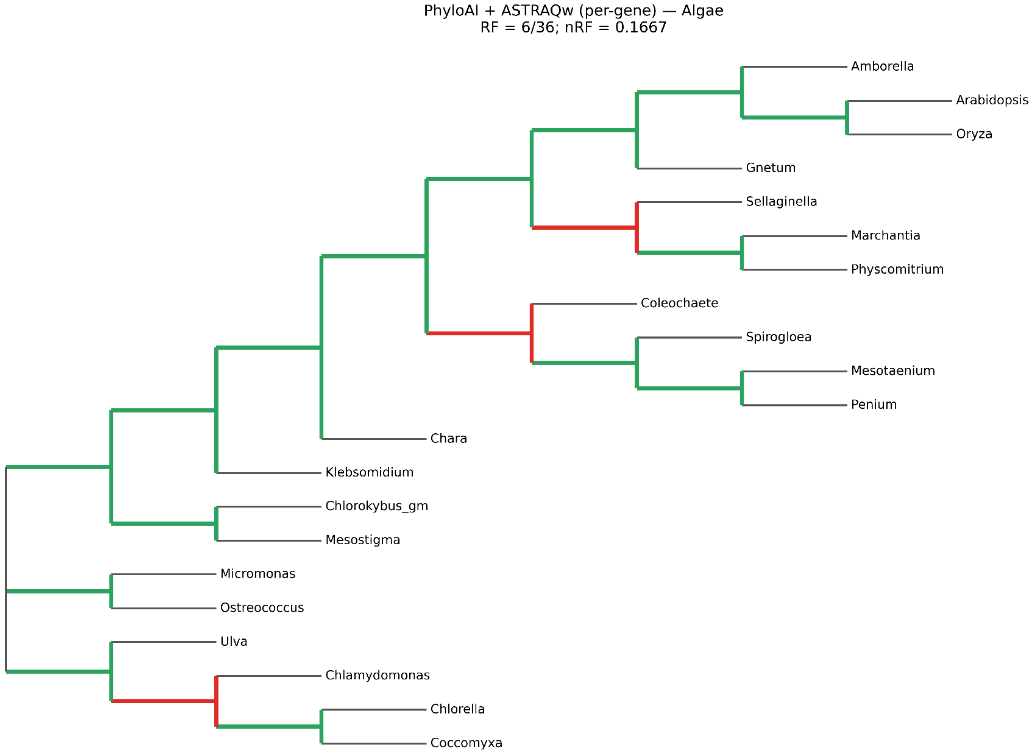


**Fig. S46.** Algae tree inferred with PhyloAI+ASTRAQw using a per-locus analysis.

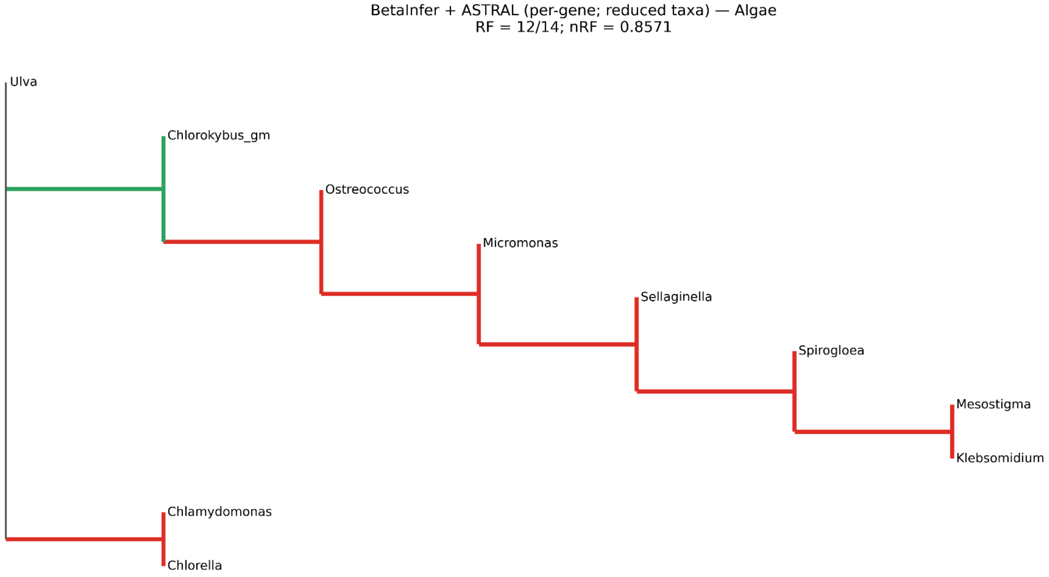


**Fig. S47.** Algae tree inferred with BetaInfer+ASTRAL (on 20 reduced taxa; 10 taxa persist)using a per-locus analysis.

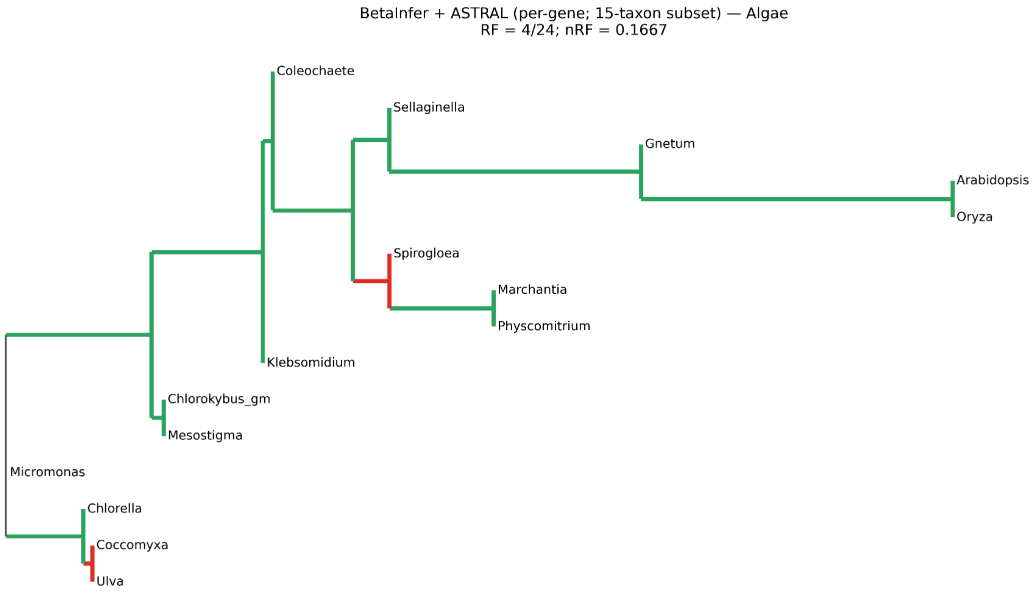


**Fig. S48.** Algae tree inferred with BetaInfer+ASTRAL (on 15 reduced taxa) using a per-locus analysis.

**Table S9.** PhyloAI tree reconstruction methods ranked by their accuracy based on the model selection by ModelFinder. Topological differences with the reference topologies are indicated as normalized Robinson-Foulds distances (nRF).

| Dataset | Rank | Method | nRF |
| --- | --- | --- | --- |
| **Frogs** | 1 | PhyloAI Q.plant + ASTRAL (concatenated) | 0.1176 |
| **Frogs** | 2 | PhyloAI Q.plant + QFM-FI (concatenated) | 0.1176 |

| | | | |
|---|---|---|---|
| **Frogs** | 3 | PhyloAI Q.plant + ASTRAQ (concatenated) | 0.1176 |
| **Frogs** | 4 | PhyloAI Q.plant + ASTRAQw (concatenated) | 0.1176 |
| **Frogs** | 5 | PhyloAI Q.plant + ASTRAQw (per-gene) | 0.1765 |
| **Frogs** | 6 | PhyloAI Q.plant + ASTRAL (per-gene) | 0.2353 |
| **Frogs** | 7 | PhyloAI Q.plant + QFM-FI (per-gene) | 0.2353 |
| **Frogs** | 8 | PhyloAI Q.plant + ASTRAQ (per-gene) | 0.2353 |
| **Vertebrates** | 1 | PhyloAI Q.plant + ASTRAQ (concatenated) | 0.10 |
| **Vertebrates** | 2 | PhyloAI Q.plant + ASTRAQw (concatenated) | 0.10 |
| **Vertebrates** | 3 | PhyloAI Q.plant + ASTRAQ (per-gene) | 0.10 |

| | | | |
| --- | --- | --- | --- |
| **Vertebrates** | 4 | PhyloAI Q.plant + ASTRAQw (per-gene) | 0.10 |
| **Vertebrates** | 5 | PhyloAI Q.plant + ASTRAL (concatenated) | 0.10 |
| **Vertebrates** | 6 | PhyloAI Q.plant + ASTRAL (per-gene) | 0.10 |
| **Vertebrates** | 7 | PhyloAI Q.plant + QFM-FI (per-gene) | 0.10 |
| **Vertebrates** | 8 | PhyloAI Q.plant + QFM-FI (concatenated) | 0.150 |

#### Quartet Pattern Counter

Computing site pattern frequencies was a major computational bottleneck for the inference of quartet trees with PhyloAI, because frequencies must be determined for every quartet of N input sequences, which is calculated using the formula $C(N, 4)=N!/4!/(N-4)!$ (where N is the total number of sequences)., The total number of quartets thus grows fast with N. To make this step computationally more efficient, we implemented it in C++ and exposed it to PhyloAI via pybind11 (Jakob et al. 2017; https://github.com/pybind/pybind11). In our benchmarks on 10-taxon alignments, this counting was approximately 265-671 faster than extracting individual quartet alignments in Python and processing separately with the earlier version (v.1.1) of QPC. The current version of QPC is available on GiHub (https://github.com/cmayer/QuartetPatternCounter).
